# Environmental fluctuations can undermine microbial cooperative resistance in chemostat models

**DOI:** 10.64898/2026.12.07.771774

**Authors:** Shaurya Pratap Singh, Lluís Hernández-Navarro, Mauro Mobilia

## Abstract

Microbes often evolve in fluctuating environments, where toxin concentrations and resource abundance vary over time and are coupled to population dynamics. However, the effects of feedback loops between changing environmental conditions and microbial communities are poorly understood. Here, we study a clonal population of *β*-lactamase-producing bacteria in chemostat settings where cells mount a cooperative defence by degrading a *β*-lactam antibiotic and resource availability varies. Nutrient fluctuations are represented by a time-varying carrying capacity randomly and endlessly switching between two values corresponding to abundant and scarce resources. For this prevalent form of cooperative resistance, drug inactivation yields a race between population extinction and antibiotic degradation that is influenced by environmental variability (EV). We analyse how EV and demographic fluctuations jointly influence the population’s fate. In particular, we study how the rates of drug inflow/outflow, its initial concentration, and the carrying capacity switching parameters affect the probability and mean time of population extinction. By comparing the results with those obtained for a constant carrying capacity, we show that EV significantly affects, and often enhances, the extinction probability of the enzyme producers because scarce-resource periods shrink populations and amplify random fluctuations, thereby helping undermine drug resistance.

## 1 INTRODUCTION

Microbial populations generally live in fluctuating environments where they evolve under volatile conditions changing endlessly. For instance, temperature, pH, toxin concentration and nutrient levels can all vary suddenly over extended periods [1–4]. These abiotic changes, encoding what is referred to as environmental variability (EV), often shape the eco-evolutionary dynamics of microbial communities [5–10]. In small populations, demographic fluctuations (DFs) are another important source of randomness since they can lead to the extinction or fixation of a strain - respectively, when one type is lost or takes over the population [3, 4, 8, 11–14]. The changes of the size and makeup of biological populations are generally interdependent, and EV and DFs are often coupled [4, 8, 15–22]. EV affects the population size which in turn modulates the amplitude of DFs, and hence influences the evolutionary dynamics [21–31]. This leads to population–environment feedback loops [4, 20–22, 24, 32, 33] that are particularly relevant for the dynamics of antimicrobial resistance (AMR) [3, 27, 29, 31, 34–38]. This is notably the case when EV gives rise to population bottlenecks, where small microbial colonies are prone to fluctuation-driven extinction [30, 31, 39–41].

The rise of AMR is a global threat [42, 43], and it is of paramount importance to understand the mechanisms that can limit its spread. Many microbes produce enzymes that modify their local environment and the enzymatic degradation of environmental toxins is a prevalent mechanism of microbial defence. Relevant examples include antibiotic-degrading enzymes such as *β*-lactamase [44–47] whose action in detoxifying the environment can be seen as a form of cooperative behaviour where drug inactivation provides shared protection across the community [32, 47–49]. Enzymatic drug degradation has notably been studied in the framework of public goods, addressing how enzyme production can be maintained with non-producers reaping the benefits without paying the cost of enzyme production [32, 47, 50–52]. The inactivation of antimicrobials by microbes producing resistance enzymes often lead to the persistence of drug-resistant cells in large populations and static environments [32, 47, 53, 54]. The picture is completely different in temporally fluctuating environments: Assuming that cooperative drug degradation is triggered when the number of resistant cells is above a certain threshold, it was shown that the joint effect of environmental and demographic fluctuations can cause population bottlenecks leading to the eradication of resistance in well-mixed and spatial settings [27, 29, 31].

Here, we study the dynamics of a clonal population, consisting only of resistance enzyme producers, in chemostat settings [3, 10, 25, 55–58] by focusing on population–environment feedback [4, 20–22, 24, 32]. Our theoretical models are inspired by the well-studied example where antibiotic-resistant cells produce *β*-lactamase enzymes that degrade *β*-lactam antibiotics[44–47]. Consistent with the production of *β*-lactamase being used as a cooperative defence mechanism against the antibiotic, enzyme-producing bacteria typically survive when the initial population size is high while it tends to die out when their initial density is low (“inoculum effect”) [47–49, 53, 59]. Theoretical modelling has shown that this effect can be envisioned as a race for survival dependent on the timescales for antibiotic killing versus antibiotic degradation [60]. Recently, it has been shown that stochastic habitat fragmentation can dramatically increase the survival probability of drug-resistant bacteria [49]. However, the joint effects of eco-evolutionary coupling and environmental variability have not yet been studied, in particular feedback loops between fluctuating environmental conditions and the population are still poorly understood.

We consider coarse-grained time-fluctuating chemostat models with and without drug input, inspired by chemostat settings commonly used in controlled laboratory experiments [3, 10, 25, 55–58]. The changing abundance of nutrients is encoded in a time-switching carrying capacity [14, 21–31] and the drug is continuously degraded by enzyme-producing bacteria. Here, we study how environmental and demographic fluctuations jointly affect the extinction of antibiotic-resistant cells. Our mathematical and computational approaches particularly focus on the influence of population–environment feedback (change of drug concentration, switching of the carrying capacity) on the fate of the eco-evolutionary dynamics. As main findings, we show that EV can significantly enhance the extinction probability of microbes that engage in collective defence through enzymatic drug degradation, and thereby help combat resistance to *β*-lactam antibiotics.

In the next section, we introduce the class of coarse-grained time-fluctuating models that we study and outline our methods. In Sections 3 and 4, we present our results for the population extinction probability, first for the variant without inflow and outflow of antibiotic (Sec. 3), and then for the model with drug supply and removal (Sec. 4). Section 5 is dedicated to the analysis of the population recovery dynamics. We discuss the biological significance of our findings and present our conclusions in Sec. 6. Additional information and computational details are given in the electronic supplementary material (SM) [61].

## 2 MODELS & METHODS

### 2.1 Dynamics of cooperative resistance & enzymatic degradation in chemostat models

We consider a well-mixed microbial population of fluctuating size that at time *t* consists of *N*(*t*) bacteria producing *β*-lactamase enzymes. Starting from an initial clonal population of *N*_0_ microbes (*N*_0_ = *N*(0) is the inoculum size), the bacteria degrade a *β*-lactam antibiotic to which they are exposed [44–52, 60]. In our coarse-grained modelling approach, inspired by chemostat settings [3, 10, 25, 55, 57, 58], the population, subject to a carrying capacity *K*, grows logistically when the antibiotic concentration *a*(*t*) is below a drug-inactivation threshold *a*_th_ (*a < a*_th_), while it dies at per capita rate *N/K* when *a* ≥ *a*_th_; see Fig. 1 (a). The antibiotic concentration is continuously degraded by *β*-lactamase-producing microbes and decreases over time. When *a < a*_th_, this results in the inactivation of the antibiotic across the population (cooperative resistance); see Fig. 1(a). *a*_th_ can therefore be interpreted as the single cell minimum inhibitory concentration (scMIC) [47, 49, 59, 60, 62]. When *a* ≥ *a*_th_, the antibiotic is active and cause the extinction of the microbial population; see Fig. 1(c).

**Figure 1.**
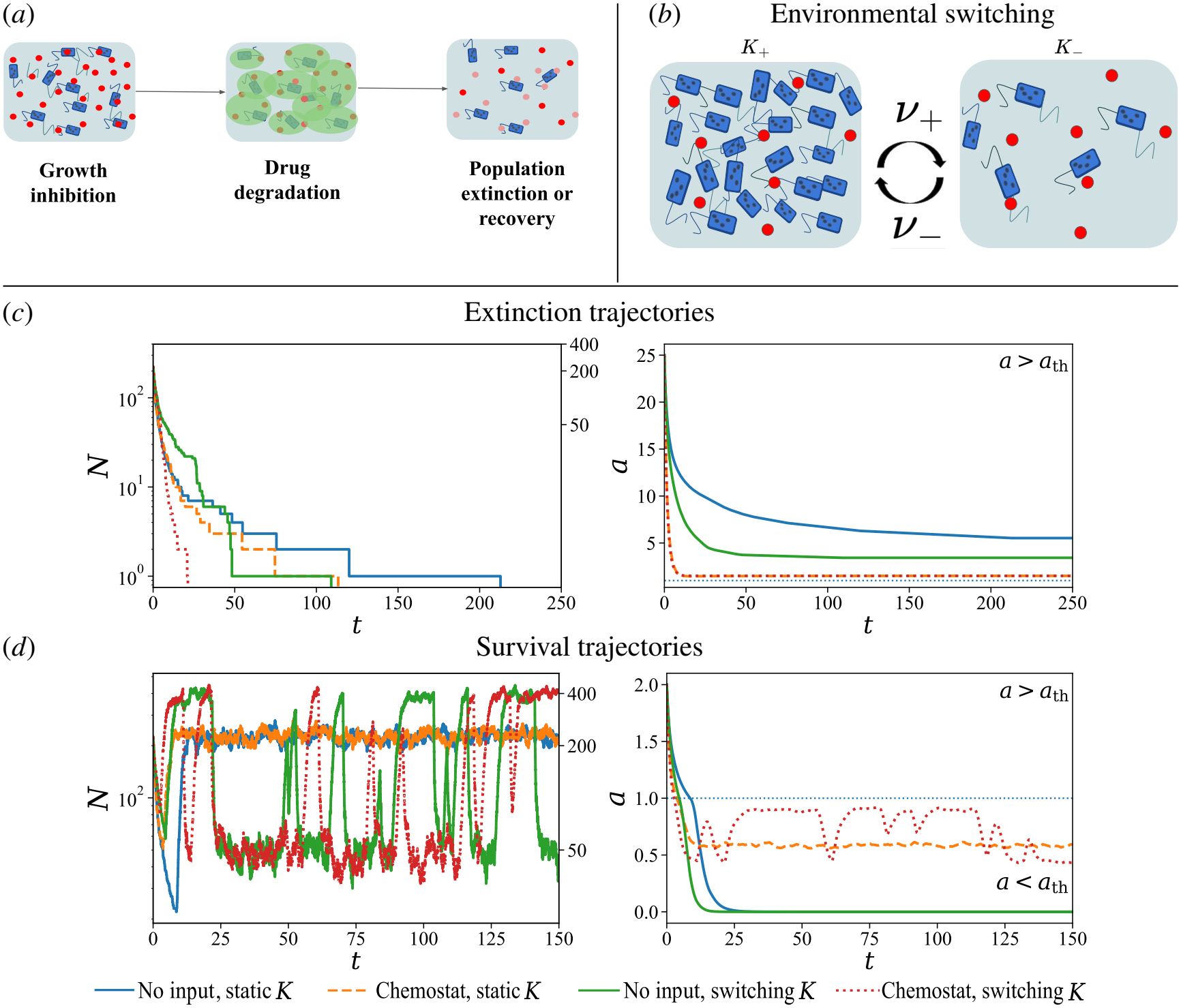
(a) Microbial growth inhibition and drug degradation. Left: For *a* ≥ *a*_th_, the antibiotic (red dots) inhibits microbial growth (blue rectangles). Middle: Bacteria produce *β*-lactamase enzymes degrading the antibiotic (green shadow). In the chemostat model, there is a continuous inflow/outflow of drug at respective rates *b*_in_ and *b*_out_, with *b*_in_ = *b*_out_ = 0 in a variant without any drug supply /removal; see Sec. 2. Right: Starting from *a*_0_ *> a*_th_ and *N*_0_ microbes, *N* and *a* first decrease and, depending on the value of *N* when *a* approaches *a*_th_, the population either goes extinct or recovers. (b) The population is subject to a carrying capacity *K*(*t*), encoding time-varying resource limitations (see Fig. S1 in [61]), that switches between *K* = *K*_−_ (scarce resources) and *K* = *K*_+_ (nutrient rich) at rates *ν*_±_. (c,d) Sample paths of extinction and survival dynamics. Dashed lines correspond to the chemostat model (*b*_in_, *b*_out_ *>* 0) and solid lines to the case *b*_in_ = *b*_out_ = 0. The case with a constant carrying capacity 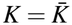 is shown in blue and orange, and the sample paths with *K* switching at rate *ν*_±_ = 0.1 are in green and red; dotted horizontal blue lines (right) show *a*_th_ = 1.0. (c) Extinction dynamics: If *N* does not remain large enough while *a* ≥ *a*_th_, *N* → 0 (population extinction, left) and the drug remains active (*a* ≥ *a*_th_ , right). Left: Sample paths of *N*(*t*) towards extinction in semi-log scale (for visualization, the lowest value of the vertical axis is 0.75.) Right: Sample trajectories of *a*(*t*) approaching stationarity at *a* ≥ *a*_th_. Here, *b*_in_ = 0.6, *b*_out_ = 0.4 and *a*_0_ = 25. (d) If *N* is large enough when *a < a*_th_, the population recovers. Left: Sample paths of *N*(*t*) (semi-log scale). *N*(*t*) grows and then 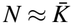 when 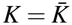 is constant, while *N* fluctuates in turn about *K*_−_ and *K*_+_ when *K* switches at rate *ν*_±_ = 0.1. Right: Sample trajectories of *a*(*t*), with *a*_0_ = 2. When *b*_in_ = *b*_out_ = 0 , *a* vanishes (blue and green). In the chemostat model, here with *b*_in_ = 0.42, *b*_out_ = 0.4, *a* approaches a stationary value *a < a*_th_ when 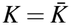 (orange) and keeps fluctuating under time-switching *K* (red). Other parameters in (c) and (d): *α* = 0.0014, *K*_+_ = 400, *K*_−_ = 50, 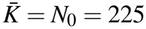.

To account for DF, the population dynamics is formulated at an individual-based level as birth-death process [11, 63] defined by the birth (or division) and death of a single *β*-lactamase producer [21–26]:

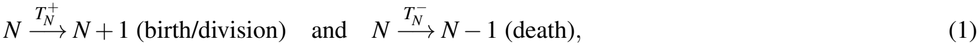

with transition rates

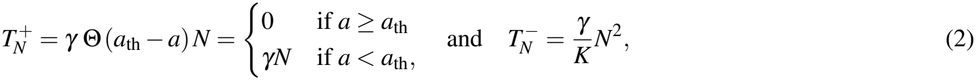

where Θ(*x*) is the Heaviside function (such that Θ(*x*) = 1 if *x >* 0 and Θ(*x*) = 0 otherwise). The rate *γ* controls the logistic growth of the population (see Sec. 2.3), and can be fixed by setting the unit of time. Henceforth, *γ* = 1 without loss of generality. The carrying capacity *K* can be derived from nutrient dynamics in the chemostat theory framework [55] and provides a coarse-grained measure of environmental resource limitations; see Sec. A in the SM [61]. The per-capita death rate *N/K* is large when nutrients are scarce and is small when resources are abundant [14, 18, 21–31].

In the chemostat setting, a *β*-lactam antibiotic continuously flows in and out at respective rates *b*_in_ and *b*_out_ (assumed to be of order one, likewise *a*_th_). Starting from an initial concentration *a*_0_ ≡ *a*(0) *> a*_th_ of antibiotic, *β*-lactam is degraded by *β*-lactamase-producing bacteria at a rate *αN* proportional to *N*, where *α* is assumed to be a positive constant parameter; see Sec. B of [61]. In the same spirit as in Refs. [49, 60], the change in the drug concentration is thus represented by the mass balance equation [55]

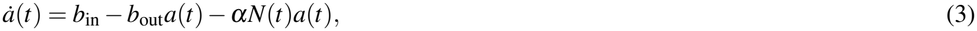

where 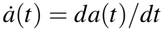 denotes the time derivative, and *α >* 0; see Fig. S1(a) and Sec. B in [61]. We denote the drug supply-to-removal ratio by *R* ≡ *b*_in_*/b*_out_, always assuming *R* ≤ *a*_0_. It is also relevant to consider a simpler variant model without drug inflow/outflow (*b*_in_ = *b*_out_ = 0) [49, 60], and drug degradation at rate *αN*, yielding (see Fig. S1(b) and Sec. A in [61])

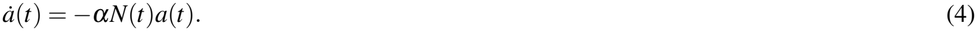

In this work, we always assume an initial drug concentration above the inactivation threshold, i.e. *a*_0_ *> a*_th_. The drug degradation rate *αN* can represent either extracellular or intracellular antibiotic inactivation; see Sec. 6. For the sake of mathematical tractability, *α* is assumed to be independent of *a*. In Ref. [49], the drug inactivation process is assumed to satisfy Michaelis-Menten kinetics with a degradation rate that is a nonlinear function of *a*(*t*). In Sec. B of [61], we compare the predictions of this model with Michaelis-Menten kinetics for *a*(*t*), and, for the biologically realistic parameters considered here, obtain similar results; see Figs. S2 and S3 in [61]. Notice that, while Eqs. (3) and (4) look like ordinary differential equations, *αN* is stochastically modulated by the population. Hence, when {*N*(*t*)} is the birth-death process with transition rates (2), *a*(*t*) is a piecewise-deterministic Markov process [64, 65] coupled to *N*: between successive birth/death events, *N* remains fixed and *a*(*t*) evolves deterministically according to Eqs. (3) and (4). The rate of drug degradation thus varies after *N* changes by one unit; see Sec. C in [61]. The dynamics is characterised by population–environment feedback: microbes detoxify the environment (drug degradation) according to Eqs. (3) and (4) while the antibiotic inhibits their growth when *a* ≥ *a*_th_. Henceforth, the process in which *N* is coupled to Eq. (3) is called the “chemostat model”, while the “without-drug-input model” refers to the case with *b*_in_ = *b*_out_ = 0.

Individual-based models of cooperative resistance have been studied in Refs. [27, 29, 31] by assuming that cooperation was triggered when the number or concentration of *β*-lactamase producers exceeded a critical number, assuming that drug degradation occurs on a faster timescale than the evolutionary dynamics [32, 47]. Here, more generally, with Eqs. (2)-(4), we track how *a*(*t*) changes continuously with the population and affects its dynamics. The effect of stochastic habitat fragmentation was studied in Ref. [49] for a model without carrying capacity.

### 2.2 Time-switching carrying capacity

In addition to drug supply/removal, chemostat systems are also characterised by nutrient inflow and outflow; see Fig. S1 in Sec. A of [61]. Classically, the limitations on the population growth by available resources is represented by a carrying capacity *K* [15, 55, 66] (Sec. A of [61]). Microbes often evolve in time-varying environments where they are subject to sudden changes of resource availability [9, 25, 34, 67– 70], and can experience alternating periods of harsh and mild environmental conditions [71–78]. These are often described by binary-state models [10, 74, 79, 80]. A simple way to represent this form of EV consists of letting the carrying capacity to randomly switch between two values [21–25, 27–31]. Here, we consider binary time-varying carrying capacity *K*(*t*) ∈ {*K*_−_, *K*_+_}, where *K*_+_ *> K*_−_; see Sec. A of [61], with *K* = *K*_+_ when resources are abundant (mild conditions) and *K* = *K*_−_ when nutrients are scarce (harsh conditions) [21–31]; see Fig. 1(b) and Fig. S1 of [61]. We thus define the time-switching carrying capacity as

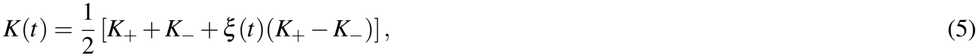

where *ξ* (*t*) ∈ {−1, 1} is a coloured dichotomous Markov noise (DMN) [81–83]. The DMN switches between ±1 according to *ξ* → −*ξ* at rate *ν*_±_ when *ξ* = ±1 [81–83]. As in Refs. [14, 21–31], it is convenient to write *ν*_±_ = *ν*(1 ∓ *δ*), where *ν* ≡ (*ν*_−_ + *ν*_+_)*/*2 and *δ* ≡ (*ν*_−_ − *ν*_+_)*/*(2*ν*) are respectively the mean switching rate and the switching bias (when *δ >* 0 switching is biased towards mild conditions). When the DMN is at stationarity, all instantaneous correlations become time-independent and *ξ* = ±1 with a probability (1 ± *δ*)*/*2. Hence, ⟨*ξ* (*t*)⟩ = *δ* , where ⟨·⟩ denotes the ensemble average, and 1*/*(2*ν*) is the finite DMN correlation time [24, 26, 81–83]. According to Eq. (5), *K*(*t*) switches back and forth at rates 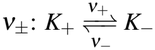 see Fig. 1(b). In this work, *K*(*t*) is at stationarity which means that it is initialised with *K*(0) = *K*_±_ with probability (1 ± *δ*)*/*2, yielding the average 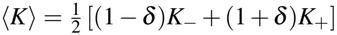 [14, 21– 26, 30, 31, 81–83].

For constant resources, the carrying capacity remains constant and is denoted by 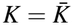, and the population death rate is 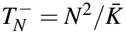. For fluctuating resources, *K* is given by Eq. (5) and the population death rate is 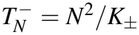 when *ξ* = ±1. The dynamics of *N, a* and *K* are thus interdependent and {*N*(*t*), *a*(*t*), *K*(*t*)} is a multivariate Markov process with coupled discrete and continuous components. Its simulation thus requires the event-driven method described in Sec. C of [61]. The limits of slow and fast switching of *K*(*t*) are particularly relevant for our discussion. When *ν* ≪ 1 (slow switching), we consider that there are no switches of *K* over long periods of duration ∼ 1*/ν* ≫ 1. When *K* switches very frequently (*ν* ≫ 1, fast switching), the environmental noise self-averages and the population death rate is approximated by 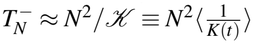, where 1*/K*(*t*) is replaced by its average 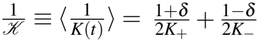 [21, 22, 82, 83]. We thus have [14, 21–24, 30, 31]:

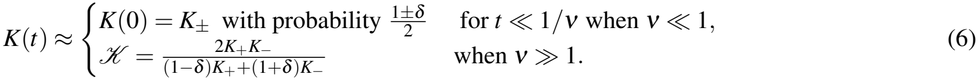

### 2.3 Two phases: growth inhibition & recovery

The dynamics of {*N*(*t*), *a*(*t*), *K*(*t*)} are characterised by different forms of population–environment feedback. On the one hand, a large drug concentration leads to a decrease of the microbial population, whose death rate is enhanced by a small carrying capacity. As *N* decreases, the antibiotic inactivation is less effective, leading to a continued decay of *N* until extinction can occur. On the other hand, a large population causes the effective degradation of the antibiotic and the decline of its concentration. When *a* drops below *a*_th_, this can lead to the recovery of the population. We thus distinguish two phases:

- *Phase I (microbial growth inhibition):* In Phase I, *a* ≥ *a*_th_, the drug is active and entirely suppresses the population growth; see Eq. (2). This results in a decline of *N* while the drug is continuously degraded over time; see Eqs. (3) and (4). Phase I dynamics is thus characterised by a race between *N* and *a*. If *N* = 0 while *a* ≥ *a*_th_, the population goes extinct.
- *Phase II (population recovery):* If the race of Phase I ends with *a* reaching *a*_th_ while *N >* 0, the population can survive Phase I and reaches Phase II where growth is reactivated and it recovers. The population is generally maintained in Phase II. However, EV and DFs can lead to the extinction of a population that has reached Phase II; see Sec. 4.2.

## 3 EXTINCTION IN PHASE I OF THE WITHOUT-DRUG-INPUT MODEL

For simplicity, we first study the Phase I of the without-drug-input model (*b*_in_ = *b*_out_ = 0)) defined by Eqs. (2) and (4); see Fig. 1(c,d). A central quantity for our discussion is the (overall) population extinction probability defined as *P*_ext_ ≡ ℙ(*t*_ext_ *<* ∞), where *t*_ext_ ≡ inf{*t* ≥ 0 : *N*(*t*) = 0} is the extinction time (ℙ(·) denotes the probability that the condition (·) is satisfied). In principle, extinction can occur in both Phases I and II with respective probabilities 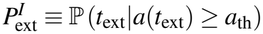 and 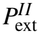. However, when *N*_0_ ≫ 1 and *K* ≫ 1, extinction is only observable in Phase I [84–86], and for our purposes 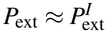. For our analytical treatment (Sec. D of [61]), we compute 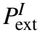. The probability that the population survives Phase I is 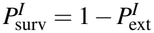. In our simulations, we sample 10^4^ replicas that we run for up to a set time *t*_*M*_ = 2500 and record *all extinction events* across both phases (Sec. C of [61]), always finding 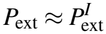. After the extinction at *t* = *t*_ext_, drug concentration remains at *a*(*t > t*_ext_) = *a*(*t* = *t*_ext_); see Fig. 1(c). Below, for notational simplicity, *P*_ext_ refers to either the overall extinction probability (simulations) or 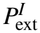 (analytical predictions).

In addition to studying the properties of *P*_ext_, the mean time for extinction in Phase I is analysed in Sec. E of [61].

### 3.1 Mean-field analysis of the without-drug-input model

As a reference, it is instructive to start by ignoring all fluctuations and consider the mean-field dynamics of *N* and *a* in the Phase I (*a* ≥ *a*_th_), when the population is subject to a constant carrying capacity 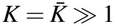. Without fluctuations, Eq. (4) is interpreted as an ordinary differential equation and the Phase I dynamics of the without-drug-input model is defined by the coupled equations

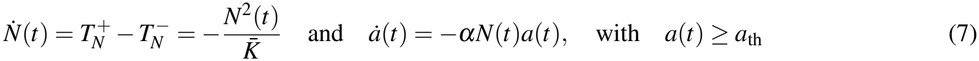

and initial conditions *a*(0) = *a*_0_ > *a*_th_, *N*(0) = *N*_0_ > 0. Solving Eq. (7) gives

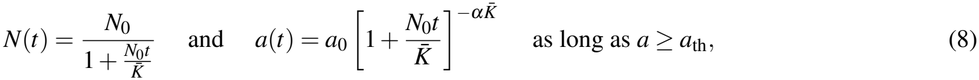

with *N*(*t*) ∼ *t*^−1^ and 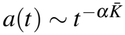 (for *t* ≥ *t*\*, see below). Introducing the parameter 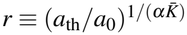 (with 0 < *r* < 1), solving *a*(*t*\*) = *a*_th_ gives the time 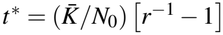 at which *a* reaches *a*_th_ in the realm of this mean-field description. At mean-field level, *a* eventually drops below *a*_th_ and reaches Phase II after a time *t*\*, with *t*\* ≫ 1 if *r* ≪ 1 and 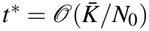 if *r* ≲ 1.

These mean-field results ignore entirely fluctuations with which the population is not guaranteed to reach Phase II and *t*\* is randomly distributed; see below.

### 3.2 Extinction-survival transition in the without-drug-input model

When *a*_0_ > *a*_th_ and *b*_in_ = *b*_out_ = 0, *N*(*t*) and *a*(*t*) perform a downwards race at the end of which the population can either survive or go extinct. In this section, we show that the probability of extinction or survival is greatly influenced by *K, a*_0_, and *N*_0_.

#### Extinction under constant carrying capacity

We first consider that the microbial population of initial size *N*_0_ is subject to constant carrying capacity 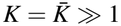. The solution of the PDMP Eq. (4) is the sum *S*_*N*0_ of *N*_0_ exponentially distributed random variables which follows a hypoexponential distribution; see Eq. (S10) in Sec. D.2 of [61]. The probability that *a*(*t*) remains above *a*_th_ while *N* → 0 is thus 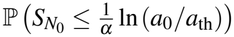 giving *P*_ext_ in Phase I (see Eqs. (S13) and (S14) in [61]):

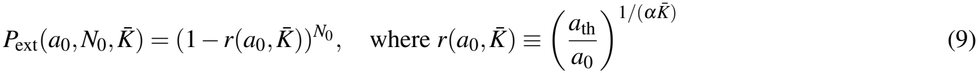

is the parameter measuring the competition between population decline and antimicrobial degradation (0 < *r* < 1). 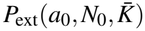 gives 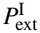, and only neglects the extinction events occurring in Phase II (see Sec. 5). Equation (9) accurately reproduces *P*_ext_ from simulations counting all extinction events (Figs. 2 and 3). In Fig. 2(a), *P*_ext_ = 0 when *a*_0_ < *a*_th_ (inactive drug) and increases towards 1 as *a*_0_ increases (*r* ≪ 1), this happens more rapidly for smaller *N*_0_. Fig. 2(b) confirms that 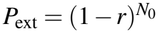 decreases with *N*_0_, more slowly for higher *a*_0_. Hence, survival is favoured by large *N*_0_ (inoculum effect) and small *a*_0_.

**Figure 2.**
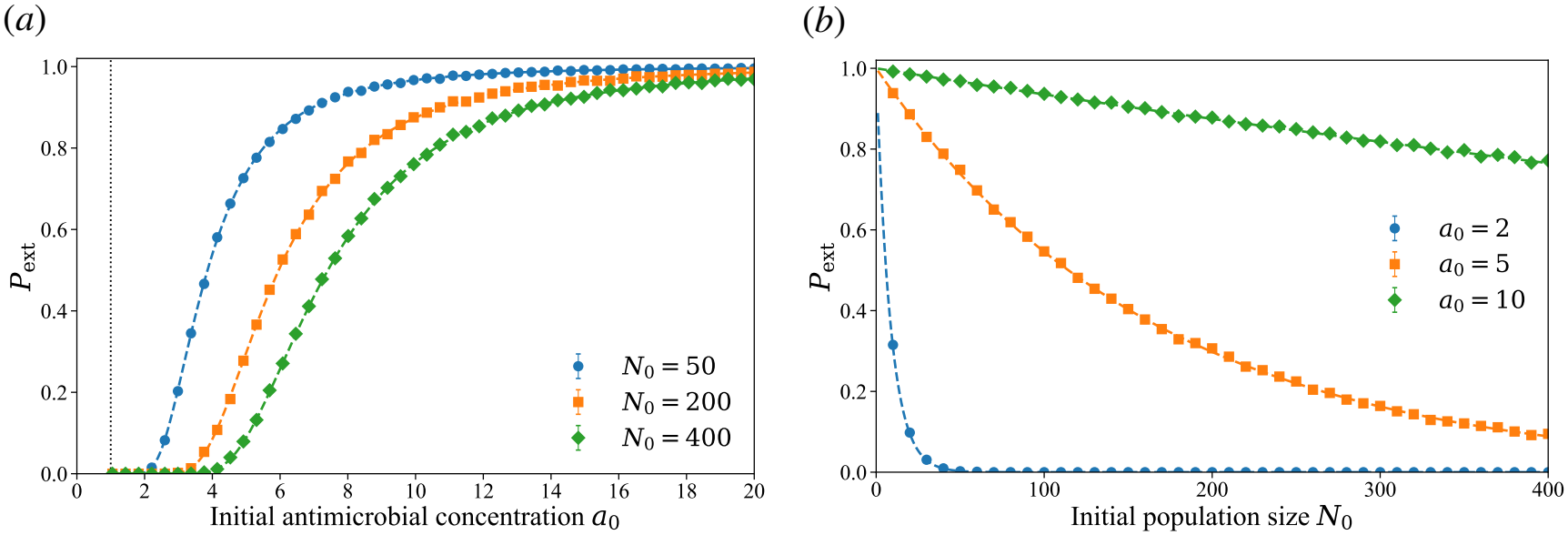
*P*_ext_ in the without-drug-input model subject 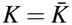. Symbols are from stochastic simulations (see Sec. C of [61]) and lines are predictions of Eq. (9). (a) *P*_ext_ vs *a*_0_ for different inoculum sizes: *N*_0_ = 50 (circles, blue), *N*_0_ = 200 (squares, orange), *N*_0_ = 400 (diamonds, green). (b) *P*_ext_ versus *N*_0_ for different *a*_0_: *a*_0_ = 2 (circles, blue), *a*_0_ = 5 (squares, orange), *a*_0_ = 10 (diamonds, green). Parameters are: *α* = 0.0014, *a*_th_ = 1, and 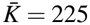. Error bars are almost unnoticeable.

**Figure 3.**
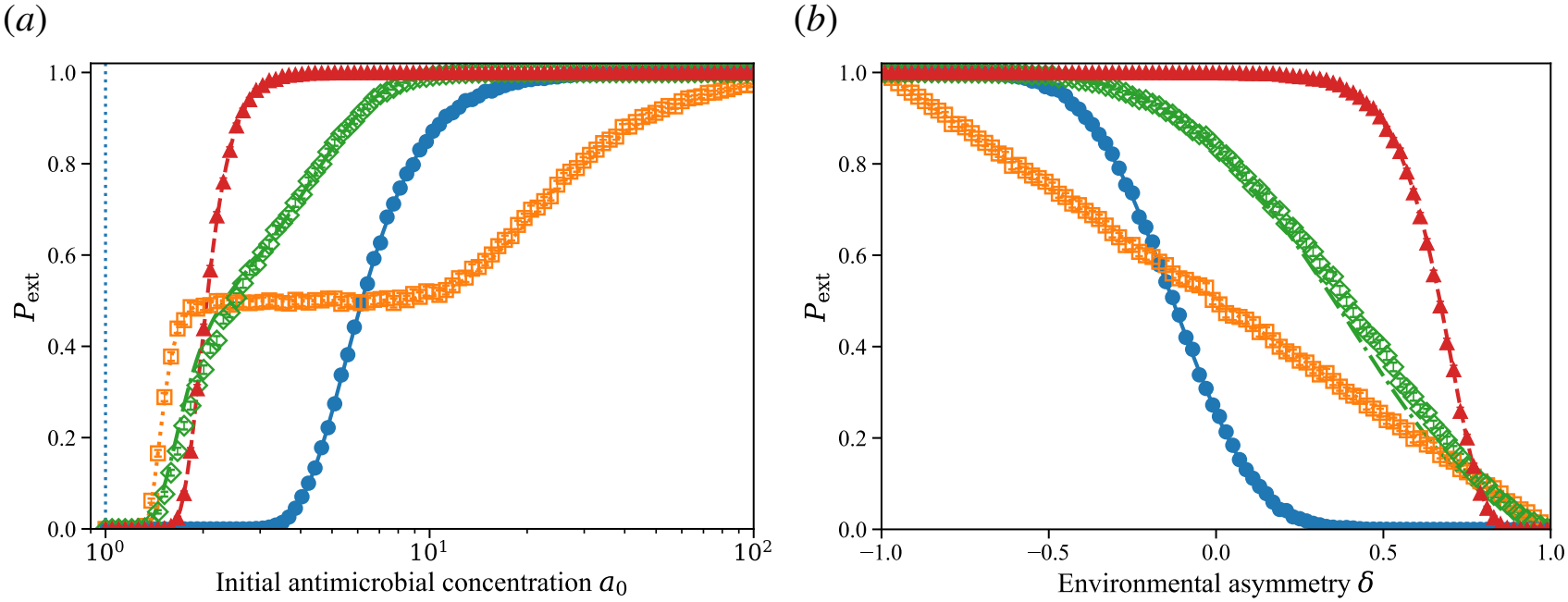
*P*_ext_ in the without-drug-input model subject to *K*(*t*) defined by Eq. (5). Symbols are from stochastic simulations (see Sec. C of [61]) and lines are predictions of Eq. (9), and from Eqs. (S15), (S16), and (S19) of [61]. Here, 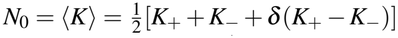 see Eq. (10). The switching rates are *ν* = 100 (triangles, red dashed line), *ν* = 10^−4^ (squares, orange dotted line), *ν* = 0.1 (diamonds, green dash-dotted line). For reference, we also show *P*_ext_ for a constant carrying capacity 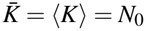 (circles, solid blue line). (a) *P*_ext_ versus *a*_0_ in semi-log scale for different *ν*. The dotted vertical line shows *a*_0_ = *a*_th_ = 1. (b) *P*_ext_ versus *δ* for different *ν* while *a*_0_ = 5 is kept fixed. Other parameters are *α* = 1.4 · 10^−3^, *K*_−_ = 50, *K*_+_ = 400, and *a*_th_ = 1. Error bars are almost unnoticeable (see Sec. C in [61]).

The expression of Eq. (9) allows us to analyse in detail the dependence of *P*_ext_ on *a*_0_ and *N*_0_. Since extinction is likely when *r* ≪ 1 (weak drug degradation) and vanishingly small when *r* ≲ 1 and *N*_0_ ≫ 1 (strong drug degradation), the crossover between extinction and surival, is expected when *N*_0_*r* ∼ 1. For concreteness, we define crossover of the survival-to-extinction transition as the regime satisfying 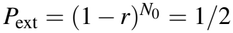, yielding the crossover relation 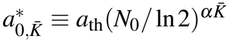 with 0 < *P*_ext_ < 1 when 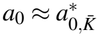. The results of Fig. 3(a) for *P*_ext_(*a*_0_) with a constant carrying capacity 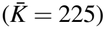 show that *P*_ext_ differs significantly from 0 and 1 for values of *a*_0_ well below/above 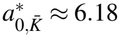.

For switching *K*(*t*), in Sec. D (see Eqs. (S15), (S16) and (S19)) of [61], we show how to use Eq. (9) to obtain 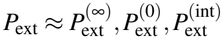, for fast, slow and intermediate switching, respectively (see below)

To assess the effects of EV on the population’s fate, *N*_0_ and the values of 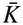 are chosen to coincide with the average carrying capacity ⟨*K*⟩, i.e.

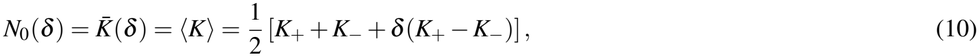

So, changing *δ* also changes *N*_0_, 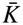 and the environmental switching bias with *N*_0_ = *K*_±_ at *δ* = ±1; see Sec. C.1 in [61].

#### Extinction under time-switching carrying capacity: *P*_ext_ vs *a*_0_

Having seen that *P*_ext_ depends strongly on *a*_0_ for constant *K*, we now study *P*_ext_ vs *a*_0_ when *K*(*t*) is the time-switching quantity defined by Eq. (5). Simulation results of Fig. 3(a) show that the transition and crossover from *P*_ext_ ≈ 0 to *P*_ext_ ≈1 depends non-trivially on the switching parameters (*ν, δ*).

Many features of the extinction-to-survival transition are captured by Eq. (9), and Eqs. (S15), (S16) of [61], and can be understood in terms of 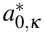 defined as

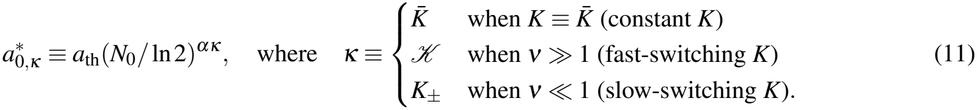

Since *ακ* > 0, we always have 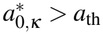. When 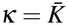, we recover the constant-*K* crossover relation. We first consider the limit of fast/slow environmental switching:

- When *ν* ≫ 1, the fast-switching carrying capacity can be approximated by *K* ≈ 𝒦; see Eq. (6). With 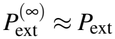 given by Eq. (S15) and using Eq. (11), we have 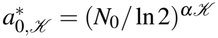, yielding *P*_ext_ ≈ 0 when 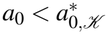 and *P*_ext_ ≈ 1 if 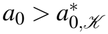, predicting that *P*_ext_ (*a*_0_) has a sigmoid shape centred around 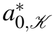, in good agreement with the results of Fig. 3(a).
- Under slow switching, population extinction occurs after a mean time scaling as ⟨*K*⟩; see Sec. E in [61]. Hence, when *ν* ≪ 1*/*⟨*K*⟩, we can assume *K* ≈ *K*(0) = *K*_±_ with probability 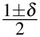 during Phase I, and approximate *P*_ext_ by 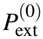 given by Eq. (S16). With Eq. (11), we have 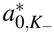 and 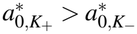 such that *P*_ext_ ≈ 0 if 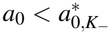 and *P*_ext_ ≈ 1 when 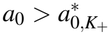. In the crossover regime, using Eq.(9) with 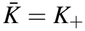, we have *P*_ext_ ≈ (1 + *P*_ext_(*a*_0_, *N*_0_, *K*_+_))*/*2 where 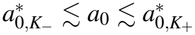. When 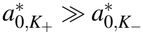, *P*_ext_(*a*_0_, *N*_0_, *K*_+_)) ≈ 0 for *a*_0_ just above 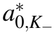, and the crossover thus consists of a plateau 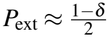 around 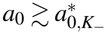 followed by an increase of *P*_ext_ until *P*_ext_ ≈ 1 when 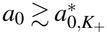. The shape of *P*_ext_(*a*_0_) thus results from the weighted superposition of two sigmoids centred at 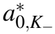 and 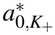 and has generally a nontrivial crossover region; see Fig. 3(a).

When *ν* ∼ 1, *K*(*t*) varies at an intermediate switching rate, and we use the approximation of Eq. (S19) in Sec. D.2 of [61] giving us 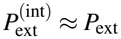 that accurately reproduces the nontrivial shape of the survival-to-extinction transition in this regime.

#### Extinction under time-switching *K*: *P*_ext_ vs *δ*

We have seen that *N*_0_ plays an important role in shaping the extinction-to-survival transition when 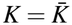 is constant. With *N*_0_(*δ*) given by Eq. (10), the crossover condition 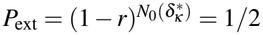 defines 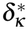 through

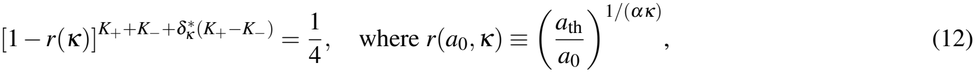

with *κ* = 𝒦 when *ν* ≫ 1, *κ* = *K*_±_ when *ν* ≪ 1, and 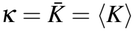 when *K* is constant, as in Eq. (11). Solving Eq. (12) for 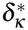 allows us to characterise the extinction-to-survival transition:

- When 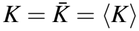, Eq. (9) predicts *P*_ext_(*δ*) to be a sigmoid centred at 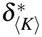, with *P*_ext_(*δ*) ≈ 0, 1 when *δ* well above/below 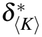. This prediction is in excellent agreement with the results of Fig. 3(b) with 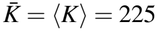 in which case 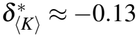.
- When *ν* ≫ 1 (fast-switching *K*), Eq. (S15) predicts *P*_ext_(*δ*) to be a sigmoid centred around 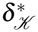, with 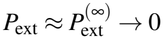, 1 for *δ* far from 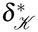 with a crossover around 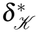. This prediction agrees well with the data of Fig. 3(b) for *ν* = 100, for which Eq. (12) gives 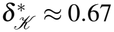.
- When *ν* ≪ 1*/*⟨*K*⟩ (slow-switching *K*), as above, we can assume *K* ≈ *K*(0) = *K*_±_ with probability 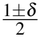 during Phase I. With 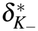 and 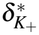 from Eq. (12), the shape of *P*_ext_(*δ*) is the weighted superposition of two sigmoids centred at 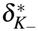 and 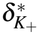. Since −1 ≤ *δ* ≤ 1, we distinguish four cases:
  i. If 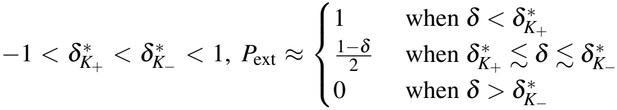, with crossover regimes around 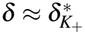 and 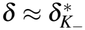 separated by the linear profile 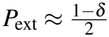.
  ii. If 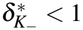 and 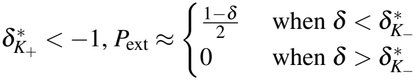, with crossover around 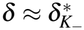.
  iii. If 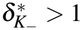 and 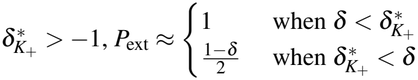, with crossover around 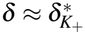.
  iv. If 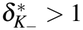 with 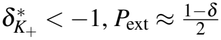 for −1 ≤ *δ* ≤ 1
  For the example of Fig. 3(b) with *ν* = 10^−4^, Eq. (12) gives 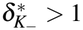 and 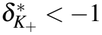, and according to (iv), 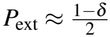.
- When *K* is in the intermediate switching regime, *ν* ∼ 1, the approximation given by Eq. (S19) of [61] reproduces the nontrivial shape of the transition, with 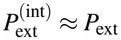; see the results of Fig. 3(b) with *ν* = 0.1, yielding 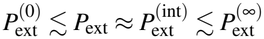.

Further insight into the influence of the temporal switching of *K* on *P*_ext_ is provided by the (*ν, δ*)-heatmap of Fig. 4, in which the regions where *P*_ext_ ≈ 1 (extinction-dominated) are shown in yellow, and *P*_ext_ ≈ 0 in the dark blue (survival-dominated) regions. The extinction-to-survival transition occurs in the greenish band whose shape and width varies nontrivially with *ν* and *δ* . A vertical cut through the heatmap gives *P*_ext_(*δ*) for fixed *ν*, showing how *P*_ext_ varies when *δ* is raised from *δ* = −1 to *δ* = 1. This also corresponds to increasing *N*_0_ from *N*_0_ = *K*_−_ to *N*_0_ = *K*_+_. A horizontal cut shows how *P*_ext_ varies at fixed *δ* , and hence at constant *N*_0_, when *ν* is increased across the slow, intermediate and fast switching regimes. In Fig. 4, Phase I dynamics is dominated by extinction events across all values of *ν* when *δ* is close to −1, while the population generally survives Phase I when *δ* is close to 1. For *ν* ≫ 1, the yellow-to-blue transition occurs around a sharp value 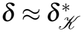, in line with the sigmoid-shaped profile of *P*_ext_ of Fig. 3(b). When *ν* ≪ 1, the yellow-to-blue transition from *P*_ext_ ≈ 1 to *P*_ext_ ≈ 0 occurs gradually through a broad greenish band corresponding to the linear dependence 0 *< P*_ext_ *<* 1 for −0.75 ≲ *δ* ≲ 0.75, in accord with Fig. 3(b). The intermediate switching regime *ν* ∼ 1 is characterised by a greenish crossover band that becomes thinner as *ν* increases and the fast switching regime is approached. The heatmap includes greyscale bars at *ν* = 10^−4^, 10^−1^, 10^2^ showing that the theoretical predictions from 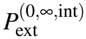 given by Eqs. (S15), (S16), and (S19) of [61] reproduce well the simulation results for −1 ≤ *δ* ≤ 1.

**Figure 4.**
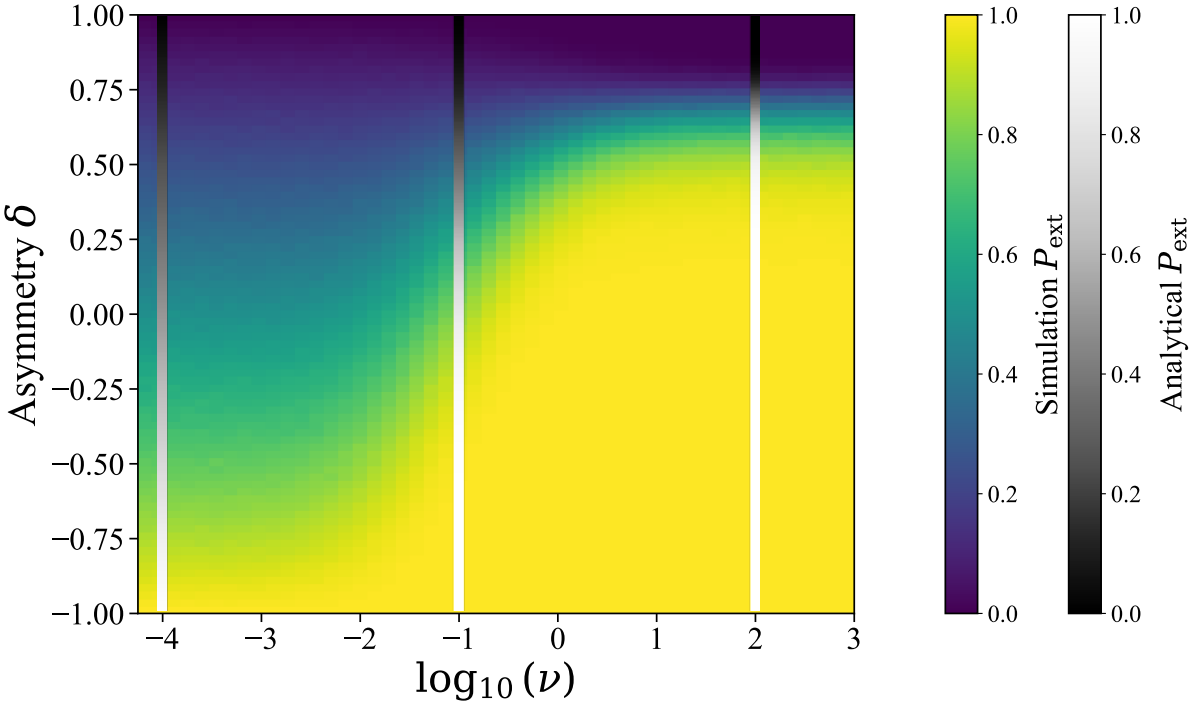
Heatmap of *P*_ext_ in the without-drug-input model with a switching carrying capacity as a function of *ν* (switching rate) and *δ* (switching bias). The heatmap is obtained from stochastic simulations (see Sec. C of [61]). *K*(*t*) is defined by Eq. (5). The values of *P*_ext_ are colour-coded according to the yellow-blue vertical bar. The thick greyscale vertical lines, located at *ν* = 10^−4^, 10^−1^, 10^2^, show the theoretical predictions of 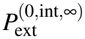 from Eqs. (S15), (S16), and (S19) of [61], whose values are coded according to the rightmost greyscale vertical bar. Parameters are: *α* = 1.4 · 10^−3^, *a*_th_ = 1, *a*_0_ = 5, *K*_−_ = 50, *K*_+_ = 400.

## 4 EXTINCTION IN PHASE I OF THE CHEMOSTAT MODEL

In the chemostat model, the continuous inflow and outflow of drug (*b*_in_ *>* 0, *b*_out_ *>* 0) leads to different extinction/survival scenarios with respect to the model with *b*_in_ = *b*_out_ = 0. In particular, we shall see that in the chemostat model, EV and DF can cause the extinction of a population that has previously reached Phase II, by pushing it back to Phase I. Moreover, the relaxation in Phase I occurs on different – generally shorter – timescale than when *b*_in_ = *b*_out_ = 0. In what follows, we address these points in detail. As in Sec. 3, we focus on *P*_ext_ ≡ ℙ(*t*_ext_ *<* ∞) and consider *N*_0_ ≫ 1 and *K* ≫ 1. This allows us to ignore extinction events arising in Phase II after an unobservable large time [84–86]. We concentrate on extinction occurring in Phase I. In 10^4^ simulations per parameter set, we compute 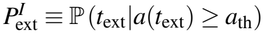 which counts all extinctions taking place in Phase I since we have never observed any Phase II extinction events within the maximum times, *t*_*M*_ = 2500 and 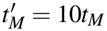, used in the simulations (Sec. C in [61]), yielding 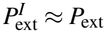. As discussed in Sec. 4.2, 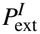 includes extinction events taking place in Phase I after the population returns from Phase II. In addition to *P*_ext_ and 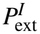, the mean time for extinction in Phase I is analysed in Sec. E of [61].

### 4.1 Mean-field analysis of the chemostat model

For the chemostat model subject to 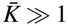, the mean-field dynamics in Phase I, which ignores fluctuations, is defined by the differential equations

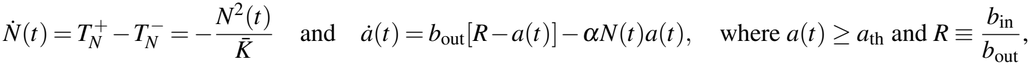

and initial conditions are *a*(0) = *a*_0_ > *a*_th_, *a*_0_ > *R, N*(0) = *N*_0_ > 0. The Phase I mean-field dynamics is thus characterised by 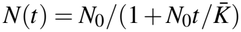; see Eq. (8), leading to two possible scenarios:

i. either *a* → *a*_∞_ = *R* when *N*(*t*) → 0 leading to population extinction while *a* ≥ *a*_th_ (see Fig. 1(c));
ii. or *a*(*t*) drops to *a* = *R/*[1 + *αN/b*_out_] < *a*_th_ while *N* > 0, in which case the population survives Phase I and reaches Phase II where 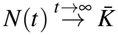 and 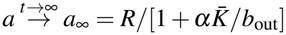 (see Fig. 1(d) and Sec. 5).

In Scenario (i) the dynamics takes place entirely in Phase I where the microbial population gets extinct; see Fig. 1(c). In Scenario (ii) the population survives Phase I and reaches Phase II where it recovers and grows logistically; see Fig. 1(d) and Sec. 5. Which of these scenarios occurs depends non-trivially on *R* and the other parameters.

- If *R* < *a*_th_, antimicrobial supply is insufficient to keep the drug concentration above *a*_th_: the antibiotic is efficiently degraded and *a*(*t*) reaches *a*_th_ after a finite time *t*\*, such that *a*(*t*\*) = *a*_th_, while *N*(*t*\*) > 0. Therefore, *R* < *a*_th_ after *t* > *t*\* leads to Scenario (ii).
- When *R* > *a*_th_, both scenarios can occur. Scenario (ii) sets in if the outcome of Phase I is *a*(*t*\*) = *a*_th_ while *N*(*t*\*) is still large enough (*N*(*t*\*) > *N*_*c*_, see below) to set the drug concentration below *a*_th_. Otherwise, Scenario (i) ensues.

To determine the conditions for Scenario (ii) to occur when *R* > *a*_th_, we need to find the critical condition for *a*(*t*) to reach *a*_th_. The critical trajectory *a*(*t*) is tangent to *a*_th_ at a time *t*_*c*_ such that *a*(*t*_*c*_) = *a*_th_, *N*(*t*_*c*_) = *N*_*c*_ and 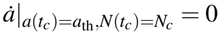. With Eq. (3), this gives *b*_out_[*R* − *a*_th_] − *αN*_*c*_*a*_th_ = 0, yielding

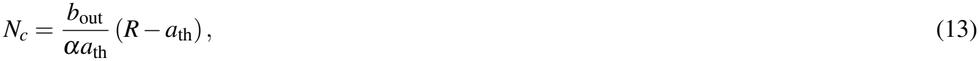

where *N*_*c*_ ≡ *N*(*t*_*c*_) > 0 is the minimum microbial population size required at the *a*_th_ to prevent *a* from remaining above *a*_th_. If *N*(*t*\*) > *N*_*c*_ at *t*\*, defined by *a*(*t*\*) = *a*_th_ (and *N*_0_ > *N*_*c*_; see below), we have *t*\* < *t*_*c*_ and 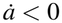 at *a*_th_, leading to Scenario (ii), i.e. population survives Phase I. If *N*(*t*\*) < *N*_*c*_, Scenario (i) arises and *N*(*t*) remains in Phase I (*a* ≥ *a*_th_) where there is extinction. The critical trajectory, defined by *N*_*c*_ and *t*_*c*_, is associated with a critical carrying capacity 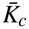 via 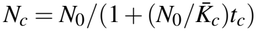; see Eq. (8). When *R* > *a*_th_ and *N*_0_ > *N*_*c*_, the critical trajectory therefore satisfies *a*(*t*_*c*_) = *a*_th_ and is obtained by solving

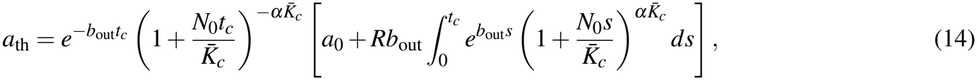

with 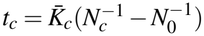 and *N*_*c*_ given by Eq. (13). The numerical solution of Eq. (14) allows us to obtain (*N*_*c*_, *t*_*c*_,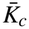), giving us the explicit conditions under which Scenarios (i) or (ii) occur when *R* > *a*_th_:

- If 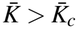 and *N*_0_ > *N*_*c*_, we have *a*(*t*\*) = *a*_th_ for *t*\* < *t*_*c*_ and *N*(*t*\*) > *N*_*c*_. This ensures that Scenario (ii) occurs: the population survives Phase I and reaches Phase II after a time *t*\* = *O*(1*/b*_out_). Since *N* decreases with *t* in Phase I, *N*_0_ > *N*_*c*_ is necessary to satisfy the condition *N*(*t*\*) > *N*_*c*_.
- If 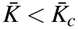, Scenario (i) occurs: the population remains in Phase I where DFs cause its extinction after a time *t*_ext_; see Sec. E of [61].

Intuitively, increasing the carrying capacity slows the population decline in Phase I. The population is therefore sufficiently large for long enough to cause a rapid degradation of the antibiotic. For *R* > *a*_th_ and 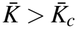 (with *N*_0_ > *N*_*c*_), *a*(*t*) reaches *a*_th_ while *N* > *N*_*c*_, which drives *a* below *a*_th_, allowing the population to reach Phase II. When *R* < *a*_th_ or *R* > *a*_th_ and 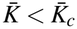, the population decline in Phase I is quick enough for *N* < *N*_*c*_, and in this case the drug degradation is insufficient to overcome the antibiotic inflow. This leads to *a* > *a*_th_ and the population extinction in Phase I. According to this mean-field analysis, when *R* > *a*_th_, there is a sharp transition between population extinction when 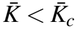, and its recovery if 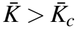. Below, we show how stochasticity alters this picture, particularly when 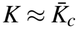 and *N* ≈ *N*_*c*_, with *R* ≳ *a*_th_. DFs generally smooth the deterministic extinction-to-survival transition, while environmental switching can further modify the shape and location of the transition. DFs can also lead to re-crossing the threshold leading to a return in Phase I contributing to increase *P*_ext_; see below.

### 4.2 Extinction-survival transition in the chemostat model

Here, we study how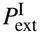 of the chemostat model depends on *R* and on *N*_0_ through *δ* .

In the simulations presented in this section, we focus on *P*_ext_ in Phase I. Having found 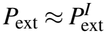 in all our examples, for simplicity, we often make no explicit distinction between 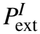 and *P*_ext_. When *N*_0_ is finite, fluctuations can be responsible for some trajectories *N*(*t*) having reached Phase II to return to Phase I where they can eventually go extinct. While these returning trajectories contribute to 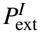, they are ignored from our analytical computation which focuses on 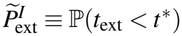, where *t*\* = inf {*t* ≥ 0 : *a*(*t*) < *a*_th_} is the randomly distributed time when *a*(*t*) *first* crosses *a*_th_ (with the convention *t*\* = ∞ when the threshold is never crossed)^1^. 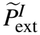 is therefore the probability of population extinction without ever leaving Phase I. In most examples, we have 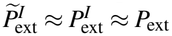, with some notable exceptions in Fig. 5 that are discussed below. As in Sec. 3, we consider 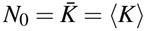; see Eq. (10).

**Figure 5.**
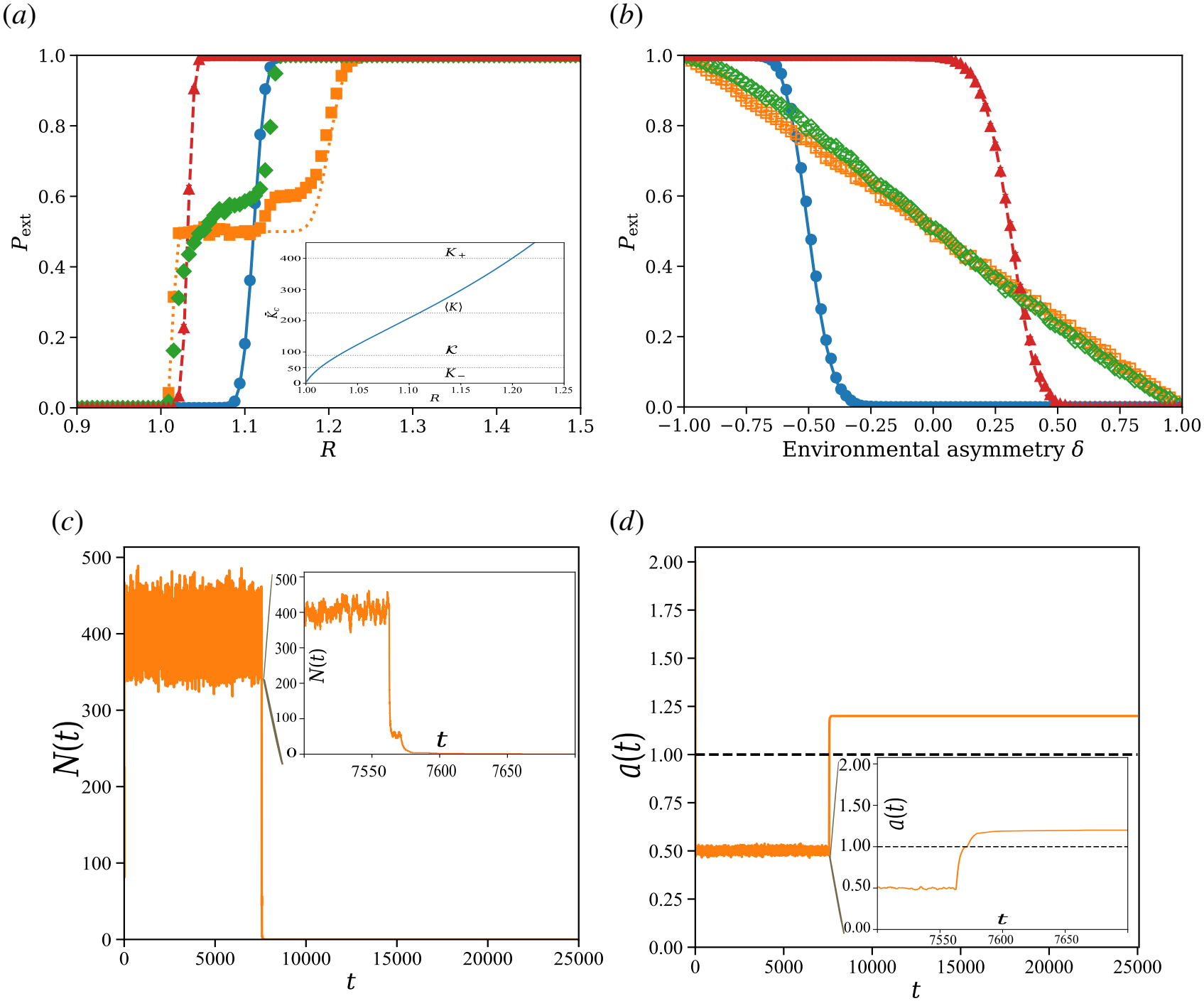
*P*_ext_ vs. *R* = *b*_in_/*b*_out_ in (a) and *P*_ext_ vs. *δ* in (b) for the chemostat model with time-switching *K* at *t*_*M*_ = 2500. Symbols are stochastic simulations obtained after *t*_*M*_: *ν* = 100 (triangles, dashed lines, red), *ν* = 10^−4^ (squares, dotted lines, orange), *ν* = 0.1 (diamonds, green). Lines are from Eqs. (S22)-(S24) in Sec. D.3 of [61]. *K*(*t*) is defined by Eq. (5) and *N*_0_ = ⟨*K*⟩; see Eq. (10). Results with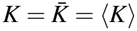 constant are also shown (circles, solid lines, blue). (a) *P*_ext_ vs. *R* for *δ* = 0 and different *ν* values and 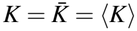. Inset: critical 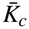vs. *R*; see Eq. (14) and Sec. 4.1. Dotted lines show 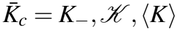, 𝒦, ⟨*K*⟩, *K*_+_ (bottom to top), whose intersections with 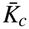gives 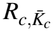; see text. (b) *P*_ext_ vs. *δ* for different different *ν* values and 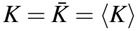. when *b*_in_ = 0.42, *b*_out_ = 0.4. In (a) and (b), the error bars are almost unnoticeable. (c) and (d) Sample paths of *N*(*t*) and *a*(*t*) (for 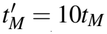) illustrating threshold re-crossing and return to Phase I under slow-switching *K*(*t*), when *ν* = 10^−4^, *δ* = 0 and *R* = 1.2. (c) Upon leaving Phase I, the population reaches Phase II (at *t* ≈ 3.8, not visible) where *N* ≈ *K*_+_ until a switch to *K* = *K*_−_. Then *N* ≈ *K*_−_ until the threshold is re-crossed around *t* ≈ 7570, and the population returns to Phase I where it rapidly goes extinct. Inset: blow-up showing *N* ≈ *K*_+_ until *t* ≈ 7550, then *N* ≈ *K*_−_ and *N* = 0 around *t* ≈ 7570 (d) After the first crossing of *a*_th_ at *t* ≈ 3.8, *a* ≈ 0.5 until the carrying capacity switches to *K* = *K*_−_ and quickly re-crosses *a*_th_ from below around *t* ≈ 7570. Inset: blow-up showing *a* ≈ 0.5 for *t* ≈ 3.8 − 7550 and the re-crossing of *a*_th_ at *t* ≈ 7570. (Dashed lines show *a* = *a*_th_). Other parameters are *α* = 1.4 ⋅ 10^−3^, *K*_−_ = 50, *K*_+_ = 400, *a*_th_ = 1, *a*_0_ = 2.

In Sec. D.3 of [61], we show that, using the Markov property of the process {*N*(*t*), *a*(*t*)}, we can obtain the probability 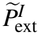 when the carrying capacity 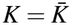 is constant as the solution of the first-step backward recursion (S22). The comparison with the simulation results of Fig. 5(a,b) shows that the solution of Eq. (S22) is a good approximation of of *P*_ext_, with some minor deviations in the crossover regime where DFs can lead to re-crossing the threshold, which is ignored by Eq. (S22). In Sec. D.3 of [61], we also show how approximations of 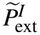 under a fast- and a slow-switching *K*(*t*), respectively given by Eqs. (S23) and (S24), can be obtained from similar first-step backward recursions.

#### Extinction under time-switching carrying capacity *P*_ext_ vs *R*

Since the the ratio *R* = *b*_in_*/b*_out_ greatly influences the population extinction; see Sec. 4.1, we have computed *P*_ext_ vs *R* (keeping *b*_out_ constant) when *K* is a constant or varies according to Eq. (5).

Simulation results of Fig. 5(a) show that a transition from *P*_ext_(*R*) ≈ 0 to *P*_ext_(*R*) ≈ 1 occurs for *R* ≳ *a*_th_, with the location and shape of the transition changing non-trivially with *ν*. Insight into these results can be gained from the mean-field analysis of Sec. 4.1. When *R* < *a*_th_, we expect *a*(*t*) to reach *a*_th_ while *N* > 0, leading to the population survival and recovery in Phase II. This is confirmed by Fig. 5(a), where *P*_ext_(*R*) → 0 when *R* < *a*_th_. Since *a*_th_ is the scMIC in this model [49, 59], when *R* < *a*_th_ *a*(*t*) settles below the scMIC allowing the population to survive Phase I. When *R* is sufficiently above *a*_th_, we expect *N* to rapidly be below *N*_*c*_ while *a* ≥ *a*_th_, leading to population extinction. In Fig. 5(a), we indeed find *P*_ext_ → 1 and *N* → 0 when *R* is well above *a*_th,_. In the crossover regimes where *R* is just above *a*_th_ and 0 < *P*_ext_ < 1, *P*_ext_ depends non-trivially on how *K* varies temporally.

To analyse the survival-to-extinction transition and how *P*_ext_ varies around *R* ≳ *a*_th_ in the case 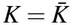, we use the mean-field analysis and notice from Eq. (13) that *N*_*c*_ and 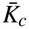 increase with *b*_in_ = *Rb*_out_ when *b*_out_ is kept fixed. For the examples of Fig. 5, 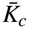 is thus an increasing function of *R*; see the inset of Fig. 5(a). Hence, each value 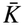 corresponds to a critical 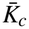 for a ratio *R*_*c*_, i.e. 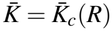 . Inverting this relation gives us the critical value of *R* as 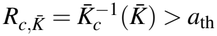 ; see inset of Fig. 5(a). According to the mean-field analysis of Sec. 4.1, we expect *P*_ext_ → 0 when 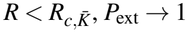 if 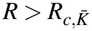 , and 0 ≲ *P*_ext_ ≲ 1 when 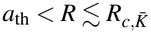 . Note that increasing *b*_out_ and *b*_in_ while keeping the ratio *R* constant, increases the value of *K*_*c*_. In the example of Fig. 5(a) with 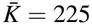 , the mean-field analysis predicts 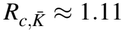 , which approximately corresponds to the centre of the sigmoid-shaped *P*_ext_(*R*) found in Fig. 5(a), and is well captured by the solution of Eq. (S22) of [61]. This reasoning can be adapted to the survival to survival-to-extinction transition when the carrying capacity is a fast- or slow-switching quantity:

- For a fast-switching *K* (*ν* ≫ 1), we have *K* ≈ 𝒦 ; see Eq. (6). The critical value of *R* is thus 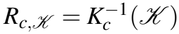, yielding a sigmoid-shaped profile for *P*_ext_(*R*) centred at *R*_*c,*𝒦_ and a crossover around *a*_th_ ≲ *R* ≲ *R*_*c,*𝒦_ . For the example of Fig. 5(a) with *ν* = 100, this predicts *R*_*c,*𝒦_ ≈ 1.03, in good agreement with the simulation results reproduced by the solution of Eq. (S23).
- For a slow-switching *K* (*ν* ≪ 1*/*⟨*K*⟩), we have *K* ≈ *K*(0) = *K*_±_ with probability 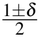 during Phase I. In this case, we have two critical ratios: 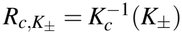 , with 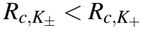 , and *P*_ext_(*R*) results from the weighted superposition of two sigmoid functions centred at 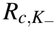 and 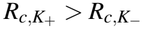. The survival-to-extinction transition under slow switching is thus expected to have a staircase shape, including a plateau and two crossovers: *P*_ext_ ≈ 0 for 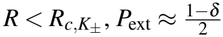 for 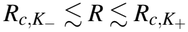 , and *P*_ext_ ≈ 1 for 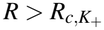 . In the example of Fig. 5(a) with (*K*_−_, *K*_+_, *ν, δ*) = (50, 400, 10^−4^, 0), we find 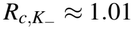 and 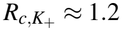. The predicted three-step transition profile is in agreement with the solution of Eq. (S24), but agrees only partly with simulation results. In Fig. 5(a), for 1.14 ≲ *R* ≲ 1.2, we indeed find *P*_ext_ ≈ 0.6 instead of 0.5. As elaborated below and in Sec. H of [61], the additional contribution to extinction probability stems from extinction events in Phase I after returns from Phase II that are ignored by Eq. (S24) (dotted orange line) and the mean-field analysis.
- For intermediate-switching *K*, with *ν* ∼ *b*_out_ = *O*(1), we still have *P*_ext_ ≈ 0 when 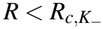 and *P*_ext_ ≈ 1 for 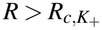. In this case, *P*_ext_ and the shape of the survival-to-extinction transition cannot be obtained from the mean-field analysis or a backward recursion. Returns to Phase I from Phase II occurs also in this intermediate-switching regime and contribute to *P*_ext_; see Sec. H in [61].

The additional contribution to *P*_ext_ found in Fig. 5(a) under slow-switching *K* when 1.14 ≲ *R* ≲ 1.2 is a striking signature of the joint effect of EV and DFs. When *ν* ≪ 1, and 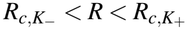 , with *K*_+_ ≫ *K*_−_ and *K*_−_ ∼ *N*_*c*_, it is likely that simulations starting with *K*(0) = *K*_+_ survive Phase I and reach Phase II. There, *a* ≈ *R/*(1 + *αK*_+_*/b*_out_) until *K*(*t*) switches from *K*_+_ to *K*_−_. When this happens, *a* suddenly increases to *a* ≈ *R/*(1 + *αK*_−_*/b*_out_) which can be very close to *a*_th_ (just below or above *a*_th_). When *a* is just below *a*_th_, DFs can lead *a* to cross back the threshold and the population returns into Phase I where it dies out; see Fig. 5(c,d) and also Figs. S8 and S9 in [61]. When *ν* ≪ 1, this threshold back-crossing and return to Phase I occurs in a time *t* ≳ *t*_*M*_, observable in our simulations, when *R* ≈ *a*_th_(1 + *αK*_−_*/b*_out_) and *N*_*c*_ ≈ *K*_−_, i.e. when *K*_−_ is close to the critical population size defined by Eq. (13). In Fig. 5(a,c,d), *N*_*c*_ = *K*_−_ = 50 when *R* = 1.175, which is indeed a value for which *P*_ext_(*R*) ≈ 0.6. In fact, this is a transient fluctuation-driven phenomenon: the more time is spent in Phase II, the more likely are *K*_+_ → *K*_−_ switches. These, when *R* ≈ *a*_th_(1 + *αK*_−_*/b*_out_), drive the population back into Phase I where it dies out in an observable time. After long enough, *P*_ext_ ≈ 1 when *R* ≈ *a*_th_(1 + *αK*_−_*/b*_out_) and *ν* ≪ 1 , as shown in Fig. S10 in Sec. H of [61]. In all our simulations, we have observed at most one threshold re-crossing always followed by extinction in Phase I (Sec. H in [61]). The additional contributions to *P*_ext_ are not captured by the first-step analysis of Sec. D.3 in [61], yielding 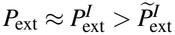 around *R* ≈ *a*_th_(1 + *αK*_−_*/b*_out_) and *ν* ≪ 1. As illustrated in Figs. S8(a) of [61], a similar phenomenon can occur under intermediate switching after a sequence of *K*_+_ ↔ *K*_−_ switches in Phase II. In fact, threshold re-crossing and return to Phase I also occurs in the other regimes (and for 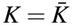) but on a much longer timescale than *t* ∼ *t*_*M*_.

When *b*_in_ *>* 0, *b*_out_ *>* 0, the antimicrobial concentration keeps fluctuating after the population has reached the Phase II. In Sec. F of [61], we discuss the long-time average of *a*(*t*) as a function of *R*.

### Extinction under time-switching carrying capacity *P*_ext_ vs *δ*

We have also studied the dependence of *P*_ext_ on *N*_0_ via Eq. (10) by computing *P*_ext_(*δ*) In the examples of Fig. 5(b), we vary *δ* and consider different values of *ν* (and 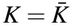), keeping all the other parameters fixed. In the simulations of Fig. 5(b), *P*_ext_(*δ*) undergoes a sharp extinction-to-survival transition for constant *K* or varies at high rate, while *P*_ext_(*δ*) decreases almost linearly with *δ* under slow and intermediate switching. The first-step recursion Eqs. (S22)-(S24) (Sec. D.3) in [61]) reproduce accurately *P*_ext_(*δ*) when 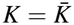 constant, and, since threshold recrossing is unlikely for the parameters of Fig. 5(b), also in the different switching regimes. We can use the mean-field analysis to gain some insight into *δ* -dependence of *P*_ext_: the constant carrying capacity 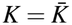 corresponds to the critical supply-to-removal ratio 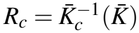 ; see inset of Fig. 5(a). Here, we have 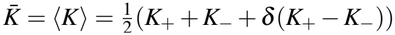 . Equating 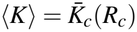 and solving for *δ* gives the critical value 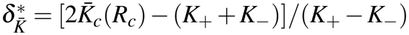 . This predicts *P*_ext_ → 1 if 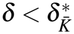 and *P*_ext_ → 0 when 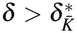 , with transition around 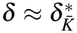 . In Fig. 5(b), where *R* = 1.05 and 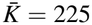 , we have 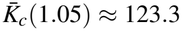 , giving 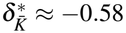 , which is in good agreement with the simulation results. This mean-field analysis can be adapted for the case of a fast- and slow-switching *K*:

- When *ν* ≫ 1, we have *K*(*t*) ≈ 𝒦 given by Eq. (6). Solving 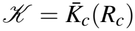 for *δ* yields 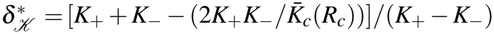 . The mean-field analysis thus predicts *P*_ext_ → 1 when 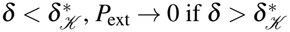 , and a sharp extinction-to-survival transition around 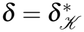 . For the example of Fig. 5(b) with *ν* = 100, 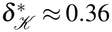 , in agreement with the simulation results of Fig. 5(b) where *P*_ext_(*δ*) has a sigmoid-shaped profile with a broad crossover around *δ* ≈ 0.34 − 0.38.
- When *ν* ≪ 1*/*⟨*K*⟩, we have *K* ≈ *K*_±_ with probability ^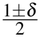^ during Phase I. We thus distinguish three cases: (i) If 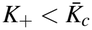 , we always expect extinction, i.e. *P*_ext_ (*δ*) → 1. (ii) If 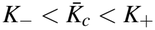, we expect extinction when *K* = *K*_−_ and survival if *K* = *K*_+_, yielding 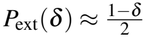 . (iii) If 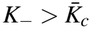 , we always expect survival and thus *P*_ext_(*δ*) → 0. In the example of Fig. 5(b) with *ν* = 10^−4^, we have 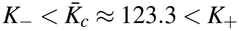 and obtain the predicted linear relation 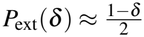 .

Neither the mean-field analysis nor the first-step recursion approach can predict how *P*_ext_ decreases with *δ* when *K* varies under intermediate switching. In the example of Fig. 5(b) with *ν* = 0.1, *P*_ext_(*δ*) is found to decrease almost linearly, which is very similar to the results of the slow switching rate, for these parameter values.

Fig. 6 illustrates the joint effect of EV, DFs and *R* on *P*_ext_ obtained for *t* = *t*_*M*_ = 2500, for *δ* ∈ {−0.5, 0, 0.3}. Population survival occurs for values of *R* well below *a*_th_, while there is extinction for all (*ν, δ*) when *R* is well above *a*_th_. Crossovers and the survival-to-extinction transition arises in the green-cyan regions whose shape and width depend on (*ν, δ*). In crossover regions, where *R* ≳ *a*_th_, neither extinction nor survival are certain. A vertical cut through *R* = 1.05 in Fig. 6 gives an additional perspective on Fig. 5(b): It appears that extinction is not certain (0 *< P*_ext_ *<* 1) when *ν* ≲ 0.1, while it is almost certain (*P*_ext_ ≈ 1) when *ν >* 1 and *δ* ≤ 0. This corroborates the results found in Fig. 5(b) where *P*_ext_(*δ*) varies almost linearly with *δ* when *ν* = 10^−4^ and *ν* = 0.1, while *P*_ext_ ≈ 1 when *δ* = 0 and *ν* ≫ 1. The phenomenon of threshold re-crossing occurring for *ν* ≲ 1 and *R* ≳ *a*_th_ changes some aspects of these heatmaps in the long run: for *t* ≫ *t*_*M*_, the green-cyan cloud at *ν* ≈ 10^−4^ − 10^−3^ and *R* ≈ 1.10 − 1.20 in Fig. 6(c)-(e), becomes yellow as threshold re-crossing and population return to Phase I followed by its extinction is more likely; see Fig. 5(b). This is confirmed by the heatmaps of Fig. S11 in Sec. H of [61], obtained for 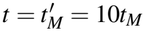 .

**Figure 6.**
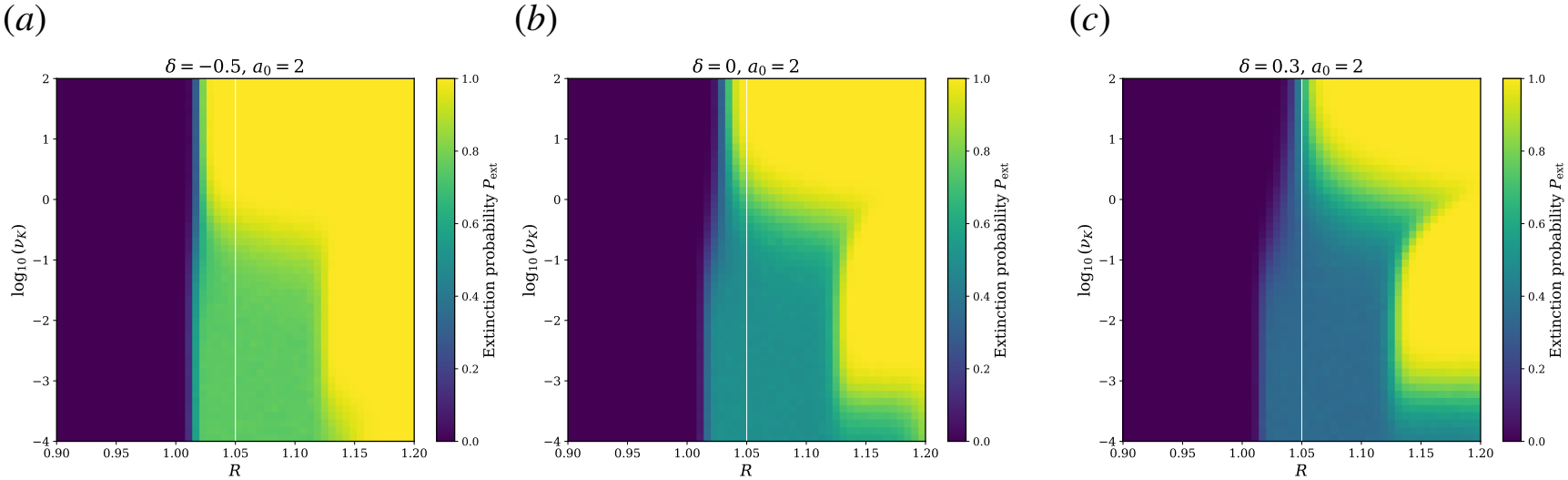
(*R, ν*)-extinction-heatmaps in the chemostat model with time-switching *K*(*t*) after *t* = *t*_*M*_ as a function of *R* = *b*_in_*/b*_out_ and *ν* for different *δ* values. *K*(*t*) is defined by Eq. (5) and *P*_ext_ has been obtained from stochastic simulations (see Sec. C of [61]). The values of *P*_ext_ are colour-coded according to the yellow-blue vertical bar. (a) *δ* = −0.5, (b) *δ* = 0, (c) *δ* = 0.3. Other parameters are: *α* = 1.4 · 10^−3^, *a*_th_ = 1, *a*_0_ = 2, *K*_−_ = 50, *K*_+_ = 400, *b*_out_ = 0.4, and *t*_*M*_ = 2500. See Fig. S11 in [61] for similar heatmaps after 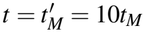.

## 5 POPULATION RECOVERY IN PHASE II

When the microbial population survives Phase I, it enters Phase II (*a < a*_th_) after a time *t*^*^. In Phase II growth is restored and the population recovers; see Eq. (2). The *N* dynamics is thus logistic, and at mean-field level (constant 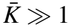), *N* approaches 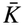 when *t* ≫ *t*^*^; see Secs. 3.1 and 4.1.

In an initially large-but-finite population, *a*_th_ is crossed for the first time at a *random time t*^*^, and *N* = 0 is the absorbing state [11, 63]. The population thus eventually goes extinct after a time typically much larger than 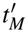 and practically unobservable [84–86]. The long-time dynamics in Phase II on the timescale 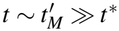 is thus characterised by the quasi-stationary distribution (*N*-QSD) of *N*.

When 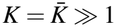 is constant, after 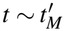 , the population surviving Phase I settles in Phase II where it is characterised by an *N*-QSD centred around 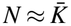 , in both cases *b*_in_ = *b*_out_ = 0 and *b*_in_ *>* 0; *b*_out_ *>* 0; see Fig. 1(d, left). In the without-drug-input model subject to a time-switching carrying capacity, the threshold *a*_th_ cannot be crossed more than once. Once a trajectory *N*(*t*) reaches Phase II, it grows logistically and is characterised by a well-defined *N*-QSD [84–86]. In the chemostat model (*b*_in_ *>* 0; *b*_out_ *>* 0), *a*(*t*) can cross *a*_th_ more than once. There is a specific regime (*ν* ≲ 1 and *R* ≳ *a*_th_, with *K*_+_ ≫ *K*_−_ and *K*_−_ ∼ *N*_*c*_) where re-crossing into Phase I is likely to be observed on the timescale 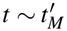 , causing the late population extinction; see Figs. 5(a,c,d), S8 and S9 in [61]. When threshold re-crossing is rare (on timescale 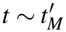) and can be neglected, the population that has reached Phase II grows logistically and is characterised by its nontrivial *N*-QSD.

When the carrying capacity is defined by Eq. (5), it drives *N*(*t*) and the random switching of *K* shapes the *N*-QSD defined as *p*(*N*) ≡ ℙ (*N*(*t*) = *N*) for 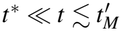 . Many features of the *N*-QSD are well captured by the (*N*-PDMP) piecewise-deterministic process for *N* [21, 22, 64, 65] that is defined in Sec. G of [61]; see Eq. (S29). The marginal stationary probability density of the *N*-PDMP, denoted *p*_PDMP_, can be computed analytically [14, 21–31]; see Eq. (S30). Many properties of the *N*-QSD are well approximated by *p*_PDMP_, as shown by the histograms of Figs. S6 and S7 in Sec. G of [61] (obtained after a time 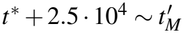). This characterisation of the Phase II *N*-QSD is valid for both model variants (*b*_in_ = *b*_out_ = 0, *b*_in_ *>* 0; *b*_out_ *>* 0) when threshold re-crossing and the return to Phase I from Phase II can be neglected. In the regime where threshold re-crossing cannot be neglected and occurs on a timescale 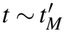 , the long-time dynamics of the chemostat model is characterised by late (but observable) population extinction after its transient sojourn in Phase II; see Fig. 5(c), and the *N*-QSD thus characterises the distribution of the population remaining in Phase II on the timescale 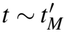 .

## 6 DISCUSSION & CONCLUSION

The spread of antimicrobial resistance emerges from complex interactions between microbial populations, antibiotics, and fluctuating environmental conditions. These interactions are particularly important when resistance relies on cooperative defence. Bacteria producing drug-degrading enzymes can continuously detoxify the environment, while the drug inhibits microbial growth and reduces the number of cells contributing to detoxification [32, 47–49]. This generates a population–environment feedback loop. Moreover, microbial communities often experience variations in resource availability and population bottlenecks. Environmental variability (EV) and demographic fluctuations (DFs) are therefore often interdependent: environmental changes affect population abundance and hence the strength of demographic noise, while the population modifies its environment through collective drug degradation.

Here, we have investigated this population–environment feedback for a clonal population of *β*-lactamase-producing bacteria exposed to a *β*-lactam antibiotic in chemostat-inspired settings. We considered two model variants: a chemostat model with continuous drug supply and removal, and a model without drug input or outflow. In both cases, bacteria degrade the antibiotic at a rate proportional to their abundance. Temporal variations in resource availability are represented by a binary-switching carrying capacity that modulates the population death rate. The resulting dynamics couple three processes: bacterial abundance controls drug degradation, antibiotic concentration determines bacterial growth, and resource availability modulates the population decline. Both model variants initially exhibit a race between population extinction and drug inactivation (Phase I). If the population detoxifies the environment before becoming extinct, growth is restored and the population can recover (Phase II). By combining analytical methods with extensive stochastic simulations, we have characterised the extinction probability and conditional mean extinction time. In particular, we have analysed how the extinction–survival transition depends on the initial drug concentration and inoculum size, the drug supply-to-removal ratio, and the rate of environmental switching. Our central result is that environmental switching can strongly impair collective drug degradation and substantially enhance the extinction probability. In the chemostat model, a particularly interesting regime arises under slow and intermediate switching for an identified range of drug supply-to-removal ratios. In this regime, the population may initially inactivate the drug and enter Phase II, but subsequent switches to resource-poor conditions can reduce its abundance for the drug concentration to re-cross the inactivation threshold leading the population back in Phase I. This return to growth-inhibition eventually leads to late population extinction, producing a contribution to the extinction probability that is missed by an analysis restricted to the first threshold crossing. These results are a striking illustration of how EV and DFs can jointly undermine cooperative resistance.

The ability of *β*-lactamase producers to survive does not depend only on whether drug degradation is possible under fixed conditions, but also on whether sufficiently many of them persist to detoxify the environment and maintain the drug concentration below the inhibitory threshold. EV can hinder this cooperative protection by creating demographic bottlenecks. Conversely, larger inocula and sustained resource-rich conditions strengthen collective defence. Our results therefore connect the inoculum effect and collective resistance to EV and DFs, completing earlier work on cooperative resistance in fluctuating and spatially fragmented populations [27, 29, 31, 49, 60]. Importantly, the fluctuation-driven late-extinction regime following threshold re-crossing shows that recovery can be transient and does not always imply lasting survival.

The drug inactivation threshold *a*_th_ represents the single-cell minimum inhibitory concentration (scMIC), rather than the inoculum-dependent population MIC [49, 60]. Thus, survival at *a*_0_ *> a*_th_, or when the long-term average drug concentration exceeds *a*_th_, is consistent with the inoculum effect: collective drug degradation allows a population of initial size *N*_0_ to survive above the scMIC [59]. For computational tractability, we have simulated populations with carrying capacities of order 10^2^, for which the extinction–survival crossovers remain close to *a*_th_. Larger populations sustain detoxification at higher drug concentrations, shifting the crossovers further above the scMIC. Note that microfluidic and single-cell techniques allow to perform experiments with small populations of 10^2^ cells [87–89].

Our conclusions should, of course, be interpreted in light of the model assumptions. The binary carrying capacity provides a simple representation of abrupt environmental switches. This commonly used description approximates experimental conditions and can be generalised to account for more gradual or periodic environmental variability [14, 24, 26]. We have used a linear degradation term, but have verified that, for biologically realistic parameters, this approximation yields results similar to those obtained with nonlinear Michaelis–Menten kinetics. The drug-degradation process is not restricted to a particular mechanism, as it provides a coarse-grained description of both cell-associated and extracellular degradation. This is relevant because *β*-lactams can be degraded by enzymes in the periplasm or in the extracellular environment [90, 91]. We have assumed that active enzymes are approximately proportional to the bacterial abundance. If extracellular enzymes accumulate or persists independently of the population, the modelling of the drug degradation should be modified.

Natural generalisations of this study include competing producer and non-producer populations. Spatial structure is another important direction, including metapopulations and fragmented habitats [30, 31, 49]. In serial-dilution models inspired by batch-culture experiments, the mechanisms identified here would be studied under cycles of growth, dilution, and migration [92]. These extensions would help establish how EV, spatial organisation, and community composition can jointly promote or undermine cooperative antimicrobial resistance.

## Supporting information

Supplementary Material contains additional information and computational details

## Data availability

The data and codes that support the findings of this study are available on Fighsare at https://doi.org/10.6084/m9.figshare.35183914 [93].

## Authors’ contributions

S.P.S: formal analysis, investigation, methodology, software, validation, data curation, visualization, writing—original draft, writing—review and editing; L.H.-N.: conceptualization, formal analysis, investigation, methodology, validation, visualization (supporting), writing—original draft (supporting), writing—review and editing; M.M.: conceptualization, formal analysis, funding acquisition, methodology, project administration, supervision, validation, visualization (supporting), writing—original draft, writing—review and editing.

## ACKNOWLEDGMENTS

The support of a Ph.D. scholarship to S. P. S. by the Leeds-York-Hull Natural Environment Research Council (NERC) Doctoral Training Partnership (DTP) Panorama under grant NE/S007458/1 is thankfully acknowledged. L.H.-N. and M.M. gratefully acknowledge partial support from the U.K. Engineering and Physical Sciences Research Council (EPSRC) under the Grant No. EP/V014439/1 for the project ‘DMS-EPSRC Eco-Evolutionary Dynamics of Fluctuating Populations’ (https://eedfp.com/). The authors are grateful to A. M. Rucklidge for useful discussions. Part of this work was undertaken on ARC4, part of the High Performance Computing facilities at the University of Leeds, UK.

## Footnotes

1 We remember that in the mean-field analysis *t*\* is determined by solving Eq. (3), interpreted as an ordinary differential equation, for *a*(*t*\*) = *a*_th_.

## REFERENCES

[1] M. E. Hibbing, C. Fuqua, M. R. Parsek, and S. B. Peterson. Bacterial competition: Surviving and thriving in the microbial jungle. Nat. Rev. Microbiol., 8(1):15–25, 2010.

[2] S. Widder and et al. Challenges in microbial ecology: building predictive understanding of community function and dynamics. ISME J., 10:2557–2568, 2016.

[3] J. Nguyen, J. Lara-Gutiérrez, and R. Stocker. Environmental fluctuations and their effects on microbial communities, populations and individuals. FEMS Microbiol. Rev., 45:fuaa068, 2021.

[4] A. Murugan, K. Husain, and M.J. Rust et al. Roadmap on biology in time varying environments. Phys. Biol., 18:041502, 2021.

[5] P. Chesson. Multispecies competition in variable environments. Theoretical Population Biology, 45:227, 1994.

[6] S. A. Smits and et al. Seasonal cycling in the gut microbiome of the hadza hunter-gatherers of tanzania. Science, 357:802–805, 2017.

[7] F. Cignarella and et al. Intermittent fasting confers protection in cns autoimmunity by altering the gut microbiota. Cell Metab., 27:1222–1235, 2018.

[8] J. Cremer, A. Melbinger, K. Wienand, T. Heriquez, H. Jung, and E. Frey. Cooperation in microbial populations: Theory and experimental model systems. J. Mol. Biol., 431:4599, 2019.

[9] A. Rodríguez-Verdugo, C. Vulin, and M. Ackermann. The rate of environmental fluctuations shapes ecological dynamics in a two-species microbial system. Ecol. Lett., 22(5):838–846, 2019.

[10] F. Abdul-Rahman, D. Tranchina, and D. Gresham. Fluctuating environments maintain genetic diversity through neutral fitness effects and balancing selection. Mol. Biol. Evol., 38(10):4362–4375, 2021.

[11] W.J. Ewens. Mathematical Population Genetics. Springer, New York, 2004.

[12] J. F. Crow and M. Kimura. An Introduction to Population Genetics Theory. Blackburn Press, Caldwell, NJ, USA, 2009.

[13] U. Dobramysl, M. Mobilia, M. Pleimling, and U. C. Täuber. Stochastic population dynamics in spatially extended predator–prey systems. J. Phys. A: Math. Theor., 51:063001, 2018.

[14] M. Mobilia. Dynamics of fluctuating populations in multi-state switching environments, 2026. URL: 10.64898/2026.08.11.744206.

[15] J. Roughgarden. Theory of Population Genetics and Evolutionary Ecology: An Introduction. Macmillan, New York, USA, 1979.

[16] J. S. Chuang, O. Rivoire, and S. Leibler. Simpson’s paradox in a synthetic microbial system. Science, 323:20150171, 2009.

[17] A. Melbinger, J. Cremer, and E. Frey. Evolutionary game theory in growing populations. Phys. Rev. Lett., 105(17):178101, 2010.

[18] J. Cremer, A. Melbinger, and E. Frey. Frey, evolutionary and population dynamics: A coupled approach. Phys. Rev. E, 84:051921, 2011.

[19] J. Cremer, A. Melbinger, and E. Frey. Growth dynamics and the evolution of cooperation in microbial populations. Scientific Reports, 2:281, 2012.

[20] A. Sanchez and J. Gore. Feedback between population and evolutionary dynamics determines the fate of social microbial populations. PLoS Biol, 11:e101547, 2013.

[21] K. Wienand, E. Frey, and M. Mobilia. Evolution of a Fluctuating Population in a Randomly Switching Environment. Phys. Rev. Lett., 119(15):158301, 2017.

[22] K. Wienand, E. Frey, and M. Mobilia. Eco-evolutionary dynamics of a population with randomly switching carrying capacity. J. R. Soc. Interface, 15(145):20180343, 2018.

[23] R. West and M. Mobilia. Fixation properties of rock-paper-scissors games in fluctuating populations. J. Theor. Biol., 491:110135, 2020.

[24] A. Taitelbaum, R. West, M. Assaf, and M. Mobilia. Population Dynamics in a Changing Environment: Random versus Periodic Switching. Phys. Rev. Letters, 125(4):048105, 2020.

[25] S. Shibasaki, M. Mobilia, and S. Mitri. Exclusion of the fittest predicts microbial community diversity in fluctuating environments. J. R. Soc. Interface, 18(183):20210613, 2021.

[26] A. Taitelbaum, R. West, M. Mobilia, and M. Assaf. Evolutionary dynamics in a varying environment: Continuous versus discrete noise. Phys. Rev. Res., 5(2):L022004, 2023.

[27] L. Hernández-Navarro, M. Asker, A. M. Rucklidge, and M. Mobilia. Coupled environmental and demographic fluctuations shape the evolution of cooperative antimicrobial resistance. J. R. Soc. Interface, 20(208):20230393, 2023.

[28] M. Asker, L. Hernández-Navarro, A. M. Rucklidge, and M. Mobilia. Coexistence of Competing Microbial Strains under Twofold Environmental Variability and Demographic Fluctuations. New J. Phys., 25(12):123010, 2023.

[29] L. Hernández-Navarro, M. Asker, and M. Mobilia. Eco-evolutionary dynamics of cooperative antimicrobial resistance in a population of fluctuating volume and size. J. Phys. A: Math. Theor., 57(26):265003, 2024.

[30] M. Asker, M. Swailem, U. C. Täuber, and M. Mobilia. Fixation and extinction in time-fluctuating spatially structured metapopulations. Phys. Rev. Res., 7:043205, 2025.

[31] L. Hernández-Navarro, K. Distefano, U. C. Täuber, and Mobilia M. Slow spatial migration can help eradicate cooperative antimicrobial resistance in time-varying environments. PLoS Comput. Biol., 22(3):e1013997, 2026.

[32] E. A. Yurtsev, H. X. Chao, M. S. Datta, T. Artemova, and J. Gore. Bacterial cheating drives the population dynamics of cooperative antibiotic resistance plasmids. Mol. Syst. Biol., 9:683, 2013.

[33] K. M. Hallinen, J. Karslake, and K. B. Wood. Delayed antibiotic exposure induces population collapse in enterococcal communities with drug-resistant subpopulations. eLife, 9:e52813, 2020.

[34] J. Coates, B. R. Park, D. Le, E. Şimşek, W. Chaudhry, and M. Kim. Antibiotic-induced population fluctuations and stochastic clearance of bacteria. eLife, 7:e32976, 2018.

[35] N. Mahrt, A. Tietze, S. Künzel, S. Franzenburg, C. Barbosa, G. Jansen, and H. Schulenburg. Bottleneck size and selection level reproducibly impact evolution of antibiotic resistance. Nat. Ecol. Evol., 5(9):1233–1242, 2021.

[36] M. J. Bottery, J. W. Pitchford, and V. P. Friman. Ecology and evolution of antimicrobial resistance in bacterial communities. ISME J., 15(4):939–948, 2021.

[37] M. Raatz and A. Traulsen. Promoting extinction or minimizing growth? The impact of treatment on trait trajectories in evolving populations. Evolution, 77(6):1408–1421, 2023.

[38] C. Fruet, E. L. Müller, C. Loverdo, and A.-F. Bitbol. Spatial structure facilitates evolutionary rescue by drug resistance. PLoS Comput Biol, 21(4):e1012861, 2025.

[39] L. M. Wahl, P. J. Gerrish, and I. Saika-Voivod. Evaluating the impact of population bottlenecks in experimental evolution. Genetics, 162:961, 2002.

[40] Z. Patwa and L. M. Wahl. Adaptation Rates of Lytic Viruses Depend Critically on Whether Host Cells Survive the Bottleneck. Evolution, 64(4):1166–1172, 2010.

[41] M. A. Brockhurst. Population bottlenecks promote cooperation in bacterial biofilms. PLoS One, 2:e634, 2007.

[42] J O’Neill. Tackling drug-resistant infections globally: final report and recommendations. Report, 2016.

[43] M. Naghavi, S. E. Vollset, K. S. Ikuta, L. R. Swetschinski, A. P. Gray, E. E. Wool, G. R. Aguilar, T. Mestrovic, G. Smith, C. Han, et al. Global burden of bacterial antimicrobial resistance 1990–2021: a systematic analysis with forecasts to 2050. Lancet, 404(10459):1199–1226, 2024.

[44] D M Livermore. beta-lactamases in laboratory and clinical resistance. Clin. Microbiol. Rev., 8(4):557, 1995.

[45] K. Bush and P. A. Bradford. β-lactams and β-lactamase inhibitors: an overview. Cold Spring Harb. Perspect. Med., 6(8):a025247, 2016.

[46] C. L. Tooke, P. Hinchliffe, E. C. Bragginton, C. K. Colenso, V. H. A. Hirvonen, Y. Takebayashi, and J. Spencer. β-lactamases and β-lactamase inhibitors in the 21st century. J. Mol. Biol., 431(18):3472, 2019.

[47] N. M. Vega and J. Gore. Collective antibiotic resistance: mechanisms and implications. Curr. Opin. Microbiol., 21:28–34, 2014.

[48] M. Saebelfeld, S. G. Das, A. Hagenbeek, J. Krug, and J. A. G. M. de Visser. Stochastic establishment of β-lactam-resistant Escherichia coli mutants reveals conditions for collective resistance. Proc. R. Soc. B: Biol. Sci., 289(1974):20212486, 2022.

[49] N. Verdon, O. Popescu, S. Titmuss, and R. J. Allen. Habitat fragmentation enhances microbial collective defence. J. R. Soc. Interface, 22:20240611, 2025.

[50] R. J. Lindsay, P. J. Holder, M. Hewlett, and I. Gudelj. Experimental evolution of yeast shows that public-goods upregulation can evolve despite challenges from exploitative non-producers. Nat. Commun., 15:7810, 2024.

[51] S. P. Mizrahi, A. Goyal, and J. Gore. Community interactions drive the evolution of antibiotic tolerance in bacteria. Proc. Natl. Acad. Sci. U. S. A., 120(3):e2209043119, 2023.

[52] A. Sichert and O. X. Cordero. Polysaccharide-bacteria interactions from the lens of evolutionary ecology. Front. Microbiol., 12:705082,1–10, 2021.

[53] H. R. Meredith, J. K. Srimani, A. J. Lee, A. J. Lopatkin, and L. You. Collective antibiotic tolerance: mechanisms, dynamics and intervention. Nat. Chem. Biol., 11:182, 2015.

[54] M. J. Bottery, A. J. Wood, and M. A. Brockhurst. Selective conditions for a multidrug resistance plasmid depend on the sociality of antibiotic resistance. Antimicrob. Agents Chemother., 60(4):2524–2527, 2016.

[55] H. L. Smith and P. E. Waltman. The theory of the chemostat: dynamics of microbial competition. Cambridge University Press, 1995.

[56] T. Yoshida, L. Jones, S. Ellner, and et al. Rapid evolution drives ecological dynamics in a predator–prey system. Nature, 424:303–306, 2003.

[57] G. Lambert and E. Kussell. Memory and fintess optimization of bacteria under fluctuating environments. PLoS Genet., 10(9):e1004556, 2014.

[58] S. Li, N. Abdulkadir, F. Schattenberg, U. Nunes da Rocha, V. Grimm, S. Müller, and Z. Liu. Stabilizing microbial communities by looped mass transfer. Proc. Natl. Acad. Sci. U.S.A., 119:e2117814119, 2022.

[59] T. Artemova, Y. Gerardin, C. Dudley, N. M. Vega, and J. Gore. Isolated cell behavior drives the evolution of antibiotic resistance. Mol Syst Biol, 11(822):1–11, 2015.

[60] L. Geyrhofer, P. Ruelens, A. D. Farr, D. Pesce, J. A. G. M. de Visser, and N Brenner. Minimal surviving inoculum in collective antibiotic resistance. mBio, 14(2):e02456–22, 2023.

[61] S. P. Singh, L. Hernàndez-Navarro, and M. Mobilia. Supplemental material to “environmental fluctuations can undermine microbial cooperative resistance in chemostat models”. https://www.biorxiv.org/content/10.64898/2026.12.07.771774v1.supplementary-material, 2026. (Supplementary material to this bioRxiv preprint). In the main text, Eq. (Sn) and Fig. Sn refer respectively to Equation and Figure n of the SM.

[62] D. I. Andersson and D. Hughes. Persistence of antibiotic resistance in bacterial populations. FEMS Microbiol. Rev., 35(5):901, 2011.

[63] L. J. S. Allen. An Introduction to Stochastic Processes with Applications to Biology. Pearson Education, 1 edition, April 2003.

[64] M. H. A. Davis. Piecewise-Deterministic Markov Processes: A General Class of Non-Diffusion Stochastic Models. Journal of the Royal Statistical Society. Series B (Methodological), 46(3):353–388, 1984.

[65] R. Rudnicki and M. Tyran-Kamińska. Piecewise deterministic markov processes in biological models. In Jacek Banasiak, Adam Bobrowski, and Mirosław Lachowicz, editors, Semigroups of Operators – Theory and Applications, volume 113 of Springer Proceedings in Mathematics & Statistics, pages 235–255. Springer International Publishing, 2015.

[66] T. M. Smith and R. L. Smith. Elements of Ecology. Pearson, 2015.

[67] L. Witting, J. Seiffarth, B. Stute, T. Schulze, J. M. Hofer, K. Nöh, M. Eisenhut, A. P. M. Weber, E. von Lieres, and D. Kohlheyer. A microfluidic system for the cultivation of cyanobacteria with precise light intensity and CO2 control: Enabling growth data acquisition at single-cell resolution. Lab on a Chip, 2024.

[68] R. Hengge-Aronis. Survival of hunger and stress: The role of rpoS in early stationary phase gene regulation in E. coli. Cell, 72(2):165–168, 1993.

[69] C. R. Morley, J. A. Trofymow, D. C. Coleman, and C. Cambardella. Effects of freeze-thaw stress on bacterial populations in soil microcosms. Microb. Ecol., 9(4):329–340, 1983.

[70] F. Vasi, M. Travisano, and R. E. Lenski. Long-Term Experimental Evolution in Escherichia coli. II. Changes in Life-History Traits During Adaptation to a Seasonal Environment. Am. Nat., 144(3):432–456, 1994.

[71] L. M Wahl, P. J. Gerrish, and I. Saika-Voivod. Evaluating the Impact of Population Bottlenecks in Experimental Evolution. Genetics, 162(2):961–971, 2002.

[72] C. A. Fux, J. W. Costerton, P. S. Stewart, and P. Stoodley. Survival strategies of infectious biofilms. Trends Microbiol., 13(1):34–40, 2005.

[73] M. A. Brockhurst, A. Buckling, and A. Gardner. Cooperation peaks at intermediate disturbance. Curr. Biol., 17:761, 2007.

[74] M. Acar, J. T Mettetal, and A. van Oudenaarden. Stochastic switching as a survival strategy in fluctuating environments. Nat. Genet., 40(4):471–475, 2008.

[75] T. Proft. Microbial Toxins: Current Research and Future Trends. Caister Academic Press, 2009.

[76] J. G. Caporaso, C. L. Lauber, E. K. Costello, D. Berg-Lyons, A. Gonzalez, J. Stombaugh, D. Knights, P. Gajer, J. Ravel, N. Fierer, J. I. Gordon, and R. Knight. Moving pictures of the human microbiome. Genome Biol., 12:R50, 2011.

[77] Y. Himeoka and N. Mitarai. Dynamics of bacterial populations under the feast-famine cycles. Phys. Rev. Res., 2:013372, 2020.

[78] P. Tu, L. Chi, W. Bodnar, Z. Zhang, B. Gao, X. Bian, J. Stewart, R. Fry, and K. Lu. Gut microbiome toxicity: Connecting the environment and gut microbiome-associated diseases. Toxics, 8:19, 2020.

[79] M. Thattai and A. van Oudenaarden. Stochastic gene expression in fluctuating environments. Genetics, 167(1):523, 2004.

[80] E. Kussell, R. Kishony, N. Q. Balaban, and S. Leibler. Bacterial persistence: A model of survival in changing environments. Genetics, 169(4):1807, 2005.

[81] I. Bena. Dichotomous Markov Noise: Exact results for out-of-equilibrium systems. International Journal of Modern Physics B, 20:2825, 2006.

[82] W. Horsthemke and R. Lefever. Noise-Induced Transitions. Springer, Berlin, 2006.

[83] L. Ridolfi, P. D’Odorico, and F. Laio. Noise-Induced Phenomena in the Envionmental Sciences. Cambridge University Press, Cambridge, U.K., 2011.

[84] M Assaf and B Meerson. Wkb theory of large deviations in stochastic populations. J. Phys. A: Math. Theor., 50:263001, 2017.

[85] M. Assaf and M. Mobilia. Large fluctuations and fixation in evolutionary games. J. Stat. Mech., P09009, 2010.

[86] M. Assaf and M. Mobilia. Fixation of a deleterious allele under mutation pressure and finite selection intensity. J. Theor. Biol., 275:93, 2011.

[87] J. E. Keymer, P. Galajda, C. Muldoon, S. Park, and R. H. Austin. Bacterial metapopulations in nanofabricated landscapes. Proc. Natl. Acad. Sci. U. S. A., 103(46):17290–17295, 2006.

[88] R. H. Hsu, R. L. Clark, J. W. Tan, J. C. Ahn, S. Gupta, P. A. Romero, and O. S. Venturelli. Microbial Interaction Network Inference in Microfluidic Droplets. Cell Systems, 9(3):229–242.e4, 2019.

[89] K. Totlani, J.-W. Hurkmans, W. M. van Gulik, M. T. Kreutzer, and V. van Steijn. Scalable microfluidic droplet on-demand generator for non-steady operation of droplet-based assays. Lab Chip, 20(8):1398–1409, 2020.

[90] R. Gross, M. Mungan, S. G. Das, M. Yüksel, B. Maier, T. Bollenbach, J. G. M. de Visser, and J. Krug. Contributions of intra- and extracellular antibiotic degradation to collective β-lactam survival. Proc. Natl. Acad. Sci. U. S. A., 123(29):e2526410123, 2026.

[91] Q. Wang, S. Wei, and J. S. Madsen. Cooperative resistance varies among β-lactamases in Escherichia coli, with some enabling cross-protection and sustained extracellular activity. Commun. Biol., 8:968, 2025.

[92] A. Abbara and A.-F. Bitbol. Frequent asymmetric migrations suppress natural selection in spatially structured populations. PNAS Nexus, 2(11):pgad392, 2023.

[93] S. P. Singh, L. Hernández-Navarro, and M. Mobilia. Supporting data and codes. Figshare, 2026. URL: 10.6084/m9.figshare.35183914.

