## Supplementary Material contains additional information and computational details for "Environmental fluctuations can undermine microbial cooperative resistance in chemostat models"

*Corresponding authors: bcfb6261@leeds.ac.uk, M.Mobilia@leeds.ac.uk


December 7, 2026

In this Supplementary Material document, we provide additional details and supporting material to the manuscript “Environmental fluctuations can undermine microbial cooperative resistance in chemostat models”. Throughout this document, Eq. ($m$) and Fig $n$ refer, respectively, to Equation ($m$) and Figure $n$ of the main manuscript.

#### A Relation with the classical chemostat theory

In this section, we discuss the relation between the coarse-grained description of the microbial dynamics with the classical chemostat theory of nutrient-limited dynamics [1]. While the modelling of the antibiotic kinetics is discussed in detail in Sec. B, we here focus on nutrient dynamics and show that, in a biologically relevant regime, nutrient limitation and depletion can be encoded into a logistic population equation, with fluctuations in nutrient abundance represented by a binary-switching carrying capacity.

The starting point is the classical chemostat model derived from the mass-balance principles applied to the Nutrient-Culture-Outflow diagram described in [1], of which we formulate a coarse-grained version.

The classical Nutrient-Culture-Outflow chemostat model consists of three main elements. (1) Nutrient inflow: introduction of substrate at concentration $s_{\text{in}}$; (2) Culture: microbes consume substrate and grow; and (3) Outflow: biomass and substrate are removed at a dilution rate $D$. Here, $D = F/V$, where $F$ is the volumetric flow rate and $V$ is the constant culture volume. The corresponding experimental setup is illustrated schematically in Fig. S1 (a) for the chemostat model with continous antimicrobial input and output. Fig. S1 (b) is the schematic of the setup corresponding to the without-drug-input model in which there is only an initial input of antibiotic (see below). The nutrient inlet provides the culture vessel with the limiting substrate, while the outflow removes biomass and substrate. The switching inlet allows the nutrient supply to alternate between supply from nutrient-rich and nutrient-poor media. In this classical formulation, population limitation arises from substrate depletion. As substrate is consumed, the microbial growth rate $\mu(s)$ decreases, stopping population growth. In a suitable regime, this mechanism can be recast in the form of a logistic equation for the population density, whose stochastic version is directly related to the models studied here; see Sec. 2 and G.

(*a*) Fluctuating resources and $b_{\text{in}} > 0, b_{\text{out}} > 0$

(*b*) Fluctuating resources and $b_{\text{in}} = b_{\text{out}} = 0$

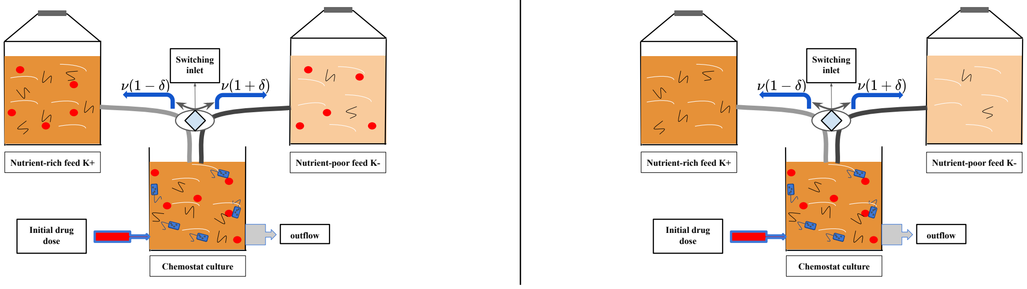


Figure S1: Schematic illustration of the fluctuating resource environments considered in our models. Red dots indicate the antibiotic and blue rectangles represent the microbial population only present in the bottom tank representing the chemostat culture. (a) Chemostat model with continuous nutrient and antimicrobial inflow and outflow ($b_{\text{in}} > 0, b_{\text{out}} > 0$). The initial concentration of antibiotic ($a_0$) is represented by the arrow next to the red box, and there is a continuous inflow of nutrients and antibiotic from two media (top left and right). In addition to nutrients, both media also supply antibiotic at a rate $b_{\text{in}} > 0$ (see text). (b) Model without continuous antimicrobial input or removal ($b_{\text{in}} = b_{\text{out}} = 0$), where the antimicrobial is introduced through an initial dose (arrow next to red box). In both models, the nutrient supply switches back and forth endlessly between nutrient-rich (darker background) and nutrient-poor (lighter background) media at rate $\nu_{\pm} = \nu(1 \mp \delta)$ (double arrows), corresponding to effective carrying capacities $K_+$ and $K_-$, respectively (see Sec. 2).

In the classical chemostat theory, the equation for the biomass, denoted by $x$ (and related to the microbial population size $N(t)$ in our model) is coupled to the concentration of limiting nutrient substrate, called $s(t)$. Classical mass balance equations for $x$ and $s$ are [1]

$$\dot{x} = [\mu(s) - D]x \quad \text{and} \quad \dot{s} = D(s_{\text{in}} - s) - \frac{1}{Y}\mu(s)x,$$

where $D$ is the dilution rate, $\mu(s)$ is the microbial growth rate that depends on the substrate concentration, $s_{\text{in}}$ is the substrate concentration in the incoming nutrient medium, and $Y$ is the biomass yield coefficient, describing the amount of biomass produced per unit of substrate consumed. The biomass concentration $x$ is proportional to the microbial population size $N(t)$ in our model, while the effect of $s$ on the growth rate $\mu$ is encoded in the carrying capacity $K$.

The relation with the logistic dynamics can be established by assuming that the substrate concentration relaxes sufficiently rapidly compared with biomass, i.e. assuming $\dot{s} \approx 0$, giving $s - s_{\text{in}} \approx -\mu(s)x/DY$. For sufficiently small substrate depletion, we may approximate $\mu(s) \approx \mu(s_{\text{in}})$ and linearise the growth function $s_{\text{in}}$, yielding $\mu(s) \approx \mu(s_{\text{in}}) + \mu'(s_{\text{in}})(s - s_{\text{in}})$. Substituting these expressions into the classical biomass equation gives

$$\dot{x} = \big(\mu(s_{\text{in}}) - D\big)x - \frac{\mu'(s_{\text{in}})\mu(s_{\text{in}})}{DY}x^2,$$

where the linear term represents the net microbial growth rate, accounting for reproduction and dilution, while the negative quadratic term represents density-dependent population limitation arising from nutrient depletion. The nonlinear term therefore stems from the reduction in nutrient availability as biomass increases; see, e.g., Ref. [1].

**Interpretation of the effective carrying capacity.** In the regime where we can assume rapid substrate relaxation and relatively small deviations from $s_{\text{in}}$, the mass equation for the biomass can therefore be recast in the logistic form

$$\dot{x} = \frac{x}{\tau} - \frac{x^2}{K_0} = \frac{x}{\tau}\left(1 - \frac{x}{K_0/\tau}\right),$$

where $1/\tau = \mu(s_{\text{in}}) - D$ and $1/K_0 = \mu'(s_{\text{in}})\mu(s_{\text{in}})/DY$. For $\tau > 0$ and $K_0 > 0$, its non-zero equilibrium, $x^* = K_0/\tau$, corresponds to the biomass concentration sustained by the balance between nutrient supply, consumption, and dilution. Thus, in this regime, we can define the effective carrying capacity as

$$K_{\text{eff}} = \frac{K_0}{\tau} = DY \left( \frac{\mu(s_{\text{in}}) - D}{\mu'(s_{\text{in}})\mu(s_{\text{in}})} \right) > 0,$$

when $\mu(s_{\text{in}}) > D$ and $\mu'(s_{\text{in}}) > 0$, and the logistic equation takes its standard form: $\dot{x} = \frac{x}{\tau}\left(1 - \frac{x}{K_{\text{eff}}}\right)$. In this description, $K_{\text{eff}} > 0$ is the actual equilibrium biomass concentration. In our coarse-grained population model, after expressing biomass in terms of microbial population size we identify the growth rate coefficient $\gamma = 1/\tau$ and the carrying capacity $K = K_{\text{eff}}$. By rescaling time according to $t' = t/\tau = \gamma t$, we can set $\gamma = 1$ without loss of generality (see Sec. 2.1). This gives the mean field logistic equation $dx/dt' = x(1 - x/K)$, where we have set $K_{\text{eff}} = K$ and $\tau = 1/\gamma = 1$.

**Binary-switching carrying capacity.** As explained in Sec. 2.1, the population dynamics is represented as a birth-death process where the per capita death rate is $N/K$, which leads to (stochastic) logistic dynamics in Phase II; see Sec. 5 and G. Here, the variance of resource abundance is envisioned in a chemostat setting as the switching inflow of nutrients (switching at rate $\nu_{\pm} = \nu(1 \mp \delta)$) from two media containing different concentration of resources; see Fig. S1(a). In our coarse-grained description, the switching of substrate concentration is represented by a binary switching carrying capacity $K \in \{K_-, K_+\}$ given by Eq. (5). In this formulation, $K = K_+$ corresponds to resources inflow from the nutrient-rich medium, whereas $K = K_- < K_+$ represents the supply from the nutrient-poor medium. As illustrated in Fig. S1, switching between the two nutrient supplies changes the amount of resources available to the microbial population, which is represented by the carrying capacity switching from $K_{\pm}$ to $K_{\mp}$ at rate $\nu_{\pm} = \nu(1 \mp \delta)$ [2], see Sec. 2.2. Within this coarse-grained description, the microbial dynamics is controlled by the time-varying resource availability without using the nutrient concentration as an additional dynamical variable. In our chemostat model ($b_{\text{in}} > 0, b_{\text{out}} > 0$), in addition to the inflow/outflow of nutrients, there is continuous supply and removal of antimicrobial, represented by the terms $b_{\text{in}}$ and $-b_{\text{out}}a$ in Eq. (3). In the chemostat setting of Fig. S1(a), these correspond to $b_{\text{out}} = D$ and $b_{\text{in}} = Da_{\text{in}}$, where $a_{\text{in}}$ is antimicrobial concentration in the inflowing medium.

We have also considered a simpler model variant with $b_{\text{in}} = b_{\text{out}} = 0$ (without-drug-input model) for which, according to Eq. (4), we assume that there is no drug inflow/outflow, and the antimicrobial concentration decreases only due to the degradation by enzyme-producing bacteria. In the chemostat setting of Fig. S1(b), this is represented by the absence of antibiotic concentration in either the nutrient-rich or nutrient-poor media, with the only drug input coming from the initial dosage at concentration $a_0$. In the set-up of Fig. S1(b) there is outflow of biomass and substrate, whereas Eq. (3) ignores drug removal. When the outflow of antimicrobial can be neglected by assuming that bacterial degradation dominates removal over the timescale of interest, the schematic of Fig. S1(b) represents the without-drug-input model in the regime where $D \ll \alpha N$.

### B Relation with the Michaelis-Menten kinetics

In this section, we discuss the modelling of the antibiotic dynamics and its degradation. Specifically, we consider that the drug degradation follows the Michaelis-Menten (MM) kinetics [3,4] and compare the results with those obtained using Eqs. (3) and (4) for the dynamics of the antibiotic concentration $a(t)$. In Eqs. (3) and (4), the drug is degraded according to the linear term $-\alpha N a$, where $N$ is the fluctuating size of the population (see the transition rates (2)) and $\alpha$ is the effective degradation rate. This parameter can be obtained as the low-concentration limit of Michaelis-Menten enzyme kinetics which, in the absence of inflow/outflow of antimicrobial, is given by

$$\dot{a} = -c_{\text{MM}} N \frac{a}{a + K_M}, \tag{S1}$$

where $K_M$ is the Michaelis constant and $c_{\text{MM}}$ is the maximum degradation rate per cell. This equation has to be compared with Eq. (4).

When the antibiotic concentration is sufficiently smaller than the Michaelis constant ($a \ll K_M$), the nonlinear term on the right-hand-side (RHS) of (S1) can be expanded as $a/(a+K_M) = \frac{a/K_M}{1+a/K_M} \approx \frac{a}{K_M}$, yielding $\dot{a} \approx -\frac{c_{\text{MM}}}{K_M} N a$. Writing, $\alpha = \frac{c_{\text{MM}}}{K_M}$ we recover the coarse-grained Eq. (4). Similarly, in the chemostat model, the MM kinetics leads to $\dot{a} = b_{\text{in}} - b_{\text{out}}a - c_{\text{MM}} N \frac{a}{a+K_M}$, which can be linearized

$(a)$ $(b)$ $(c)$

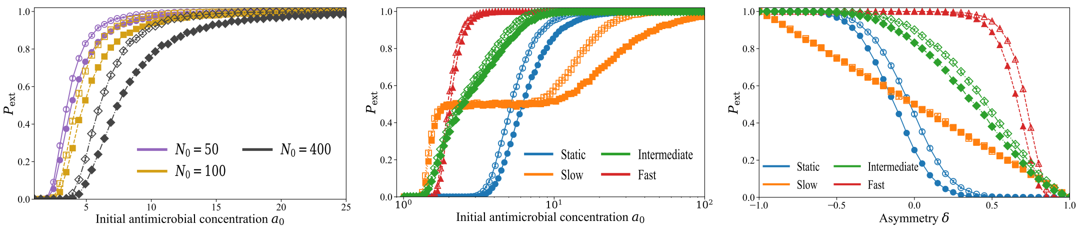


Figure S2: Comparison of the population extinction probability $P_{\text{ext}}$ in the without-drug-input model ($b_{\text{in}} = b_{\text{out}} = 0$) with Michaelis-Menten kinetics (empty symbols) and linear degradation according to Eq. (4) (full symbols); see text. (a) $P_{\text{ext}}$ vs. initial antimicrobial concentration $a_0$ for a constant carrying capacity $K = \bar{K}$ and different inoculum sizes: $N_0 = 50$ (circles, purple), 100 (squares, gold), 400 (diamonds, black). (b) $P_{\text{ext}}(a_0)$ when the population is subject to a carrying capacity switching according to Eq. (5), with $N_0 = \langle K \rangle, \delta = 0$ and $\nu = 100$ (red, triangles), 0.1 (green, diamonds), $10^{-4}$ (orange, squares). For reference, we also show $P_{\text{ext}}(a_0)$ in the case of $K = \bar{K}$ constant (blue, circles). (c) $P_{\text{ext}}$ vs. $\delta$ when the population is subject to a fast/intermediate/slow-switching $K$ and $K = \bar{K}$ constant, with $N_0 = \langle K \rangle, \delta = 0, a_0 = 5$. The colours and symbols are as in (b). Other parameters are: $\alpha = 0.0014$, $a_{\text{th}} = 1$, $K_M = 25$, and $c_{\text{MM}} = \alpha K_M = 0.035$, $K_- = 50$, $K_+ = 400$, $\bar{K} = \langle K \rangle = 225$.

when $a \ll K_M$, yielding $b_{\text{in}} - b_{\text{out}}a - \alpha N a$, with $\alpha = \frac{c_{\text{MM}}}{K_M}$, which coincides with Eq. (3). The simplified (linear) drug-degradation form $-\alpha N a$ used in Eqs. (3) and (4) is thus simply related to the MM kinetics when the drug concentration remains sufficiently low with respect to $K_M$.

In our simulations, we use the experimentally motivated value $K_M = 25$, based on the experimentally reported range ($4.9 - 26.5 \mu$g/ml) for $\beta$-lactamase kinetics that is reported in Ref. [5]. The rate $c_{\text{MM}}$ is estimated from the data used in Ref. [3], where the enzymatic degradation parameter is $br_{\text{max}} = 3.5 \times 10^{-8} \mu\text{g} \cdot \text{ cell}^{-1} \cdot \text{ min}^{-1}$, with $b$ the number of enzyme molecules per cell and $r_{\text{max}}$ the maximum degradation rate per enzyme. Taking an effective system volume $V = 10^{-4}\,\text{ml} = 100\,\text{nl}$ and a microbial generation time of 100 minutes gives $c_{\text{MM}} = 100\,br_{\text{max}}/V = 0.035$. Together with $K_M = 25$, this yields $\alpha = c_{\text{MM}}/K_M = 1.4 \times 10^{-3}$, the value used in all simulations. These parameter choices are experimentally motivated and represent a biologically realistic regime for enzymatic antibiotic degradation. The assumed effective volume and generation timescale are also compatible with nanolitre-scale microfluidic microbial cultures and microchemostats [6,7].

The initial antibiotic concentration in our work is chosen as $a_0 = 5$ when $b_{\text{in}} = b_{\text{out}} = 0$ and $a_0 = 5$ when $b_{\text{in}} > 0, b_{\text{out}} > 0$, with the threshold inactivation concentration always set to $a_{\text{th}} = 1$. When $b_{\text{in}} = b_{\text{out}} = 0$ (without-drug-input model), $1 \leq a(t) \leq 5$ throughout Phase I, and we have $a(t)/K_M \leq 0.2$. In the chemostat model ($b_{\text{in}} > 0, b_{\text{out}} > 0$), $a(t)$ does not generally decrease monotonically due to the continuous antimicrobial input. Since the microbial degradation term is non-negative, but its dynamics satisfy $\frac{da}{dt} \leq b_{\text{in}} - b_{\text{out}}a$. The drug concentration therefore remains upper-bounded by $a(t) \leq \max(a_0, R)$, where $R = b_{\text{in}}/b_{\text{out}}$. For the parameters $a_0 = 2$ and $R = 0.9 - 1.25$ used in our examples, this yields $a(t)/K_M \leq 2/25 = 0.08$. From these consideration, we expect that Eqs. (3) and (4), which have a linear a drug-degradation term, are a good representation of the MM kinetics dynamics as $a/K_M$ remains sufficiently small in all the examples considered in this work.

The coarse-grained model Eqs. (3) and (4) are thus expected to provide a faithful description of the MM degradation kinetics with biologically realistic parameters, while substantially simplifying the mathematical analysis. This has enabled to obtain analytical results that cannot be obtained by modelling the antimicrobial concentration directly in terms of the MM kinetics.

In Figs. S2 and S3 we have reported simulation results obtained with the antimicrobial degradation in terms of Eqs. (3) and (4) and those obtained using the Michaelis-Menten nonlinear term given by RHS of (S1), i.e. by replacing $-\alpha N a$ on the RHS of Eqs. (3) and (4) by $-c_{\text{MM}} N a/(a + K_M)$. The stochastic simulations of both model variants with nonlinear Michaelis-Menten are described in Sec. C. The comparisons of reported on Figs. S2 and S3 confirm that the coarse-grained description of the antimicrobial degradation in terms of Eqs. (3) and (4) captures the main features of the MM kinetics in both model variants ($b_{\text{in}} = b_{\text{out}} = 0$ and $b_{\text{in}} > 0, b_{\text{out}} > 0$).

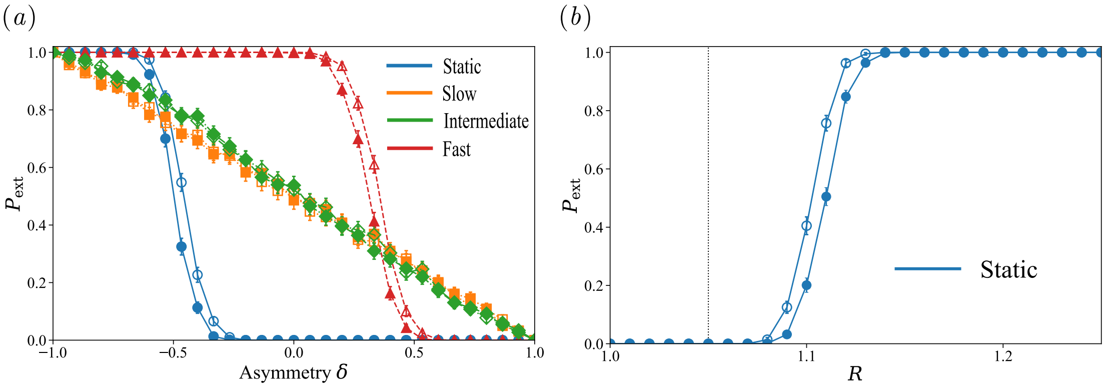


Figure S3: Comparison of extinction probabilities $P_{\text{ext}}$ in the chemostat model ($b_{\text{in}} > 0, b_{\text{out}} > 0$) (empty symbols) and linear degradation according to Eq. (3) (full symbols); see text. (a) $P_{\text{ext}}$ as a function of the switching asymmetry $\delta$ for $K_- = 50$, $K_+ = 400$, $R = 1.05$, $b_{\text{in}} = Rb_{\text{out}} = 0.42$, and different switching rates: $\nu = 100$ (red, triangles), $0.1$ (green, diamonds), $10^{-4}$ (orange, squares). (b) $P_{\text{ext}}$ as a function of the antimicrobial supply-to-removal ratio $R$ for a constant carrying capacity $\bar{K} = N_0 = 225$. Other parameters are: $\alpha = 0.0014$, $a_{\text{th}} = 1$, $a_0 = 2$, $b_{\text{out}} = 0.4$, $K_M = 25$, and $c_{\text{MM}} = \alpha K_M = 0.035$.

For the without-drug-input model, we have computed the extinction probability $P_{\text{ext}}$ as a function of $a_0$ and $N_0$ (that depends linearly on $\delta$; see Eq. (10)) when the carrying capacity $K$ is constant; see Fig. S2(a), and when $K$ fluctuates at different switching rates; see Fig. S2(b,c), finding a similar qualitative behaviour for the coarse-grained and MM dynamics over a broad range of parameter values, with a quantitative agreement that improves as $a_0$ is decreased below the value used for $K_M$. A similar comparison is found in Fig. S3 for the chemostat model, where we have computed $P_{\text{ext}}$ as a function of $\delta$ and $R$. It is worth noting that, the MM dynamics always lead to larger $P_{\text{ext}}$ values when compared to the linear degradation according to Eq. (4). This is because, for $N > 0$, the antibiotic inactivation rate is lower for the MM dynamics ($\alpha Na/(1 + a/K_M) < \alpha Na$).

### C Simulation Methods

The stochastic population dynamics were simulated using a hybrid Gillespie-piecewise-deterministic Markov process (PDMP) algorithm, combining classical stochastic (Gillespie) simulation methods [8–10] with the PDMP framework [11,12].

#### C.1 Gillespie simulations

We describe how the stochastic simulations have been carried out by means of a variant of the Gillespie algorithm for the population dynamics, combined with a suitable implementation of the PDMP encoding the dynamics of the drug concentration, therefore fully capturing the population-environment feedbacks characterising both model variants.

**Without-drug-input model ($b_{\text{in}} = b_{\text{out}} = 0$).** As explained in Sec. 2, the microbial population size $N$ is treated as a discrete stochastic variable (birth-death process), while the antibiotic concentration $a$ evolves deterministically between demographic (birth or death) and environmental (switching of $K$) events and is therefore a PDMP. $\{N(t), a(t), K(t)\}$ is a multivariate Markov process with coupled discrete and continuous components defined by Eqs. (1)-(4). To simulate this coupled process, we use a combined version of Gillespie-PDMP event driven algorithm which combines the stochastic sampling of demographic and environmental events with the deterministic evolution of $a$ between these successive events. Since $N$ remains constant between demographic or environmental events, the antibiotic concentration can be updated exactly over a time interval as $a(t + \Delta t) = a(t) \exp[-\alpha N \Delta t]$, where $\Delta t$ denotes the randomly distributed time interval until the next event.

Like the classical Gillespie algorithm [8], the waiting time to the next demographic event, $t_N$, is taken from an exponential distribution with rate $T_N^+ + T_N^-$, where $T_N^+$ and $T_N^-$ are the population birth and death rates. A uniformly distributed random number $u \in (0,1)$ is generated, and the waiting time is calculated as $t_N = -\log(u)/(T_N^+ + T_N^-)$. A second independent and uniformly distributed random number is used to determine if the demographic event is a birth or death, with respective probabilities $T_N^+/(T_N^+ + T_N^-)$ and $T_N^-/(T_N^+ + T_N^-)$. During Phase I, $T_N^+ = 0$, so only death events are possible. When the population is subject to a time-switching carrying capacity $K$; see Eq. (5), the time to the next environmental switch, $t_K$, is independently sampled from an exponential distribution with rate $\nu_+ = \nu(1-\delta)$ when $K(t) = K_+$ and $\nu_- = \nu(1+\delta)$ when $K(t) = K_-$. Specifically, generating a uniformly distributed random number $u_K \in (0,1)$, the waiting time is calculated as $t_K = -\log(u_K)/\nu_\pm$, when the environmental switch is $K_\pm \to K_\mp$

Sampling demographic and environmental waiting times separately is closely related to the first-reaction formulation of the Gillespie algorithm [13,14]. The former method (used here) is equivalent to the classical Gillespie algorithm [8], but is best-suited to the discrete and continuous nature of the process as it allows us to efficiently track the threshold-crossing time. It can indeed be shown that the minimum of $t_N$ and $t_K$ is exponentially distributed with propensity $T_N^+ + T_N^- + \nu_\pm$, and the probability that a given event occurs first is given by its rate relative to the propensity. This leads to same waiting time and event distributions as in the classical Gillespie algorithm; see below.

The additional characteristic time to consider is $t^*(N,a)$, which denotes the time required for the antimicrobial concentration to reach $a_{\text{th}}$, assuming that the population size remains constant. In Phase I of the without-drug-input model, the threshold-crossing time can be calculated exactly as $t^*(N,a) = \log(a/a_{\text{th}})/(\alpha N)$, using the current population size $N$ and antimicrobial concentration $a$; see Eq. (4).

The next event is determined by comparing these three times described above, so that $\Delta t = \min(t_N, t_K, t^*(N,a))$. If $t_N$ is the smallest, a demographic event occurs, and the population size $N$ is increased or decreased by one according to the birth and death probabilities. If $t_K$ is the smallest, the carrying capacity switches from $K_\pm$ to $K_\mp$. If $t^*(N,a)$ is the smallest, the antimicrobial concentration reaches $a_{\text{th}}$ before another stochastic event occurs, and the birth rate is updated immediately to account for the transition between Phases I and II. In particular growth is activated upon entering Phase II and deactivated upon returning to Phase I, as may occur in the chemostat model. Following a demographic event, the birth and death rates are updated using the new population size, while after an environmental switch, the death rate (depending on $K$) and the environmental switching rate are updated accordingly. Also, after a threshold crossing, the birth rate is updated according to the new phase. The demographic waiting time $t_N$ is resampled and the threshold-crossing time $t^*(N,a)$ is recalculated after each event, whereas the environmental switching time $t_K$ is resampled only after an environmental switch. When the carrying capacity is constant, no environmental switching occurs and $t_K$ is omitted.

**Chemostat model ($b_{\text{in}} > 0, b_{\text{out}} > 0$).** The chemostat model is simulated using the same method described above. Between consecutive events, $N$ remains constant and the antimicrobial dynamics $\frac{\mathrm{d}a}{\mathrm{d}t} = b_{\text{in}} - (b_{\text{out}} + \alpha N)a$ can be integrated exactly. Also, we calculate the time $t^*(N,a)$ at which the antimicrobial concentration would reach $a_{\text{th}}$, assuming that the population remains constant until the next event. Writing $\psi = b_{\text{out}} + \alpha N$ and $a_\infty = b_{\text{in}}/\psi$, the threshold-crossing time is given by $t^*(N,a) = \frac{1}{\psi} \log\left(\frac{a(t)-a_\infty}{a_{\text{th}}-a_\infty}\right)$, provided that a positive threshold-crossing time exists. Otherwise, we set $t^*(N,a) = \infty$. The time increment is determined by $\Delta t = \min(t_N, t_K, t^*(N,a))$, with $t_K$ omitted when $K$ is constant. The antimicrobial concentration is updated exactly according to $a(t + \Delta t) = a_\infty + [a(t) - a_\infty]\, e^{-(b_{\text{out}}+\alpha N)\Delta t}$.

If $t^*(N,a)$ is smaller than the waiting times to the next demographic and environmental events, the system moves to the instant at which the antimicrobial concentration reaches $a_{\text{th}}$. If the concentration crosses the threshold downwards, from Phase I to Phase II, microbial growth begins immediately and the birth rate becomes non-zero. Similarly, if the antimicrobial concentration crosses the threshold upwards, from Phase II to Phase I, microbial growth is stopped again and the birth rate becomes zero. The demographic waiting times are then determined using the updated transition rates. The simulation therefore accounts for threshold crossing that can occur between stochastic events. After each event, the antimicrobial concentration and threshold crossing time are recalculated using the updated population size and transition rates. Hence, a trajectory $a(t)$ that first crosses $a_{\text{th}}$ from above and enters Phase II can re-cross $a_{\rm th}$ from below at a later time leading the population to return to Phase I.

**Environmental switching and initial condition.** Environmental variability of resources is represented by the time-switching carrying capacity $K(t)$ given by Eq. (5). Accordingly, $K(t)$ switches endlessly and randomly between two values, $K_+$ and $K_- < K_+$, corresponding respectively to mild and harsh environmental conditions. As discussed in Sec. 3.2, the initial microbial population size (inoculum) is chosen as the stationary mean carrying capacity (see Eq. (10)),

$$N(0) = \langle K(\delta) \rangle = \frac{1-\delta}{2} K_- + \frac{1+\delta}{2} K_+ = \frac{1}{2}(K_+ + K_-) + \frac{\delta}{2}(K_+ - K_-), \tag{S2}$$

and is therefore a linear function of the switching bias $\delta$. The time-switching carrying capacity $K(t)$ is always at stationarity; see Sec. 2.2. This means that in each simulation, $K(t)$ is initialised according $K(0) = K_\pm$ with probability $(1 \pm \delta)/2$, ensuring that its is average remains $\langle K(\delta) \rangle = [(1-\delta)K_- + (1+\delta)K_+]/2$. For all simulations presented in Figs. 1-6 and Figs.S 1-13, the initial population size is practically set to $N(0) = N_0 = \text{round}(\langle K \rangle)$, i.e. nearing to the closest integer value for $N(0)$, independently of whether $K(0) = K_+$ or $K_-$. The choice $N_0 = \langle K(\delta) \rangle$ implies that for $\delta$ given the population is always subject to the same *average carrying capacity*, regardless of whether $K$ is constant ($K = \bar{K} = \langle K(\delta) \rangle$) or varies according to Eq. (5) with the (average) switching rate $\nu$. By comparing the population dynamics subject to $K = \bar{K} = \langle K \rangle$ and to a time-switching $K$ (at $\delta$ given), this allows us to meaningfully assess the influence of environmental variability on the population extinction/survival properties. It is worth noting that, since $N_0$ and $\delta$ are here related by Eq. (S2) (see also Eq.(10)), $P_{\rm ext}$ as a function of $\delta$ also gives the population extinction probability as a function of $N_0$. However, the choice $N_0 = \langle K(\delta) \rangle$ also implies that here the population extinction probability as a function of $N_0$ cannot be obtained independently of $\delta$, as this would require a different initial condition.

**Extinction statistics, implementation** All simulation results have been obtained by sampling $10^4$ replicas for each parameter set, and each realization has been run for a time not exceeding $t_M$ or $t'_M$, as indicated in the text and explained below.

When $b_{\rm in} = b_{\rm out} = 0$ (without-drug-input model), simulations are run until $N = 0$ or 20 time steps after entering Phase II at time $t^*$, and in any case cannot exceed $t_M$. In this case, when $N = 0$ at $t = t_{\rm ext}$, the antimicrobial concentration remains constant at $a(t > t_{\rm ext}) = a(t_{\rm ext})$, see Fig. 1(c). In all our examples, the simulations for the without-drug-input model were completed before $t = t_M$. The purpose of the 20 steps following $a(t)$ crossing the inactivation threshold $a_{\rm th}$ is to potentially allow $N$-trajectories of small populations (with small values of $N$) to possibly become extinct early in Phase II, before the population approaches the carrying capacity. In all our simulation runs, we never observed extinction early in Phase II.

For the chemostat model, simulations have been run until either extinction with $N = 0$ (again, this is done so because at that point, the microbial population has no way to recover) or until a maximum time of $t_M = 2500$ or $t'_M = 10t_M$ as indicated in the text. As discussed in Sec. 4.2 and 5, in the chemostat model, population extinction can result from a return to Phase I from Phase II, generally triggered by the combined effect of environmental switching and demographic fluctuations.

The histograms of Sec. G have been obtained after a time of order $t'_M$.

**Stochastic simulations with MM kinetics.** For the comparison of the models with linear drug dynamics defined by Eqs. (3) and (4) with a formulation where the drug degradation follows the Michaelis-Menten (MM) nonlinear kinetics of Sec. B (see Eq. (S1)), we use the same event-driven stochastic simulation method described above, replacing the linear degradation term $-\alpha N a$ with $-c_{\rm MM} N a/(a + K_M)$ where $c_{\rm MM}$ and $K_M$ have been defined in Sec. B. Between consecutive stochastic events, the population size $N$ remains constant. While the linear antimicrobial equations (3) and (4) have explicit and exact solutions that we have used for updating $a(t)$, their counterparts with MM drug-degradation term require the numerical time integration to determine the antimicrobial concentration at each event, which results in a code whose implementation is more computationally demanding and can introduce numerical approximation errors. In stochastic simulations with MM kinetics, the numerically computed threshold-crossing times are compared with the demographic and environmental switching times to determine the next event, as in the linear model with Eqs. (3) and (4). This includes the possible repeated threshold crossings in the chemostat model. Further implementation details of the simulations with MM kietics can be found in the accompanying codes [15].

#### C.2 Computation of the conditional mean extinction time.

Since not all stochastic realizations become extinct, we compute the mean extinction time conditioned on extinction in Phase I (METI) up to a time $t_M$; see Sec. E. We have run $10^4$ independent realizations for up to $t_M = 2500$ each. $M_{\text{ext}}$ of these reach $N = 0$, with corresponding (finite) extinction times $t_{\text{ext}}^{(1)}, \ldots, t_{\text{ext}}^{(M_{\text{ext}})}$. The conditional mean extinction time is thus computed as

$$T_{\text{ext}} \simeq \frac{1}{M_{\text{ext}}} \sum_{i=1}^{M_{\text{ext}}} t_{\text{ext}}^{(i)}. \tag{S3}$$

When $b_{\text{in}} = b_{\text{out}} = 0$ (without-drug-input model), we have verified that all extinction events up to $t_M$ occur in Phase I (see Secs. 5 and E). To check for possible extinctions that could happen early in Phase II, we continued each realization that entered Phase II to run for 20 additional demographic events, during which extinction was never observed.

When $b_{\text{in}} > 0, b_{\text{out}} > 0$ (chemostat model), the continuous antimicrobial supply implies that $a(t)$ is not restricted to a single downwards crossing of $a_{\text{th}}$. Depending on the fluctuating population size, $a(t)$ may cross the threshold from above and below, and the microbial growth can be repeatedly activated and suppressed during a single stochastic realization; see Secs 4.2 and H. The stochastic simulations follow each realization through all such threshold crossings until either $N = 0$ or the maximum observation time $t_M$ is reached. No post-threshold crossing 20 time-steps procedure is applied when $b_{\text{in}} > 0, b_{\text{out}} > 0$, and all extinction have been been observed in Phase I. In the chemostat model, $a(t)$ may first cross the inactivation threshold $a_{\text{th}}$ from above, with the microbial population undergoing microbial growth (Phase II), $a$ may then re-cross the threshold from below, and eventually the population becomes extinct. We therefore compute the chemostat mean extinction time $T_{\text{ext},I}$ according to Eq. (S3), using the full trajectory of $N(t)$ across both phases up to its extinction in Phase I within $t \leq t_M$. All extinction events for the chemostat model have been observed in Phase I after at most one re-crossing and return from Phase II.

#### C.3 Confidence interval for the stochastic simulations

The extinction probabilities in this work are estimated from multiple stochastic realisations. For a fixed set of parameters, each realisation has two possible outcomes, either the population becomes extinct or it survives. If $n_{\text{ext}}$ denotes the number of realisations resulting in extinction out of a total of $n_{sim}$ realisations, the extinction probability is:

$$P_{\text{ext}} = \frac{n_{\text{ext}}}{n_{sim}}. \tag{S4}$$

Since we have a finite number of realisations, $P_{\text{ext}}$ will have uncertainty. Since extinction is a binary outcome, $n_{\text{ext}}$ follows a binomial distribution for a fixed extinction probability. The uncertainty in the estimated extinction probability can be characterised by the standard deviation of the extinction probability, given by

$$\sigma_{P_{\text{ext}}} = \sqrt{\frac{P_{\text{ext}} \left(1 - P_{\text{ext}}\right)}{n_{sim}}}. \tag{S5}$$

The error bars shown for the simulated extinction probabilities correspond to 95% Wald confidence intervals, obtained using the normal approximation to the binomial distribution,

$$P_{\text{ext}} \pm 1.96 \sqrt{\frac{P_{\text{ext}} \left(1 - P_{\text{ext}}\right)}{n_{sim}}}. \tag{S6}$$

The factor 1.96 gives the conventional 95% confidence level under the normal approximation. The confidence interval quantifies the uncertainty in estimating the extinction probability from a finite number of stochastic realisations. Its width decreases as the number of independent realisations $n_{sim}$ is increased.

For the mean extinction time, the uncertainty is calculated differently because the extinction time is a continuous random variable and not a binary outcome. In this work, we consider the conditional mean extinction time, for which only realisations that go extinct are included. If $T_i$ is the extinction time of the $i$th extinct realisation and $n_{\text{ext}}$ realisations undergo extinction, the conditional mean extinction time is estimated as

$$T_{\text{ext}} = \frac{1}{n_{\text{ext}}} \sum_{i=1}^{n_{\text{ext}}} T_i. \tag{S7}$$

Let $s_T$ denote the sample standard deviation of these extinction times. The standard error of the conditional mean is then

$$\sigma_{T_{\text{ext}}} = \frac{s_T}{\sqrt{n_{\text{ext}}}}, \tag{S8}$$

and the corresponding 95% confidence interval is estimated using the normal approximation as

$$T_{\text{ext}} \pm 1.96 \frac{s_T}{\sqrt{n_{\text{ext}}}}. \tag{S9}$$

Thus $n_{\text{ext}}$, rather than the total number of simulated realisations $n_{sim}$, determines the standard error of the conditional mean extinction time.

**Equivalence with the classical Gillespie algorithm.** The algorithm used here for the stochastic simulations of the model, with birth-death dynamics for the population, and Eqs. (3) and (4) for the drug concentration, is equivalent to the classical Gillespie algorithm [8,9].

This can be shown by noting that the waiting time to the next stochastic event in the simulation algorithm used here is $\min(t_N, t_K)$, where $t_N$ and $t_K$ are independently sampled exponential waiting times with rates $T_N^+ + T_N^-$ and $\nu_\pm$, respectively. Since these times are independent, we can write $\mathbb{P}[\min(t_N, t_K) > t] = \mathbb{P}(t_N > t, t_K > t) = \mathbb{P}(t_N > t)\mathbb{P}(t_K > t) = \exp[-(T_N^+ + T_N^- + \nu_\pm)t]$, where the second equality follows from the independence and the last from exponential distributions $t_N$ and $t_K$. The minimum of $t_N$ and $t_K$ is therefore exponentially distributed with rate $T_N^+ + T_N^- + \nu_\pm$, and the probabilities that the next event is a birth, death, or environmental switch are $T_N^+/(T_N^+ + T_N^- + \nu_\pm)$, $T_N^-/(T_N^+ + T_N^- + \nu_\pm)$, and $\nu_\pm/(T_N^+ + T_N^- + \nu_\pm)$, respectively. This is exactly similar to how the classical Gillespie algorithm works [8], the waiting time distributions and the probability of event selections are the same as that of the classical Gillespie algorithm, which establishes the equivalence and justifies referring to the outcome of our stochastic algorithm as being “Gillespie simulations”.

### D Analytical approaches to the extinction probability

This section is dedicated to the analytical approaches to the probability of population extinction in Phase I, under constant and time-switching carrying capacities, in both variants of the model introduced in Sec. 2.

#### D.1 Extinction probability in the without-drug-input model subject to a constant carrying capacity

The mean-field analysis of the without-drug-input model subject to a constant carrying capacity $K = \bar{K}$ performed in Sec. 3.1 is valid in the limit of large populations, when $N(t) \gg 1$. In the realm of the mean-field theory (Sec. 3.1), the dynamics are deterministic and the microbial community never goes extinct: The drug concentration eventually decreases below its threshold, and microbes can then replicate (even if $0 < N \ll 1$), and the population unavoidably reaches Phase II where it recovers and quickly approaches the carrying capacity (see Secs. 5 and G). However, demographic fluctuations (DFs) arising from random death events in Phase I are crucial when the decreasing population is prone to be driven to extinction. This occurs when the microbial population reaches the absorbing state $N = 0$ in Phase I, after a time $t_{\text{ext}}$ and before the antimicrobial drug concentration reaches its inactivation threshold $a(t^*) = a_{\text{th}}$, i.e. for $t_{\text{ext}} < t^*$.

While the drug is active ($a \geq a_{\text{th}}$) microbes cannot divide (no birth events), but die at a state-dependent death rate $T_N^- = N^2/\bar{K}$; see Eq. (2). In Phase I, the population thus evolves according to a pure death process of state space $\{N_0, N_0 - 1, \ldots, 1, 0\}$. If cells inactivate the drug before reaching extinction ($a < a_{\text{th}}$ and $N > 0$), the population reaches Phase II where it grows at a rate $T_N^+ = N$; see Sec. 5. Here, we compute the population extinction probability in Phase I, $P_{\text{ext}}^I$, by assuming that the population can only die out in Phase I. We thus posit that the community survives if and only if it eventually inactivates the drug by setting its concentration below the threshold ($a < a_{\text{th}}$) in a finite time. As discussed in Sec. 5, once in Phase II, the population is unlikely to go extinct in an observable time when $\bar{K} \gg 1$. In this case, $P_{\text{ext}}^I$ is an excellent approximation of the overall extinction probability $P_{\text{ext}}$, with $P_{\text{ext}}^I \approx P_{\text{ext}}$. Similarly, the population survival probability, $P_{\text{surv}}$, is here given by the probability that it survives Phase I, i.e. $P_{\text{surv}} \equiv 1 - P_{\text{ext}} \approx 1 - P_{\text{ext}}^I$.

We compute $P_{\text{ext}}^I$ by writing the formal solution of Eq. (4), $\frac{1}{\alpha} \ln\left(a_0/a(t)\right) = \int_0^t N(s)ds$, so that

$$\lim_{t \to t_{\text{ext}}} \left[ \frac{1}{\alpha} \ln\left( \frac{a_0}{a(t)} \right) \right] = N_0 \cdot W_{N_0} + (N_0 - 1) \cdot W_{N_0-1} + ... + 1 \cdot W_1 = \sum_{n=1}^{N_0} n \cdot W_n, \tag{S10}$$

where $t_{\text{ext}}$ is the population extinction time ($N(t_{\text{ext}}) = 0$) and the integral is interpreted as a sum over the population size in state $n$ multiplied by the waiting time $W_n$ between the transition from state $n$ to $n - 1$. In fact, at $N = n \geq 1$ fixed, the death transition

$$n \longrightarrow n - 1 \qquad \text{occurs at a rate} \qquad \mu_n = \frac{n^2}{\bar{K}}. \tag{S11}$$

$W_n$ is thus the exponentially distributed waiting time to reach $n - 1$ from a death occurring while $N = n$, and its probability density is $f_{W_n}$ [10], where

$$W_n \sim \text{Exp}(\mu_n), \qquad f_{W_n}(t) = \mu_n e^{-\mu_n t}, \qquad t \geq 0. \tag{S12}$$

The summands on the right hand side (RHS) of Eq. (S10) of the form $n \cdot W_n$ are also exponential random variables, and their rate is $\lambda_n = T_n^-/n = n/\bar{K}$, i.e. $n \cdot W_n \sim \text{Exp}(\mu_n/n) = \text{Exp}(n/\bar{K})$. The sum $S_n = W_1 + 2 \cdot W_2 + \cdots + n \cdot W_n$ of independent exponential random variables with different rates thus follows a hypoexponential (also known as a generalized Erlang) distribution. The sum on the RHS of Eq. (S10) is therefore $S_{N_0}$, and its cumulative distribution function is

$$\mathbb{P}(S_{N_0} \leq s) = \sum_{n=1}^{N_0} \prod_{m=1, m \neq n}^{N_0} \frac{\left(1 - e^{-s\lambda_n}\right) \lambda_m}{\lambda_m - \lambda_n} = \sum_{n=1}^{N_0} \frac{\left(1 - e^{-sn/\bar{K}}\right) N_0!/n}{(N_0 - n)!(-1)^{n-1}\,(n-1)!} = 1 - \sum_{n=1}^{N_0} (-1)^{n-1} e^{-sn/\bar{K}} \binom{N_0}{n},$$

where, in the last step, we have used the identity $\sum_{n=1}^{N_0} (-1)^{n-1} \binom{N_0}{n} = 1$ for integer $N_0$ and $n$. This expression can simplify further using the binomial formula, yielding

$$\mathbb{P}(S_{N_0} \leq s) = \left(1 - e^{-s/\bar{K}}\right)^{N_0}$$

The probability that microbes cannot inactivate the antimicrobial drug and thus die in Phase I is given by the probability that $a \geq a_{\text{th}}$ (drug concentration stays above or at the threshold) after the last death event at $t = t_{\text{ext}}$, and thus $S_{N_0} = \frac{1}{\alpha} \ln\left(a_0/a(t_{\text{ext}})\right) \leq \frac{1}{\alpha} \ln\left(a_0/a_{\text{th}}\right)$. The extinction probability in Phase I is therefore given by $P_{\text{ext}}^I = \mathbb{P}\left(S_{N_0} \leq \frac{1}{\alpha} \ln\left(a_0/a_{\text{th}}\right)\right)$, yielding

$$P_{\text{ext}}^I = P_{\text{ext}}(a_0, N_0, \bar{K}) = (1 - r(a_0, \bar{K}))^{N_0}, \tag{S13}$$

with

$$r(a_0, \bar{K}) \equiv \left( \frac{a_{\text{th}}}{a_0} \right)^{1/(\alpha \bar{K})}. \tag{S14}$$

Equation (S13) coincides with the expression of $P_{\text{ext}}(a_0, N_0, \bar{K})$ given by Eq. (9) in the main text. From Eqs. (S13) and (S14) or, equivalently, Eq. (9), we can readily obtain an approximation of the extinction probability under a fast- and slow-switching carrying capacity:

- When $\nu \gg 1$, we have $K(t) \approx \mathcal{K}$, given by Eq. (6), and, from Eq. (9), the extinction probability can be approximated by

  $$P_{\text{ext}}(a_0, N_0, \nu \gg 1) \approx P_{\text{ext}}^{(\infty)} \equiv \left[1 - r(a_0, \mathcal{K})\right]^{N_0}, \tag{S15}$$

  where we have replaced $\bar{K}$ by $\mathcal{K}$ in Eq. (S14) for the expression of $r$.

- Under slow switching, extinction in Phase I occurs, on average, after a time $t \lesssim \langle K \rangle$; see Sec. E. Hence, when $\nu \ll 1/\langle K \rangle$, it is likely that no switches have occurred in Phase I and we can thus assume $K \approx K_{\pm}$ with probability $\frac{1\pm\delta}{2}$; see Eq. (6). Using Eq. (9) with $r(a_0, K_{\pm})$, we obtain the following approximation for $P_{\text{ext}}$ under slow-switching $K$:

$$P_{\text{ext}}(a_0, N_0, \nu \ll 1/\langle K \rangle) \approx P_{\text{ext}}^{(0)} \equiv \frac{1-\delta}{2} \left[1 - r(a_0, K_-)\right]^{N_0} + \frac{1+\delta}{2} \left[1 - r(a_0, K_+)\right]^{N_0}. \tag{S16}$$

For better numerical performance, it is convenient to rewrite Eq. (S13) by grouping consecutive terms of opposite sign before applying the binomial formula, yielding

$$P_{\text{ext}}(a_0, N_0, \bar{K}) = 1 - \sum_{n=1}^{\lfloor N_0/2 \rfloor} [r(a_0, \bar{K})]^{2n-1} \binom{N_0}{2n} \left( \frac{2n}{N_0 + 1 - 2n} - r(a_0, \bar{K}) \right) + \sum_{m=\lfloor N_0/2 \rfloor + 1}^{\lfloor (N_0+1)/2 \rfloor} [r(a_0, \bar{K})]^{N_0}, \tag{S17}$$

where the last sum only contributes for odd values of $N_0$ and vanishes for even values. The expressions (S15) and (S16) have been computed similarly, and these have been used for he analytical predictions shown in Figs. 2 and 3.

#### D.2 Approximation of the extinction probability in the without-drug-input model under intermediate switching

The goal of this section is to derive an analytical approximation for extinction probability $P_{\text{ext}}^{(\text{int})}$ in the without-drug-input model ($b_{\text{in}} = b_{\text{out}} = 0$) under intermediate switching ($\nu \sim 1$) of the carrying capacity $K$ given by Eq. (5). As discussed in Secs. 2.2 and D.1, the dynamics subject to very slow ($\nu \ll 1$) and very fast ($\nu \gg 1$) switching $K$ can effectively be mapped onto equivalent dynamics for suitable constant values of $K$; see Eq. (6). Therefore, the extinction probability in the slow and fast switching regimes follows, respectively, Eqs. (S15) and (S16); where $N_0 = N_0^{\pm}$ is the initial number of cells when the initial carrying capacity is $K_{\pm}$. We remember that $\mathcal{K}$ is the effective carrying capacity in the fast-switching regime, see Eq. (6); and that in all the simulations we set the initial population size $N_0 = \langle K \rangle$, see Eq. (10). This amounts to setting $N_0 = N_0^+ = N^- = \langle K \rangle$ in the formula of this section, but we prefer to retain the general notation for the derivation of $P_{\text{ext}}^{(\text{int})}$.

There are no linear combination of constant carrying capacities that can capture the effective dynamics of the intermediate switching regime. However, the dynamics can be approximated as described below. First, we split the dynamics in two possible cases: case A, the environment does not switch before drug inactivation $a \leq a_{\text{th}}$; case B, the environment switches before that. In case A, the carrying capacity previous to drug inactivation is effectively constant at $K_{\pm}$ (slow-switching dynamics subject to $K = K_{\pm}$ with probability $(1 \pm \delta)/2$); see Sec. E and Eq. (6). In case B, we assume that the dynamics after the first switch and before drug inactivation is subject to the effective carrying capacity of the fast-switching limit. Therefore, the carrying capacity in case B takes the effective value $K_{\pm}$ before the first switch and $\mathcal{K}$ after that switch. Note that we focus on the dynamics before drug inactivation (Phase I) in both cases, A and B, and thus assume that there is no population growth (restored only after drug inactivation, in Phase II). Hence, in this section we rely on the PDMP approximation; see Sec. G, to estimate the extinction probability (before drug inactivation) in each of the previous cases, as well as the probability with which they occur.

To this end, we define $t_{\pm}^{\text{s}}$ as the time to the first environmental switch (the sub-index ‘$\pm$’ indicates an initial carrying capacity $K(t = 0) = K_{\pm}$ (and initial population $N(t = 0) = N_0^{\pm}$). The number of cells at this time is $N_{\text{s}}^{\pm} = N_0^{\pm} \left(1 + \frac{N_0^{\pm}}{K_{\pm}} t_{\pm}^{\text{s}}\right)^{-1}$, and the drug concentration is $a_{\text{s}}^{\pm} = a_0 \left(1 + \frac{N_0^{\pm}}{K_{\pm}} t_{\pm}^{\text{s}}\right)^{-\alpha K_{\pm}}$; see Eq. (8).Note that case A occurs if $a_{\text{s}}^{\pm} \leq a_{\text{th}}$ and case B takes place otherwise.

We now derive the number of cells at the time of drug inactivation (i.e., $N_{\text{th}}$ when $a = a_{\text{th}}$). For clarity, we first focus on case B. As discussed above, we assume that the dynamics are in the fast-switching regime after the first switch. Therefore, for this second stage (after the first switch) we take the constant carrying capacity $K(t > t_{\pm}^{\text{s}}) = \mathcal{K}$, the initial population $N_0 = N_{\text{s}}^{\pm}$ and the initial drug concentration $a_0 = a_{\text{s}}^{\pm}$. Combining the two expressions in Eq. (8) as $\frac{N(t)}{N_0} = \left(\frac{a(t)}{a_0}\right)^{\frac{1}{\alpha \bar{K}}}$, and substituting the values for the second stage, we obtain the number of cells at drug inactivation depending on the switching time: $N_{\text{th}}^{\pm}(t_{\pm}^{\text{s}}) = N_s^{\pm} \left(\frac{a_s^{\pm}}{a_0}\right)^{-\frac{1}{\alpha \mathcal{K}}} \left(\frac{a_{\text{th}}}{a_0}\right)^{\frac{1}{\alpha \mathcal{K}}} = N_0^{\pm} \left(\frac{a_{\text{th}}}{a_0}\right)^{\frac{1}{\alpha \mathcal{K}}} \left(1 + \frac{N_0^{\pm}}{K_{\pm}} t_{\pm}^{\text{s}}\right)^{\frac{K_{\pm} - \mathcal{K}}{\mathcal{K}}}$. This expression is only valid for case B, where $0 \leq t^{\mathrm{s}}_{\pm} \leq t^{*}_{\pm} = \frac{K_{\pm}}{N_0^{\pm}} \left[ \left( \frac{a_0}{a_{\mathrm{th}}} \right)^{\frac{1}{\alpha K_{\pm}}} - 1 \right]$, with $t^{*}_{\pm}$ the time to reach drug inactivation in the mean-field approximation under a constant environment of carrying capacity $K_{\pm}$ if there were no environmental switches; see Eq. (8). Conversely, the number of cells at drug inactivation for case A (without environmental switches) is $N^{\pm}_{\mathrm{th}}(t^{\mathrm{s}}_{\pm} > t^{*}_{\pm}) = N_0^{\pm} \left( \frac{a_{\mathrm{th}}}{a_0} \right)^{\frac{1}{\alpha K_{\pm}}}$. Crucially, $N^{\pm}_{\mathrm{th}}$ is the lowest number of cells in Phase I. To simply account for demographic fluctuations (beyond the PDMP approximation), the actual minimum number of cells can be qualitatively approximated by a Poisson random variable with mean $N^{\pm}_{\mathrm{th}}$. Therefore, the actual probability that the population reaches extinction (when the mean field predicts a minimum of $N^{\pm}_{\mathrm{th}}(t^{\mathrm{s}}_{\pm})$ cells) can be approximated by the probability that the previous Poisson random variable is zero, i.e., $P_{\mathrm{ext}}(t^{\mathrm{s}}_{\pm}) \simeq e^{-N^{\pm}_{\mathrm{th}}(t^{\mathrm{s}}_{\pm})}$.

The last step left to obtain the extinction probability in the intermediate environment is to factor in the stochasticity in the first switching time $t^{\mathrm{s}}_{\pm}$ (environmental fluctuations). To do so, we have to average the previous extinction probability $\mathbb{P}\left(\text{extinction}|N^{\pm}_{\mathrm{th}}\right) \simeq e^{-N^{\pm}_{\mathrm{th}}(t^{\mathrm{s}}_{\pm})}$ over the probability density function of $t^{\mathrm{s}}_{\pm}$, $\rho(t^{\mathrm{s}}_{\pm})$. Since the environmental switches follow a dichotomous (telegraph) process, the switching time is an exponential random variable of density $\rho(t^{\mathrm{s}}_{\pm}) = \nu_{\pm} e^{-\nu_{\pm} t^{\mathrm{s}}_{\pm}}$, where $\nu_{\pm} = (1 \mp \delta)\nu$; see Secs. 2.2, Secs. D.1 and G. Also note that any first-switching time longer than the time to drug inactivation $t^{\mathrm{s}}_{\pm} > t^{*}_{\pm}$ (case A), which occurs with probability $\mathbb{P}(t^{\mathrm{s}}_{\pm} > t^{*}_{\pm}) = e^{-(1 \mp \delta)\nu t^{*}_{\pm}}$, gives a constant contribution $e^{-N^{\pm}_{\mathrm{th}}(t^{*}_{\pm})}$ to the extinction probability .

Hence, the extinction probability (conditioned on the starting environment $K(t=0) = K_{\pm}$) yields

$$\mathbb{P}\left(\text{extinction}|K(t=0) = K_{\pm}\right) = \int_0^{t^{*}_{\pm}} \rho(t^{\mathrm{s}}_{\pm}) e^{-N^{\pm}_{\mathrm{th}}(t^{\mathrm{s}}_{\pm})} dt^{\mathrm{s}}_{\pm} + P(t^{\mathrm{s}}_{\pm} > t^{*}_{\pm}) \cdot e^{-N^{\pm}_{\mathrm{th}}(t^{*}_{\pm})}, \tag{S18}$$

where the first and second summands on the right-hand side correspond to case B and A, respectively. $t^{*}_{\pm} = \frac{K_{\pm}}{N_0^{\pm}} \left[ \left( \frac{a_0}{a_{\mathrm{th}}} \right)^{\frac{1}{\alpha K_{\pm}}} - 1 \right]$ is the (mean-field) time to drug inactivation under no switches; $\rho(t^{\mathrm{s}}_{\pm}) = (1 \mp \delta)\nu e^{-(1 \mp \delta)\nu t^{\mathrm{s}}_{\pm}}$ is the probability density of the time of the first environmental switch; $N^{\pm}_{\mathrm{th}}(t^{\mathrm{s}}_{\pm}) = N_0^{\pm} \left( \frac{a_{\mathrm{th}}}{a_0} \right)^{\frac{1}{\alpha \mathcal{K}}} \left( 1 + \frac{N_0^{\pm}}{K_{\pm}} t^{\mathrm{s}}_{\pm} \right)^{\frac{K_{\pm} - \mathcal{K}}{\mathcal{K}}}$ is the number of cells at drug inactivation if there has been a first environmental switch before; $\mathbb{P}(t^{\mathrm{s}}_{\pm} > t^{*}_{\pm}) = e^{-(1 \mp \delta)\nu \frac{K_{\pm}}{N_0^{\pm}} \left[ \left( \frac{a_0}{a_{\mathrm{th}}} \right)^{\frac{1}{\alpha K_{\pm}}} - 1 \right]}$ is the probability that there is no switch before drug inactivation (case A); and $N^{\pm}_{\mathrm{th}}(t^{*}_{\pm}) = N_0^{\pm} \left( \frac{a_{\mathrm{th}}}{a_0} \right)^{\frac{1}{\alpha K_{\pm}}}$ is the number of cells at drug inactivation if there has been no switch before. The given parameters are the environmental switching bias $\delta$ , the (average) environmental switching rate $\nu$, the initial carrying capacity and number of cells $K_{\pm}$ and $N_0^{\pm}$, the initial drug concentration $a_0$ and its inactivation threshold $a_{\mathrm{th}}$, the drug degradation parameter $\alpha$, and the effective (fast-switching) carrying capacity $\mathcal{K}$ given by Eq. (6). The integration variable is $t^{\mathrm{s}}_{\pm}$, the time of the first environmental switch.

The integration in Eq. (S18) has to be computed numerically. For numerical robustness, we use the change of variable $u = (1 \mp \delta)\nu t^{\mathrm{s}}_{\pm}$, replace the upper limit of the integral by $\min((1 \mp \delta)\nu t^{*}_{\pm}, 14)$, and evaluate the integral by the midpoint quadrature rule. The modified upper limit (bounded by 14) truncates the long tail of $\rho(t^{\mathrm{s}}_{\pm})$ and ensures that most evaluation midpoints fall within its main probability mass (the cumulative probability of the truncated tail does not exceed $10^{-6}$ when the upper bound is 14).

Finally, taking into account the probability to start in each of the two environments $\mathbb{P}\left(K(t=0) = K_{\pm}\right) = (1 \pm \delta)/2$; see Secs. 2.2 and G, the extinction probability in the intermediate switching environment is approximated by:

$$P^{(\mathrm{int})}_{\mathrm{ext}} \approx \frac{1 - \delta}{2} \mathbb{P}\left(\text{extinction}|K(t=0) = K_{-}\right) + \frac{1 + \delta}{2} \mathbb{P}\left(\text{extinction}|K(t=0) = K_{+}\right), \tag{S19}$$

where $\mathbb{P}\left(\text{extinction}|K(t=0) = K_{\pm}\right)$ is taken from Eq. (S18).

The predictions of Eq. (S19) are shown in Figs. 3 and 4 where they are found to be in good quantitative agreement with simulation results.

##### D.3 First-step approach to the extinction probability in the chemostat model

In this section, we devise a first-step approach to obtain the extinction probability in Phase I of the chemostat model, when the population is subject to a constant carrying capacity $K = \bar{K}$. The microbial population of size $N(t)$ thus changes according to the birth-death reactions (1), with the birth and death transition rates $T_N^+ = N\Theta(a_{\text{th}} - a)$ and $T_N^- = N^2/\bar{K}$, where the concentration of antimicrobial, $a(t)$, satisfies Eq. (3), and $a_{\text{th}}$ is the drug-inactivation threshold (see Sec. 2).

To determine the population extinction probability $\widetilde{P}_{\text{ext}}^I$, we assume that extinction occurs while the population always remains in Phase I, where $a \geq a_{\text{th}}$ and $N$ can only decrease ($T_N^- > 0, T_N^+ = 0$). As discussed in Sections 4.2 and 5, we therefore ignore extinction events that occur in Phase II (after an unobservable long time) and also extinction occurring in Phase I after the drug concentration $a$ having crossed the threshold $a_{\text{th}}$ twice or more.

Focusing on Phase I, where $a \geq a_{\text{th}}$ and $N$ undergoes a pure-death process, when the population is $N = n \geq 1$, the only possible transition is given by the death event (S11) occurring from state $n$ at rate $\mu_n(\bar{K}) = n^2/\bar{K}$. The waiting time for this death event is the exponential random variable $W_n \sim \text{Exp}(\mu_{\text{n}}(\bar{\text{K}}))$ whose probability density $f_{W_n}(t)$ is given by Eq. (S12). Before a death event, the population remains constant in the state $N = n$. With the notations $\psi_n \equiv b_{\text{out}} + \alpha n$ and $a_\infty(n) \equiv b_{\text{in}}/\psi_n$, the antimicrobial equation (3) becomes $\dot{a} = -\psi_n a + b_{\text{in}}$, and its solution, starting from $a_0 = a \geq a_{\text{th}}$, is

$$\Phi_n(a, t) = a_\infty(n) + [a - a_\infty(n)] \, e^{-\psi_n t}, \tag{S20}$$

with $\Phi_n(a, 0) = a$. Here, $a$ denotes the antimicrobial concentration at the beginning of each recursion step, rather than the initial concentration $a_0$ of the entire realisation, and $t$ denotes the time elapsed since the beginning of the step. $\Phi_n(a, t)$ is therefore the antibiotic concentration after a time $t$ while the population remains constant at $N = n$. Hence, while the population is in state $n$, the concentration of drug relaxes exponentially towards $a_\infty(n)$. Assuming $a \geq a_{\text{th}}$ (Phase I), if $a_\infty(n) < a_{\text{th}}$, the deterministic antimicrobial trajectory reaches $a_{\text{th}}$ in a finite time obtained by solving $\Phi_n(a, t) = a_{\text{th}}$, yielding $t^*(n, a) = \frac{1}{\psi_n} \ln\left(\frac{a - a_\infty(n)}{a_{\text{th}} - a_\infty(n)}\right)$. If instead $a_\infty(n) \geq a_{\text{th}}$, the antimicrobial concentration cannot reach the threshold in finite time while $N = n$. When $a_\infty(n) \geq a_{\text{th}}$, the drug concentration never crosses $a_{\text{th}}$ in a finite time, and it is convenient to define

$$t^*(n, a) \equiv \begin{cases} \dfrac{1}{\psi_n} \ln\left(\dfrac{a - a_\infty(n)}{a_{\text{th}} - a_\infty(n)}\right), & a_\infty(n) < a_{\text{th}} < a, \\ +\infty, & a_\infty(n) \geq a_{\text{th}}, \end{cases} \tag{S21}$$

as the time at which $a(t)$ would *first* reach $a_{\text{th}}$ in the absence of demographic event occurred while the population is at $N = n$. In the main text, $t^*(n, a)$ and $a_\infty(n)$ are rewritten in terms of $R = b_{\text{in}}/b_{\text{out}}$.

We now introduce $q_n(a)$ as the population extinction probability during Phase I, starting from state $(N = n, a)$ without $a$ ever crossing $a_{\text{th}}$ (Sec. 4.2). This probability is defined as

$$q_n(a, \bar{K}) = \mathbb{P}\left(N(t) = 0 \text{ while } a(t) \geq a_{\text{th}} \mid N(0) = n, \; a_0 = a \geq a_{\text{th}}\right).$$

Thus, $q_n(a, \bar{K})$ is the probability of extinction during the growth-inhibited Phase I, starting from state $(n, a)$. A recursion equation for $q_n(a, \bar{K})$ is subject to the boundary conditions $q_0(a, \bar{K}) = 1$ for all $a$ ($N = 0$ is the absorbing extinction state), and $q_n(a, \bar{K}) = 0$, when $n \geq 1, \; a \leq a_{\text{th}}$. The latter means that the population is considered to survive Phase I (and reach Phase II), if there is a non-vanishing population when $a$ has been set below the threshold $a_{\text{th}}$.

Since $\{N(t), a(t)\}$ is a Markov process, once death occurs from state $(n, a)$ to $(n - 1, \Phi_n(a, t))$, the next transitions depends only on $(n - 1, \Phi_n(a, t))$, not on how that state was reached. This allows us to obtain a first-step recursion relation for $q_n(a, \bar{K})$ in terms of $q_{n-1}(\Phi_n(a, t), \bar{K})$. To derive the recursion relation for $q_n(a, \bar{K})$, we proceed as follows:

- We start from a state $(N(t), a(t)) = (n, a)$ with $n \geq 1$ and $a \geq a_{\text{th}}$. Population extinction occurring before $a$ reaches $a_{\text{th}}$ requires the next death to occur before the deterministic trajectory $a(t)$ reaches the threshold. This yields the condition $W_n < t^*(n, a)$ for the timing of this death event.
- When the next death occurs at $t = W_n$, the population size changes from $n$ to $n - 1$, while the new drug concentration at $t = W_n$ is $\Phi_n(a, t)$.

- The Markov property implies that the probability of subsequent extinction before threshold crossing is $q_{n-1}\left(\Phi_n(a,t),\bar{K}\right)$.

We therefore obtain the following first-step recursion relation:

$$
\begin{aligned}
q_n(a,\bar{K}) &= \mathbb{P}\left(q_{n-1}(\Phi_n(a,W_n))\,\middle|\,W_n < t^*(n,a)\right) = \mathbb{E}\left[\mathbf{1}_{\{W_n\leq t^*(n,a)\}}q_{n-1}\left(\Phi_n(a,W_n),\bar{K}\right)\right] \\
&= \int_0^\infty \mu_n(\bar{K})e^{-\mu_n(\bar{K})t}\mathbf{1}_{\{W_n\leq t^*(n,a)\}}q_{n-1}\left(\Phi_n(a,t),\bar{K}\right)\,dt = \int_0^{t^*(n,a)} \mu_n(\bar{K})e^{-\mu_n(\bar{K})t}q_{n-1}\left(\Phi_n(a,t),\bar{K}\right)\,dt,
\end{aligned}
\tag{S22}
$$

where $\mathbf{1}_{\{\cdot\}}$ is the indicator function and in the first line we have used the law of total probability (tower property). In the last line the integration of $q_{n-1,\bar{K}}(\Phi_n(a,W_n))$ over the waiting time probability density function $f_{W_n}$ (see Eq. (S12)) is restricted to $[0,t^*(n,a)]$ by the indicator function. This backward recursion needs to be solved subject to the boundary conditions $q_0(a,\bar{K})=1$ for all $a\geq 0$ and $q_n(a,\bar{K})=0$, for $n\geq 1$, $a<a_{\text{th}}$. We notice that when $a_\infty(n)\geq a_{\text{th}}$, with the convention $t^*(n,a)\to\infty$ (see Eq. (S21)), the recursion becomes $q_n(a,\bar{K})=\int_0^\infty \mu_n e^{-\mu_n t}q_{n-1,\bar{K}}\left(\Phi_n(a,t),\bar{K}\right)\,dt$. With $a_\infty(n-1)\geq a_\infty(n)\geq a_{\text{th}}$, we have $q_{n-1}\left(\Phi_n(a,t),\bar{K}\right)=1$ and thus $q_n(a,\bar{K})=\int_0^\infty \mu_n e^{-\mu_n t}\,dt=1$. This correctly encodes that since $a_{\text{th}}$ cannot be reached while the population remains at $n$, the population extinction in Phase I is certain when $a_\infty(n)\geq a_{\text{th}}$.

To illustrate how Eq. (S22) is evaluated, it is useful to consider the first steps of the recursion for a concrete example with $\alpha=1.4\times 10^{-3}$, $b_{\text{out}}=0.4$, $R=b_{\text{in}}/b_{\text{out}}=1.05$ (i.e. $b_{\text{in}}=0.42$), $a_{\text{th}}=1$, and $\bar{K}=225$. Assuming $a(0)=1.2>a_{\text{th}}$, the first step of the recursion starts from the boundary condition $q_0(a,\bar{K})=1$ with $a>a_{\text{th}}$, since a population with $N=0$ is already extinct. For $n=1$, we compute $\psi_1=b_{\text{out}}+\alpha=0.4+0.0014=0.4014$, and therefore $a_\infty(1)=\frac{b_{\text{in}}}{\psi_1}\approx\frac{0.42}{0.4014}\approx 1.046$. Since $a_\infty(1)>a_{\text{th}}$, the antimicrobial concentration cannot cross $a_{\text{th}}$ while the population remains at $n=1$ and we therefore have $t^*(1,a=1.2)=\infty$. With the death rate $\mu_1=1/\bar{K}\approx 4.44\times 10^{-3}$ and the boundary condition $q_0=1$, we get $q_1(1.2,\bar{K})=\int_0^\infty \mu_1 e^{-\mu_1 t}q_0\,\mathrm{d}t=\int_0^\infty \mu_1 e^{-\mu_1 t}\,\mathrm{d}t=1$. We have thus found $q_1(1.2,\bar{K})=1$. In this example, when there is only one microorganism, the antimicrobial cannot fall below the threshold before the final death occurs and extinction occurs with probability one. We use the same procedure to compute $q_2$. For $n=2$, we have $\psi_2=b_{\text{out}}+2\alpha=0.4028$, and therefore $a_\infty(2)=\frac{0.42}{0.4028}\approx 1.043$. Since, $a_\infty(2)>a_{\text{th}}$, the antimicrobial cannot reach $a_{\text{th}}$ while at $n=2$ implying $t^*(2,a=1.2)=\infty$. The death rate is $\mu_2=2^2/\bar{K}\approx 1.78\times 10^{-2}$, and we get $q_2(1.2,\bar{K})=\int_0^\infty \mu_2 e^{-\mu_2 t}q_1(\Phi_2(1.2,t))\,\mathrm{d}t$, where $\Phi_2(1.2,t)=a_\infty(2)+[1.2-a_\infty(2)]\,e^{-\lambda_2 t}>a_{\text{th}}$ gives the antimicrobial concentration while the population changes from $n=2$ to $n=1$. Since $\Phi_2(1.2,t)>a_{\text{th}}$, $q_1(\Phi_2(1.2,t))=1$ and therefore $q_2(1.2,\bar{K})=\int_0^\infty \mu_2 e^{-\mu_2 t}\,\mathrm{d}t=1$. In this example, when $n=2$ the extinction is guaranteed. This procedure is reiterated to obtained $q_3,\ldots,q_{N_0}$ in turn. For the parameter of this example, the first few steps of the recursion are particularly simple because the drug concentration cannot cross the threshold when $n$ is small. The population size at which this becomes possible is obtained from $a_\infty(n)=\frac{b_{\text{in}}}{b_{\text{out}}+\alpha n}<a_{\text{th}}$, and in this examples is $n>(0.42-0.4)/0.0014\simeq 14.29$. Hence, for integer $n$, a downwards threshold crossing first becomes possible for $n\geq 15$. For such population sizes, $a_\infty(n)<a_{\text{th}}$ and the threshold crossing time $t^*(a,n)$ is finite and given Eq. (S21). The recursion then takes the form $q_n(a,\bar{K})=\int_0^{t^*(a,n)} \mu_n e^{-\mu_n(\bar{K})t}q_{n-1,\bar{K}}\left(\Phi_n(a,t),\bar{K}\right)\,\mathrm{d}t$. In contrast to the cases $n=1$ and $n=2$, the finite upper integration limit accounts for the possibility that $a(t)$ reaches $a_{\text{th}}$ before the next death occurs.

As illustrated by the above example, starting from $q_0(a)=1$, the backwards recursion (S22) gives successively $q_1,q_2,\ldots,q_{N_0}$, up to the initial population size $N_0$. For initial state $(N_0,a_0)$ with $a_0\geq a_{\text{th}}$, the probability of extinction before the first crossing of the drug-inactivation threshold $a_{\text{th}}$ is $\widetilde{P}^I_{\text{ext}}=q_{N_0}(a_0,\bar{K})$, where the superscript $I$ indicates extinction in Phase I and the tilde signifies that only extinction events taking place while $a\geq a_{\text{th}}$ are counted (those happening after multiple-threshold crossings are ignored). Since extinction is unlikely to occur in Phase II in an observable time when $K\gg 1$ and our simulation results showed that extinction after multiple threshold crossings are rare events, the solution of Eq. (S22) gives us a good approximation of extinction probability conditioned to Phase I in the chemostat model and of the overall extinction probability: $q_{N_0}(a_0,\bar{K})=\widetilde{P}^I_{\text{ext}}\approx P^I_{\text{ext}}\approx P_{\text{ext}}$. In practice, Eq. (S22) is solved semi-analytically: The recursion relation is exact, and the integrals are evaluated numerically. In Fig. 5(a,b), the numerical solutions of Eq. (S22) is found to be in good agreement with the results of stochastic simulations, with some minor deviations near the crossovers.

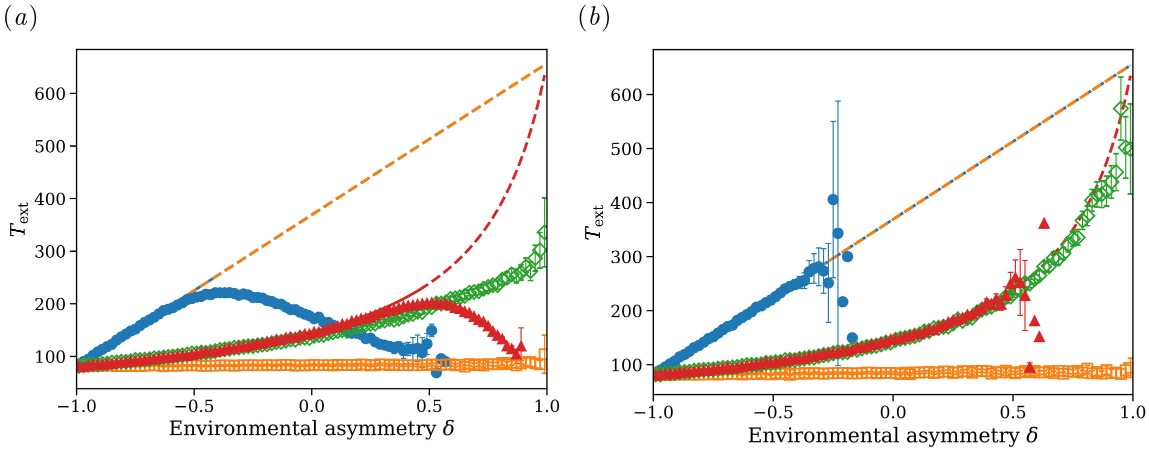


Figure S4: Conditional mean extinction time $T_{\text{ext,I}}$ up to a time $t = t_M$ with a time-switching carrying capacity as a function of $\delta$ (switching asymmetry) for different values of $\nu$; see text. $K(t)$ is defined by Eq. (5). Symbols are from simulations: $\nu = 100$ (triangles, red), $\nu = 10^{-4}$ (squares, orange), $\nu = 0.1$ (diamonds, green), and for reference $\bar{K} = \langle K \rangle$ constant (circles, blue). Lines are from Eqs. (S25) and (S26). (a) $T_{\text{ext,I}}(\delta)$ for the without-drug-input model ($b_{\text{in}} = b_{\text{out}} = 0$) with $a_0 = 5$. (b) $T_{\text{ext,I}}(\delta)$ for the chemostat model with $a_0 = 2$, $b_{\text{in}} = 0.42$, and $b_{\text{out}} = 0.4$. In the examples of (a) and (b) with $\nu = 10^{-4}$, extinction by $t_M$ is unlikely when $K = K_+$ and occurs only for $K = K_-$, yielding $T_{\text{ext,I}} \approx \frac{\pi^2}{6} K_-$; see Sec. E. The size of the error bars greatly increases with $\delta$, and become very large when $P_{\text{ext}}$ approaches zero. For high enough values of $\delta$, no extinction times are reported (in these examples, when $\nu = 100$ and for $K = \bar{K}$ constant) since no Phase I extinctions were recorded ($P_{\text{ext}} \approx 0$); see Figs. 3(b) and 5. Other parameters are $\alpha = 1.4 \cdot 10^{-3}$, $K_- = 50$, $K_+ = 400$, $a_{\text{th}} = 1$ and $t_M = 2500$.

The above backward first-step recursion can be used to obtain the Phase I extinction probability (with the same caveat about multiple threshold crossings) for a fast- and slow-switching carrying capacity.

When $\nu \gg 1$, we have $K \approx \mathcal{K}$. Thus, with Eq. (5) and $\mu_n(\mathcal{K}) = n^2/\mathcal{K}$, we consider the backward recursion

$$q_n^{(\infty)}(a, \mathcal{K}) = \int_0^{t^*(n,a)} \mu_n(\mathcal{K}) e^{-\mu_n(\mathcal{K})t} q_{n-1}^{(\infty)}(\Phi_n(a,t), \mathcal{K}) \, dt, \tag{S23}$$

boundary conditions $q_0^{(\infty)}(a, \mathcal{K}) = 1$ for all $a \geq 0$ and $q_n^{(\infty)}(a, \mathcal{K}) = 0$, for $n \geq 1$, $a < a_{\text{th}}$. Solving this equation as explained above, we obtain $\widetilde{P}_{\text{ext}}^{I} \approx q_{N_0}^{(\infty)}(a_0, \mathcal{K})$ that gives a good approximation of the Phase I extinction probability when the carrying capacity switches at a fast rate, as shown by the results of Fig. 5(a,b).

When $\nu \ll 1/K_+$, we can assume that $K = K_\pm$ with probability $(1 \pm \delta)/2$ while the population is in Phase I. In this case, we need to solve Eq. (S22) with $\mu_n(K_\pm) = K_\pm/n^2$, yielding $q_{N_0}(a_0, K_\pm)$, from which we obtain

$$q_{N_0}^{(0)}(a_0) = \frac{1-\delta}{2} q_{N_0}(a_0, K_-) + \frac{1+\delta}{2} q_{N_0}(a_0, K_+). \tag{S24}$$

This gives a good approximation of the Phase I extinction probability when the carrying capacity switches at a slow rate, $\widetilde{P}_{\text{ext}}^{I} \approx q_{N_0}^{(0)}(a_0)$, as found in Fig. 5(a,b), when threshold re-crossing and return to Phase I can be neglected (see Secs. 4.2, 5 and H).

### E Conditional mean extinction time in Phase I

In addition to the extinction probability, we have studied the mean time for the extinction of a population subject to a carrying capacity $K$ to occur in Phase I (METI) up to a time $t = t_M$. The population extinction time across Phases I and II is defined as $t_{\text{ext}} \equiv \inf \{t \geq 0 : N(t) = 0\}$. We have computed the *conditional* mean extinction time $T_{\text{ext,I}} \equiv \mathbb{E}(t_{\text{ext}}|a(t_{\text{ext}}) \geq a_{\text{th}})$, where the condition

$a(t_{\text{ext}}) \geq a_{\text{th}}$ ensures that the average is only on the extinction events taking place in Phase I (possibly after re-crossing $a_{\text{th}}$ when $b_{\text{in}}, b_{\text{out}} > 0$; see Sec. 4.2). The METI is analysed as a function of the parameter $\delta$ representing the environmental switching bias, and that is proportional the inoculum size when $N_0 = \langle K \rangle \gg 1$; see Sec. 2.2.

Since the population is finite and $N = 0$ is the absorbing state of the (constrained) birth-death process $\{N(t)\}$, extinction is its unavoidable outcome. However, it occurs after an enormously long time when the population reaches Phase II [16–18], and the mean of $t_{\text{ext}}$ is thus an unobservable quantity; see Sec. 5. Here, we focus on the population extinction occurring in a finite and observable time during Phase I and ignore extinction events occurring in Phase II. We have thus recorded the time of all the extinction events occurring in Phase I and used these data to compute the mean extinction time among the trajectories $N(t)$ becoming extinct in Phase I (METI), denoted by $T_{\text{ext,I}}$; see above and Sec. C. In the chemostat model these also include the extinction events resulting from $a$ crossing $a_{\text{th}}$ more than once before $N = 0$ while $a \geq a_{\text{th}}$.

It is useful to remember that, in the absence of the inactivation threshold, the population can never grow and $\{N(t)\}$ is a pure death process that is “unconditioned” on the dynamics of $a$, leading to the guaranteed extinction of the population. In this case, when the carrying capacity is constant, $K = \bar{K}$, $N(t)$ decreases in Phase I according to the unconditioned pure death process $n \longrightarrow n - 1$ for $n = N_0, N_0 - 1, \ldots, 1$ at rate $\mu_n = n^2/\bar{K}$; see Eq. (S11). In this case, extinction occurs after a time $t_{\text{ext, unc.}}(\bar{K}) = \sum_{n=1}^{N_0} W_n$, where $W_n \sim \text{Exp}(n^2/\bar{K})$ are (independent) exponential random waiting times whose probability density is given by Eq. (S12). With $\mathbb{E}(W_n) = \bar{K}/n^2$, the mean extinction time of the unconditioned pure random death process (guaranteed extinction) is thus

$$T_{\text{ext,unc.}}(\bar{K}) \equiv \mathbb{E}(t_{\text{ext, unc.}}(\bar{K})) = \sum_{n=1}^{N_0} \mathbb{E}(W_n) = \bar{K} \sum_{n=1}^{N_0} \frac{1}{n^2} \quad \overset{N_0 \gg 1}{\longrightarrow} \quad \frac{\pi^2 \bar{K}}{6}. \tag{S25}$$

In the models considered here, when $K = \bar{K}$ is constant, $N(t)$ decreases in Phase I according to the death process *conditioned* on $a \geq a_{\text{th}}$: $n \longrightarrow n - 1$ ($n = N_0, N_0 - 1, \ldots, 1$) at rate $n^2/\bar{K}$; see Eq. (2). Some $N$-trajectories that would become extinct after $a$ is below $a_{\text{th}}$ do not contribute to $T_{\text{ext,I}}$ whereas they are counted in Eq. (S25) along all others trajectories. Since $T_{\text{ext,I}}$ samples only a subset of extinction trajectories of the unconditioned death process, $T_{\text{ext,unc.}}$ is an upper bound of the METI: $T_{\text{ext,I}} \leq T_{\text{ext,unc.}}(\bar{K})$

When the extinction probability is close to 1, that is for sufficiently low values of $\delta$ (see Secs. 3.2 and 4.2), most $N$-trajectories are likely to become extinct regardless of the dynamics of $a(t)$. In this case (where $t_{\text{ext}} < t^*$ ), we have $T_{\text{ext,I}} \approx T_{\text{ext,unc.}}(\bar{K}) \approx \frac{\pi^2}{6}\bar{K}$, when $N_0 \gg 1$. In the examples of Fig. S4, where $N_0 = \bar{K} = \langle K \rangle = \frac{1}{2}[K_+ + K_- + \delta(K_+ - K_-)] \gg 1$, when $K = \bar{K}$, we find that $T_{\text{ext,I}}$ increases approximately linearly with $\delta$ on $-1 \leq \delta \lesssim -0.5$, in agreement with Eq. (S25). When $\delta \gtrsim -0.5$, extinction in Phase I occurs with a probability much lower than 1 (see Figs. 3(b) and 5(b)). Late extinction of unconstrained trajectories are thus discared from the calculation of $T_{\text{ext,I}}$ that is based only on “early extinction” events. In Fig. S4(a), this results in $T_{\text{ext,I}}$ decreasing with $\delta$ when $\delta \gtrsim -0.5$, and $T_{\text{ext,I}}$ exhibiting a non-monotonic dependence on $\delta$. As $\delta$ is increased further towards 1, extinction in Phase I is increasingly unlikely and the error bars on the METI become very large and eventually, for $\delta \gtrsim 0.6$ in Fig. S4(a) and $\delta \gtrsim -0.2$ in Fig. S4(b), no extinction events were recorded during the simulation runs. A relevant feature in the METI of both model variants is in the shape of the extinction-to-survival transition: it is much sharper in the chemostat than in the without-drug-input model. As a result, Phase I extinction becomes extremely rare in the latter model for $\delta \gtrsim -0.25$, yielding data missing in Fig. S4(b) for values of $\delta$ for which there are noisy simulation data in Fig. S4(a).

When the population is subject to the carrying capacity given by Eq. (5) switching at a high rate $\nu \gg 1$, we have $K \approx \mathcal{K} = \frac{2K_+K_-}{(K_++K_-)-\delta(K_+-K_-)}$; see Eq. (6). Following the above reasoning, we can characterise the METI as follows:

$$T_{\text{ext,I}} \approx T_{\text{ext,I}}^{(\infty)} \equiv T_{\text{ext,unc.}}(\mathcal{K}) \approx \frac{\pi^2}{6}\mathcal{K} = \frac{\frac{\pi^2}{3}K_+K_-}{(K_+ + K_-) - \delta(K_+ - K_-)} \tag{S26}$$

when $P_{\text{ext}} \approx 1$, and $T_{\text{ext,I}} \leq T_{\text{ext,I}}^{(\infty)} \approx \frac{\pi^2}{6}\mathcal{K}$ when the probability of extinction is Phase I is much lower than 1. In Fig. S4, we find that simulation data for the METI with the switching rate $\nu = 100$ grow with $\delta$ according to $T_{\text{ext,I}} \propto \mathcal{K}$ when $\delta \lesssim 0.3$ in Fig. S4(a) and $\delta \lesssim 0.5$ in Fig. S4(b), which are regimes where extinction is likely in Phase I. For higher values of $\delta$ the METI decreases, the error bars become large as the number of early extinctions become rare and no Phase I extinction times were recorded.

For the carrying capacity given by Eq. (5) switching at the slow rate $\nu \ll 1/K_+$, during the entire Phase I, we can assume to have $K = K_\pm$ with a probability $\frac{1\pm\delta}{2}$; see Eq. (6). Hence, adapting the above discussion, we can characterise the METI as follows:

$$T_{\text{ext,I}} \approx T_{\text{ext,I}}^{(0)} \equiv \frac{1-\delta}{2} T_{\text{ext,unc.}}(K_-) + \frac{1+\delta}{2} T_{\text{ext,unc.}}(K_+) \approx \frac{\pi^2}{12} \left[K_+ + K_- + \delta(K_+ - K_-)\right] = \frac{\pi^2}{6} \langle K \rangle \tag{S27}$$

when $P_{\text{ext}} \approx 1$, and $T_{\text{ext,I}} \leq \frac{\pi^2}{6}\langle K \rangle$ when $\frac{1-\delta}{2} < P_{\text{ext}} < 1$. This means that, when $\nu \ll 1/\langle K \rangle$, $K(t)$ is unlikely to switch prior to population extinction in Phase I, an argument that we have used in Sec. 3.2 and 4.2 to analyse $P_{\text{ext}}$ in the slow-switching regime. If there is Phase I extinction only when $K = K_-$ (no Phase I extinction when $K = K_+$), we have $P_{\text{ext}} = \frac{1-\delta}{2}$ and $T_{\text{ext,I}} \approx T_{\text{ext,unc.}}(K_-) \approx \frac{\pi^2}{6} K_-$. This is the case illustrated in Fig.S4(a,b) when $\nu = 10^{-4}$ and the METI does not vary with $\delta$.

When the carrying capacity given by Eq. (5) varies at an intermediate switching rate, $\nu \sim 1$, we have $T_{\text{ext,I}} \leq T_{\text{ext,unc.}}(K_+) \approx \frac{\pi^2}{6} K_+$, which is in accord with the results of Fig. S4(a,b) where $T_{\text{ext,I}}(\delta)$ is found to be an increasing function approaching the upper-bound $\frac{\pi^2}{6} K_+$ when $\delta \to 1$.

The results for the METI shown in Fig.S4(a,b) under a time-switching carrying capacity show very similar features for both model variants. However, an important difference arises when $(N(t), a(t))$ trajectories of the chemostat model can return to Phase I from Phase II after re-crossing the drug-inactivation threshold $a_{\text{th}}$. This phenomenon that, as discussed in Sec. 4.2 (see also Sec. H), occurs on a timescale $t \gtrsim t_M$ in a regime of the chemostat model where $R \gtrsim a_{\text{th}}$ and $\nu \lesssim 1$, leads to late extinction events that can significantly increase the METI in the regimes of slow/intermediate switching; see, e.g., Fig. 5(c). In Fig.S4(b), we have $R < a_{\text{th}}(1 + \alpha K_-/b_{\text{out}})$, and the phenomenon of threshold re-crossing is negligible (on the timescale $t \sim t_M$), which results in a METI for the chemostat model that is similar to Fig.S4(a).

### F Expected stationary drug concentration in the chemostat model

In the chemostat model, the drug concentration does not vanish after the population either becomes extinct in Phase I or reaches Phase II; see Fig. 1(c,d). In the former case, as $N \to 0$ the final antimicrobial concentration is $a_\infty \to R$; see Fig. 1(c,right), while the long-term drug concentration in Phase II, on the timescale $t \sim t_M$, keeps fluctuating with $N$ and $K$ while satisfying $b_{\text{out}}[R - a_\infty] - \alpha N a_\infty = 0$ (see Sec. 4.1); see Fig. 1(d,right). The long-time drug concentration in Phase II is thus a random variable that satisfies

$$a_\infty = \frac{b_{\text{out}} R}{b_{\text{out}} + \alpha N} \leq R,$$

where $N$ is distributed according to its quasi-stationary distribution; see Sec. 5 and Sec. G. The long-time drug concentration $a_\infty$ is therefore a fluctuating quantity that is upper-bounded by $R$ and whose variations are modulated by $N$, which is in turn driven by the time-switching carrying capacity $K(t)$ given by Eq. (5); see Fig. 1(d,right). In Fig. S5, we have computed the expected value of $a_\infty(R)$ after $t = t_M = 2500$, denoted by $\mathbb{E}(a_\infty(R))$, obtained by sampling $10^4$ long time $a(t)$ trajectories (up to $t = t_M$) when $R$ varies (changing $b_{\text{in}}$ and keeping $b_{\text{out}} = 0.4$ and $a_{\text{th}} = 1$ fixed). Regardless of whether or how $K$ varies in time, when $R$ is well above $a_{\text{th}}$ and extinction is likely, we have found that $\mathbb{E}(a_\infty(R)) = a_\infty(R) = R$; see Fig. S5. When $R < a_{\text{th}}$ and the population reaches Phase II, the expected drug concentration grows more slowly with $R$, as $\mathbb{E}(a_\infty(R)) \approx mR$, where $m < 1$ depends on how $K$ varies in time. If $K = \bar{K} = \langle K \rangle$ we have $m = 1/[1 + \alpha \langle K \rangle / b_{\text{out}}]$, and when $K \approx \mathcal{K}$ under fast switching, $m \approx 1/[1 + \alpha \mathcal{K}/b_{\text{out}}]$. These predictions are in good agreement with the results of Fig. S5. In the crossover regions, the shape and slope of $\mathbb{E}(a_\infty(R))$ suddenly change in a way that depends on the rate $\nu$ at which $K$ switches (see Fig. 1(d, right)). Phase II is reached where $\mathbb{E}(a_\infty(R)) \gtrsim \mathbb{E}(a_\infty(R_c)) > a_{\text{th}}$, above the dashed horizontal line in Fig. S5, where $R_c$ is the $K$-dependent critical drug supply-removal ratio found in Fig. 5(a).

In the crossover regions DFs are particularly significant, as indicated by the larger error bars, and can lead to some trajectories $a(t)$ re-crossing the threshold $a_{\text{th}}$ within a time of order $t \sim t_M$, especially

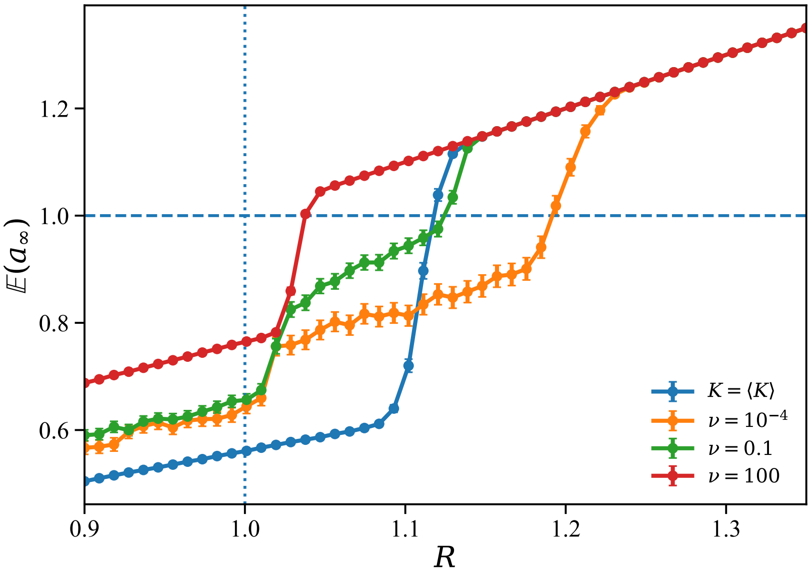


Figure S5: Stationary expected drug concentration $\mathbb{E}(a_\infty)$ computed after $t = t_M$ as function of $R$ for $\nu = 100$ (red), $\nu = 10^{-4}$ (orange), $\nu = 0.1$ (green). $\mathbb{E}(a_\infty(R))$ with a constant carrying capacity $\bar{K} = \langle K \rangle$ is shown as reference (blue). The dashed horizotnal and dotted vertical lines are eyeguides showing $\mathbb{E}(a_\infty) = a_{\text{th}}$ and $R = a_{\text{th}}$. Other parameters are: $\alpha = 1.4 \cdot 10^{-3}$, $b_{\text{out}} = 0.4$, $K_- = 50$, $K_+ = 400$, $a = 5$. Error bars are included and almost unnoticeable (except in the crossovers); see text. Other parameters are $\alpha = 1.4 \cdot 10^{-3}$, $b_{\text{in}} = 0.42$, $b_{\text{out}} = 0.4$ $K_- = 50$, $K_+ = 400$, $a_{\text{th}} = 1$, $a_0 = 2$, $t_M = 2500$.

when $\nu \lesssim 1$ and $R \gtrsim a_{\text{th}}$ as discussed in Sec. 4.2 (see also Sec. H). Threshold re-crossing from below and return to Phase I are responsible for an additional contribution to the extinction probability, neither captured by the mean-field analysis of Sec. 4.1 nor by the first-step approach of Sec. D.3; see, e.g. Fig. 5(c,d). The main changes in Fig. S5 for $t \gtrsim t_M$ would be that for $\nu \lesssim 1$ (green and orange) we would have $\mathbb{E}(a_\infty(R)) \to R$ more rapidly with $R$ than in Fig. S5 where $t = t_M$. It is also worth noticing that in the crossovers, extinction is not certain even if the average drug concentration exceeds the scMIC, i.e. even if $\mathbb{E}(a_\infty(R)) > a_{\text{th}}$.

### G Piecewise-deterministic Markov process and $N$-QSD

In this section we discuss the dynamics of both model variants when demographic fluctuations (DFs) are entirely neglected, in terms of the so-called piece-deterministic piecewise Markov (PDMP) process [11,12]. The PDMP description is particularly useful to describe the population quasi-stationary distribution ($N$-QSD) that characterises the long-time dynamics in Phase II; see Sec. 5.

#### G.1 Piecewise-deterministic process

When the main source of fluctuations comes from the randomly switching carrying capacity rather than from DFs, the population dynamics can be described by the PDMP obtained by assuming that both $N$ and the antimicrobial concentration $a$ vary deterministically between two between successive switches of $K(t)$. With Eqs. (2) and (3), this yields

$$\dot{N} = N\Theta(a_{\text{th}} - a) - \frac{N^2}{K(t)} \quad \text{coupled to } \dot{a} = b_{\text{in}} - b_{\text{out}} a - \alpha N a \tag{S28}$$

when $b_{\text{in}} > 0, b_{\text{out}} > 0$ (chemostat model), where the carrying capacity $K(t) \in \{K_-, K_+\}$ is driven by the dichotomous environmental noise $\xi(t) \in \{-1, +1\}$ at switching rates $\nu_\pm = \nu(1 \mp \delta)$, and given by $K(t) = \frac{1}{2}[K_+ + K_- + \xi(t)(K_+ - K_-)]$; see Eq.(5) and Sec. 2.2. According to this PDMP, the population size decreases at a per capita rate $N/K(t)$ when $a \leq a_{\text{th}}$ (Phase I) and follows a switching-logistic dynamics when $a > a_{\text{th}}$ (Phase II); see Eq. (S29). When $b_{\text{in}} = b_{\text{out}} = 0$ (without-drug-input model), the PDMP is similarly defined by the coupling of $\dot{N} = N\Theta(a_{\text{th}} - a) - \frac{N^2}{K(t)}$ and $\dot{a} = -\alpha N a$.

Both the full individual-based model with birth-death dynamics (see Eq. (2)), and the PDMP are initialised with the same population size $N_0$, antimicrobial concentration $a_0 > a_{\text{th}}$, and environmental switching parameters. As explained in Sec. C, $K(t)$ is sampled from its stationary distribution, i.e. $K(0) = K_{\pm}$ with probabilities $(1 \pm \delta)/2$. Each dynamics formulation (individual-based and PDMP) then follows its own independently generated environmental switching history. In the model formulation individual-based dynamics, population changes occur through discrete birth and death events, whereas in the PDMP $N$ evolves deterministically between two successive environmental switches.

The PDMP defined by (S28) describes the dynamics of $N$ and $a$ across both phases when DFs are ignored. In Phase I, each trajectory of this PDMP is followed until either the antimicrobial concentration reaches $a_{\text{th}}$ or the population becomes extinct. In the absence of DFs, $N = 0$ cannot be attained and we adopt the convention of assuming that extinction occurs when the population reaches the small-population cutoff $N = 1$. A PDMP trajectory is therefore classified as extinct if it reaches this cutoff before the antimicrobial concentration crosses the threshold. Only $N$-trajectories that successfully reach $a_{\text{th}}$ while $N > 1$ enter Phase II where growth is restored.

In Phase II, the equation for $N$ is independent of the antimicrobial concentration, and the population dynamics is thus characterised by a decoupled piecewise-deterministic process for $N$, referred to as $N$-PDMP, and defined by the switching logistic equation [19,20]

$$\dot{N}(t) = N\left(1 - \frac{N}{K(t)}\right) = \begin{cases} N(t)\left[1 - \dfrac{N(t)}{K_-}\right], & \xi = -1, \\ N(t)\left[1 - \dfrac{N(t)}{K_+}\right], & \xi = 1. \end{cases} \tag{S29}$$

**$N$-PDMP stationary density.** As discussed in Sec. 5, the long-time dynamics in Phase II is characterised by the population $N$-QSD defined as $p(N) = \mathbb{P}(N(t) = N)$, and obtained by sampling the value of $N$ for the trajectories that are in Phase II after $t \sim t'_M \gg 1$ (see below and Sec. 5). The $N$-QSD is independent of the initial condition with which the dynamics start in Phase I and its features are aptly captured by the marginal stationary probability density of the $N$-PDMP that read [2,19–28]:

$$p_{\text{PDMP}}(N) = \frac{Z}{N^2}\left(\frac{K_+}{N} - 1\right)^{\nu(1-\delta)-1}\left(1 - \frac{K_-}{N}\right)^{\nu(1+\delta)-1}, \qquad K_- < N < K_+, \tag{S30}$$

where $Z$ is the normalisation constant. The density $p_{\text{PDMP}}$ describes the long-term distribution of $N$ generated by environmental switching when DFs are neglected. While the Phase-II dynamics is independent of how the population enters this phase, whether a numerical trajectory starting in Phase I actually reaches this stationary regime depends on its ability to survive Phase I.

The $p_{\text{PDMP}}$ predicts that for a slow switching carrying capacity ($\nu \ll 1$ and $|\delta| < 1$), the long-term population distribution is bimodal, with $N \approx K_{\pm}$ with probability $(1 \pm \delta)/2$. As discussed in Sec. 2.2, when $\nu \gg 1$ and $|\delta| < 1$ (fast-switching $K$), the environmental noise self-averages and the population experiences an effective carrying capacity $\mathcal{K} = \frac{2K_+K_-}{(1-\delta)K_+ + (1+\delta)K_-}$; see Eq. (6). For a fast-switching $K(t)$, the $p_{\text{PDMP}}$ predicts that the long-term Phase-II population distribution is unimodal and peaked around $N \simeq \mathcal{K}$ [2,19–28]. The intermediate switching regimes lie between these two limiting behaviours. As the rate of environmental switching increases, the population has progressively less time to relax towards either $K_-$ or $K_+$ before the next environmental switch. The two peaks characteristic of the slow-switching regime becomes less pronounced, and the stationary Phase-II distribution progressively approaches the unimodal fast-switching form.

#### G.2 $N$-QSD histograms

To characterise the long-time dynamics in Phase II and examine the predictions obtained from $p_{\text{PDMP}}$, we compare the long-term population distributions obtained from the individual-based model with birth-death dynamics with those obtained from the PDMP trajectories remaining in Phase II and the analytical predictions of $p_{\text{PDMP}}(N)$ given by Eq. (S30).

For the stochastic (Gillespie) simulations of the individual-based model, only the $N$-trajectories entering Phase II are retained for the population-distribution analysis. These trajectories are then evolved for a further interval of $t'_M = 10t_M = 25000$ and the sizes of those that are still in Phase II after this additional time are sampled while any trajectory that becomes extinct during this Phase-II interval is excluded from the final quasi-stationary sample (see below). Since the surviving population enters Phase II after a time $t^* = \mathcal{O}(1/b_{\text{out}}) \ll t_M$ (see Sec. 4.1), the $N$-QSD represents the quasi-stationary distribution on the timescale $t \sim t'_M$.

For the stochastic simulations with the PDMP, the dynamics of $N$ and $a$ are implemented according to Eqs. (S28). An $N$-trajectory is disregarded if the population reaches the Phase-I extinction cutoff $N = 1$ while $a \geq a_{\text{th}}$. Each $N$-trajectory reaching Phase II after a time $t^*$, with $a(t^*) = a_{\text{th}}$ and $N(t^*) > 1$, is evolved for an additional interval $t'_M$ according to the $N$-PDMP defined by Eq. (S29), and its final size is recorded if the trajectory is in Phase II at time $t^* + t'_M$, and discarded from the $N$-PDMP long-time sample. In regimes where extinction is very likely, and the piecewise-deterministic process produces no $N$-trajectories on a timescale $t \sim t'_M$, there is no $N$-PDMP long-time population distribution, and no $N$-PDMP histograms are available.

The histogram of $N$-PDMP long-time distribution can be computed analytically from Eq. (S30), and compared with the $N$-QSD histogram of the individual-based model by multiplying $p_{\text{PDMP}}$ by the total number of $N$-trajectories evolving with birth-death dynamics that are in Phase II at time $t^* + t'_M$.

In Figure S6, the long-time population distributions obtained from Gillespie and $N$-PDMP simulations, and from $p_{\text{PDMP}}$ are compared across different switching regimes for the (without-drug-input) model with $b_{\text{in}} = b_{\text{out}} = 0$. In this model variant, $a(t)$ can cross the threshold $a_{\text{th}}$ at most once, and $N$-trajectories that enter Phase II never return to Phase I. The comparison shows that results from $N$-PDMP and $p_{\text{PDMP}}$ capture many features of the actual $N$-QSD obtained from Gillespie simulations: the general shape, as well as the locations of the peaks, are aptly reproduced across all switching regimes. Since the PDMP description ignores DFs, the histograms from $N$-PDMP simulations and $p_{\text{PDMP}}$ naturally fail to account for the width about the peaks as they assume that $N \in [K_-, K_+]$ [2,19–28]. In the example of Figure S6(c), extinction is very likely in Phase I under fast switching, and in this case the piecewise-deterministic process produced no $N$-trajectories such that $N > 1$ when $a = a_{\text{th}}$ and therefore no $N$-PDMP simulations are in Phase II in this case, and as a result no $N$-PDMP histogram is obtained for this example (while the $N$-QSD histogram from Gillespie simulations is well-defined).

A similar comparison is reported in Figure S7 for chemostat model (with $b_{\text{in}} = 0.42$, $b_{\text{out}} = 0.4$). In this case, as discussed in Sec. 4.2, $a(t)$ can cross the threshold $a_{\text{th}}$ more than once, causing some $N$-trajectories to return from Phase II to phase I where they eventually become extinct. These returning $N$-trajectories are removed from the long-time sample on which the histograms are built, and they are not accounted by $p_{\text{PDMP}}$. Threshold re-crossing and return to Phase I can be neglected for the parameter set used in Fig. S7, and in this case the distributions that are shown characterise the long-time $N$-trajectories reaching Phase II. As in the case without drug inflow/outflow, the comparison of the distribution shows that the histograms obtained from $N$-PDMP simulations and $p_{\text{PDMP}}$ capture most features of the $N$-QSD obtained from Gillespie simulations, with the same caveat as above (omission of DFs), and indeed look similar to those of Fig. S6. When threshold re-crossing and return to Phase I from Phase II, is likely to be observed on a timescale $t \sim t'_M$, the long-time histograms and marginal stationary distribution of the $N$-PDMP (S29) correspond to the distribution of the $N$-trajectories remaining in Phase II on the timescale $t \sim t'_M$, when there are enough of them to obtain enough statistics to obtain a suitable distribution.

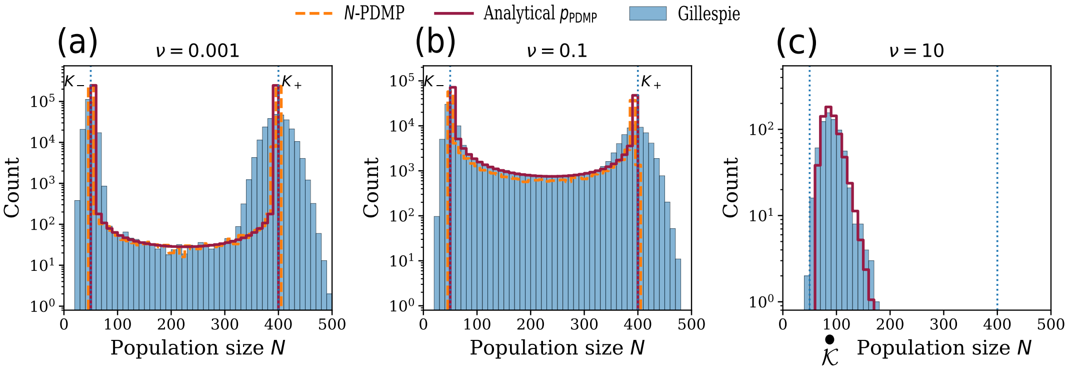


Figure S6: Phase II long-time distribution of the population subject to a time-switching carrying capacity $K$ in the model with $b_{\text{in}} = b_{\text{out}} = 0$. $K(t)$ is defined by Eq. (5). The long-time population distribution has been obtained on the timescale $t \sim t'_M = 25000$ for different switching rates $\nu$ keeping $\delta = 0$ (symmetric switching); see text. Blue bars show the $N$-QSD from the Gillespie simulations with birth-death population dynamics. Orange dashed lines show the histograms from $N$-PDMP simulations. Distributions are shown in semi-log scale. Solid red lines have been obtained from the expression (S30) of $p_{\text{PDMP}}$. (a) $\nu = 10^{-3}$ (slow-switching); (b) $\nu = 0.1$ (intermediate-switching); (c) $\nu = 10$ (fast-switching). In this case, no $N$-trajectories with the PDMP dynamics reached Phase II; see text. The dot indicates $N \approx \mathcal{K} \approx 88.89$, approximately where the unimodal $N$-QSD is peaked.

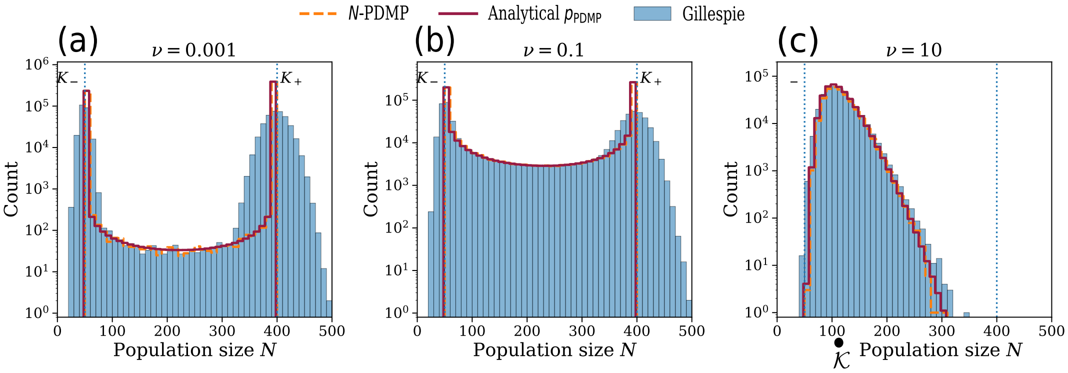


Figure S7: Phase II long-time distribution of the population subject to a time-switching carrying capacity in the chemostat model with $b_{\text{in}} = 0.42$ and $b_{\text{out}} = 0.4$. $K(t)$ is defined by Eq. (5). The long-time population distribution has been obtained on the timescale $t \sim t'_M = 25000$ for different switching rates $\nu$ keeping $\delta = 0.25$ (bias towards nutrient-rich environment); see text. Blue bars show the $N$-QSD from the Gillespie simulations with birth-death population dynamics. Orange dashed lines show the histograms from $N$-PDMP simulations. Distributions are shown in semi-log scale. Solid red lines have been obtained from the expression (S30) of $p_{\text{PDMP}}$. (a) $\nu = 10^{-3}$ (slow-switching); (b) $\nu = 0.1$ (intermediate-switching); (c) $\nu = 10$ (fast-switching). The dot indicates $N \approx \mathcal{K} \approx 110.34$ that is the approximate where the unimodal $N$-QSD is peaked.

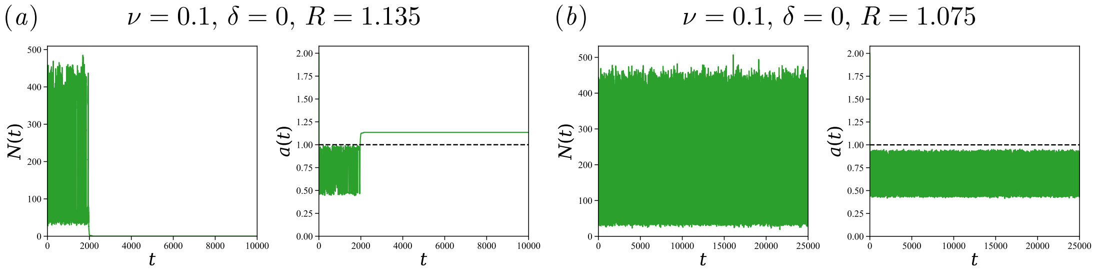



Figure S8: Sample stochastic trajectories of $N(t)$ (left) and $a(t)$ (right) for up to $t = t'_M$ illustrating possible threshold re-crossing and return to Phase I in the chemostat model under intermediate environmental switching ($\nu = 0.1, \delta = 0$) for $b_{\text{out}} = 0.4$ and $b_{\text{in}} = 0.454$ (i.e. $R = 1.135$) in (a), and $b_{\text{in}} = 0.43$ (i.e. $R = 1.075$) in (b). In both cases, $a(t)$ initially decreases below $a_{\text{th}}$, allowing the microbial population to enter Phase II. In (a), $a$ re-crosses the threshold and $N$ returns to Phase I by $t_M$, where the population quickly goes extinct; see text. In (b), the $a(t)$ remains below the threshold and $N(t)$ stays in Phase II up to $t'_M$. Other parameters are: $\alpha = 1.4 \cdot 10^{-3}$, $a_0 = 2$, $a_{\text{th}} = 1$, $N_0 = 225$, $K_- = 50, K_+ = 400$, $t'_M = 25000$.

### H Supplementary figures

In this section, we present supplementary numerical results for the chemostat model and the without-drug-input model in complement to those discussed in the main text. In particular, we examine multiple sample trajectories exhibiting re-crossing of the antimicrobial threshold. We analyse how extending the observation time can change the extinction probability under different environmental switching rates.

As discussed in Sec. 4.2 of the main text, environmental and demographic fluctuations can cause trajectories that initially survive Phase I and reach Phase II to return to Phase I, where extinction may subsequently occur. This fluctuation-driven recrossing extinction mechanism is present for both slow switching and intermediate switching rates, as illustrated in Fig. S8 for $\nu = 0.1$. This threshold re-crossing is triggered by a sequence of environmental switches $K_+ \leftrightarrow K_-$ (with $K_+ \gg K_-$ and $K_- \sim N_c$) coupled with demographic fluctuations. In particular, the sample trajectories in Fig. S8(a) illustrate how fluctuations in the microbial population can allow the antimicrobial concentration to rise above $a_{\text{th}}$ after initially falling below this threshold, thereby suppressing microbial growth again and potentially leading to extinction. The main difference from $\nu \ll 1$ is that re-crossing under intermediate switching can occur even when $K(0) = K_-$ and generally results from a sequence of switches between $K_+$ and $K_-$ in Phase II rather a single switch from $K_+$ to $K_-$; compare Fig. S8(a) with Fig. 5(c) and Fig. S9(a). The sample paths of Fig. S8(a) give an example where threshold re-crossing and return to Phase I occurs on the timescale $t = t'_M = 25000$, while the trajectories of Fig. S8(b) show a case where there is no threshold re-crossing by the observation time $t'_M = 25000$.

Figure S9 illustrates the same fluctuation driven re-crossing extinction mechanism in a slowly switching environment, with $\nu = 10^{-4}$ and $R = 1.135$. As discussed in Sec. 4.2 of the main text, the simulations show an additional contribution to the extinction probability for $1.14 \lesssim R \lesssim 1.2$. This contribution to $P_{\text{ext}}$ stems from trajectories that initially survive Phase I to reach Phase II before returning into Phase I and become extinct. This threshold re-crossing is triggered by an environmental switch from $K_+$ to $K_-$ (with $K_+ \gg K_-$ and $K_- \sim N_c$) and demographic fluctuations when $K_-$ is less than the critical population size $N_c$; see Eq. (13) in Sec. 4.1. Figure S9(a) shows an example of extinction occurring for $\nu = 10^{-4}$ and $R = 1.135$, when $K_-$ is greater than the critical population size $N_c$. Initially, the population fluctuates around $K_+$ while the antimicrobial concentration remains below $a_{\text{th}}$. For $R = 1.135$, the critical population size is $N_c \simeq 38.6$, see Eq. (13), which is smaller than $K_- = 50$. So, while the population may on average remain above $N_c$ after an environmental switch to $K_-$, there are samples where demographic fluctuations can reduce $N$ below $N_c$. This is the case in the sample path of Figure 10(a), where the environmental switch $K_+ \to K_-$ allows the antimicrobial concentration to increase above $a_{\text{th}}$ and the population to return in Phase I where growth is suppressed and leads to extinction.

To quantify this threshold recrossing phenomenon, we have performed $10^4$ stochastic simulations for each of the switching rates $\nu = 10^{-4}$ and $\nu = 0.1$, with $R = 1.135$ and $\delta = 0$. The fraction of

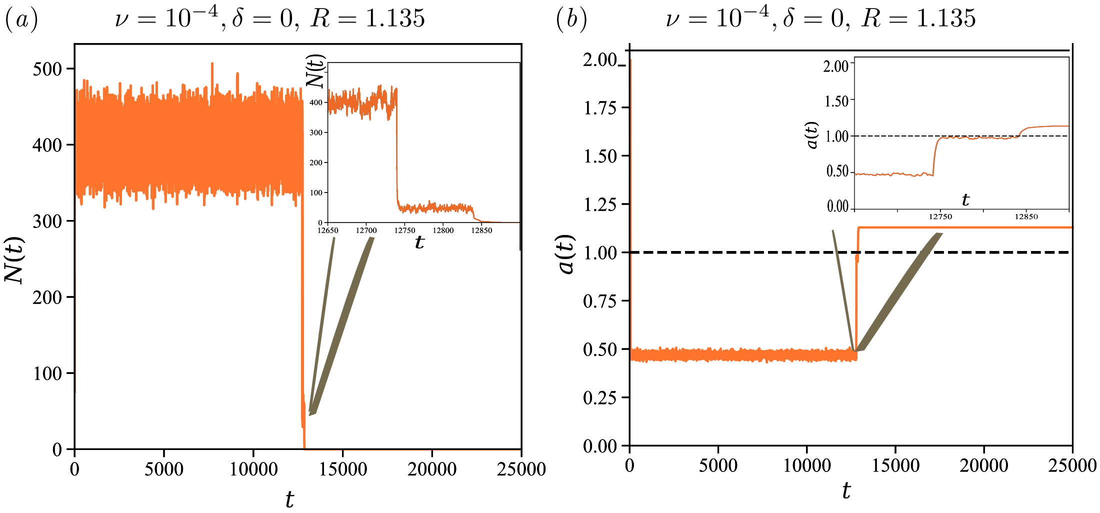


Figure S9: Sample stochastic trajectories of $N(t)$ (a) and $a(t)$ (b) for up to $t = t'_M$ illustrating the phenomenon of fluctuation-driven threshold re-crossing and return to Phase I in the chemostat model in the slow switching regime ($\nu = 10^{-4}, \delta = 0$) with $b_{\text{out}} = 0.4$ and $b_{\text{in}} = 0.454$ (i.e. $R = 1.135$). The microbial population initially survives Phase I and enters Phase II as the antimicrobial concentration falls below $a_{\text{th}}$. Following a late environmental switch $K_+ \to K_-$, and the effect of DFs, $a$ approaches $a_{\text{th}}$ and then re-cross the threshold (b), driving the population back to Phase I where it quickly becomes extinct (a). Other parameters are: $\alpha = 1.4 \cdot 10^{-3}$, $a_0 = 2$, $a_{\text{th}} = 1$, $N_0 = 225$, $K_- = 50, K_+ = 400$, $t'_M = 25000$.

trajectories undergoing two crossings (Phase I $\to$ Phase II $\to$ Phase I) increases from 9.79% to 45.45% for $\nu = 10^{-4}$, and from 30.46% to 37.95% for $\nu = 0.1$, when the observation time is extended from $t_M = 2500$ to $t'_M = 10t_M = 25000$. For slow environmental switching ($\nu = 10^{-4}$), threshold recrossing mostly occur for trajectories starting with $K(0) = K_+$, since those starting with $K(0) = K_-$ generally become extinct before reaching Phase II. When $\delta = 0$, both initial environmental states are equally likely, which can explain why approximately 50% of trajectories exhibit no threshold crossings in this slow switching regime. For intermediate switching ($\nu = 0.1$), the environment can switch several times before the population reaches Phase II, allowing threshold recrossing even for trajectories initially starting at $K(0) = K_-$.

Importantly, we found no trajectory that exhibited more than two threshold crossings in any of the simulations (over either observation times $t_M$ and $t'_M = 10t_M$). This is consistent with the model dynamics: following an upward crossing into Phase I, microbial growth is suppressed, and the population decline weakens antimicrobial degradation, making another downward threshold crossing unlikely. Out of 10000 sample trajectories for both $\nu = 0.1$ and $\nu = 0.0001$, we saw 0 trajectories showing more than two threshold crossings.

We further investigate how threshold re-crossing affects the extinction probability when the observation time is extended from $t_M = 2500$ to $t'_M = 10t_M$. In particular, Figs. S10 and S11 complement Figs. 5(a) and 6 of the main text, respectively, by accounting for additional late extinction events arising when trajectories initially reaching Phase II return back to Phase I.

Fig. S10 shows how extending the observation time (after $t = t'_M = 10t_M = 25000$) increases $P_{\text{ext}}$ as a function of $R$, particularly in the slowly switching regime for $1.14 \lesssim R \lesssim 1.2$. This increase arises from additional trajectories that return to Phase I and become extinct at later times, which are not captured within $t_M$. Consequently, the numerical results deviate further from the slow switching semi-analytical approximation, which neglects the possibility of environmental switches occurring during the recovery dynamics in Phase II (this is because the slow-switching semi-analytical prediction assumes no switching occurs). For intermediate switching ($\nu = 0.1$), the increase in $P_{\text{ext}}$ still exists but is comparatively smaller, since most threshold recrossing events are already captured within $t_M$, as can be seen in Figs. 5(a) and S10 .

Figure S11 shows additional heatmaps of the extinction probability as a function of $R$ and the environmental switching rate $\nu$, for different values of $\delta$. Compared with Fig. 6, extending the observation

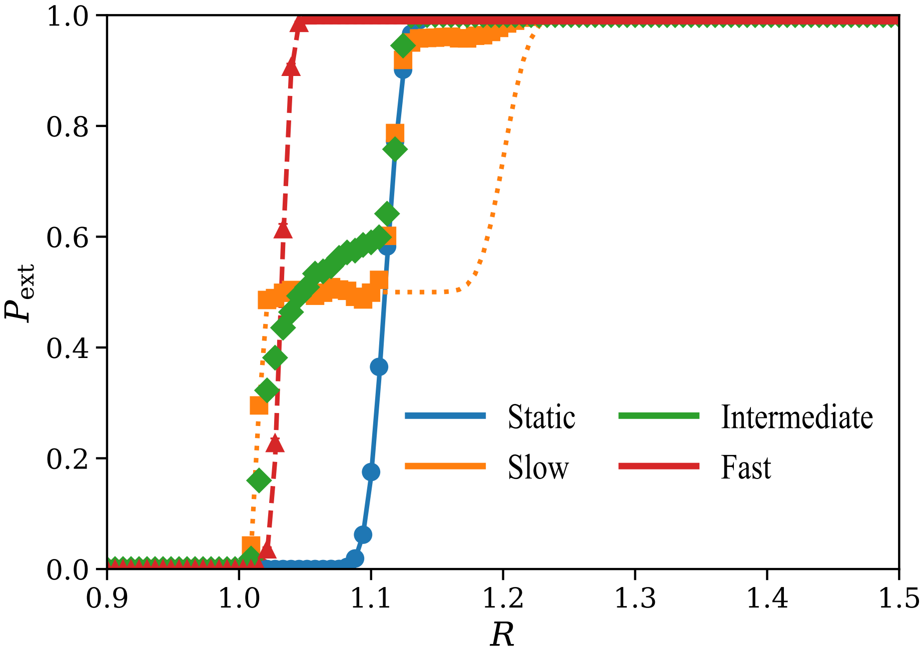


Figure S10: Extinction probability $P_{\text{ext}}$ as a function of the antimicrobial supply-to-removal ratio $R = b_{\text{in}}/b_{\text{out}}$ in the chemostat model for different values of the switching rate $\nu$ of the carrying capacity (at $\delta = 0$). $K(t)$ is defined by Eq. (5) and $N_0 = \langle K \rangle$; see Eq. (10). Symbols are from stochastic simulations obtained after an extended time $t'_M = 10t_M = 25000$’: $\nu = 100$ (triangles, dashed lines, red), $\nu = 10^{-4}$ (squares, dotted lines, orange), $\nu = 0.1$ (diamonds, green). For reference, results obtained with $K = \bar{K} = \langle K \rangle$ constant are also shown (circles, solid lines, blue). Lines are from Eqs. (S22), (S23) and (S24) (see Sec. D.3). These results have to be compared with those of Fig. 5(a) reporting simulation data for for $P_{\text{ext}}(R)$ using the same parameters obtained after a shorter time $t_M = t'_M/10 = 2500$. With longer observation time $t'_M$, more late threshold re-crossing events are captured and add contributions to $P_{\text{ext}}$ not present in Fig. 5(a) and missed by the theoretical predictions of Sec. D.3, especially in the slow switching regime where $\nu \ll 1$; see text. Other parameters are $\alpha = 1.4 \cdot 10^{-3}$, $K_- = 50$, $K_+ = 400$, $a_{\text{th}} = 1$, $a_0 = 2$.

time from $t_M = 2500$ to $t'_M = 10t_M$ in S11(a) and from $t_M = 2500$ to $8t_M$ in S11(b) leads to an increase in $P_{\text{ext}}$, particularly in the slow and intermediate switching regimes and near the extinction-survival transition region. This results from additional $N$-trajectories returning into Phase I after threshold re-crossings, which the longer observation time helps capture.

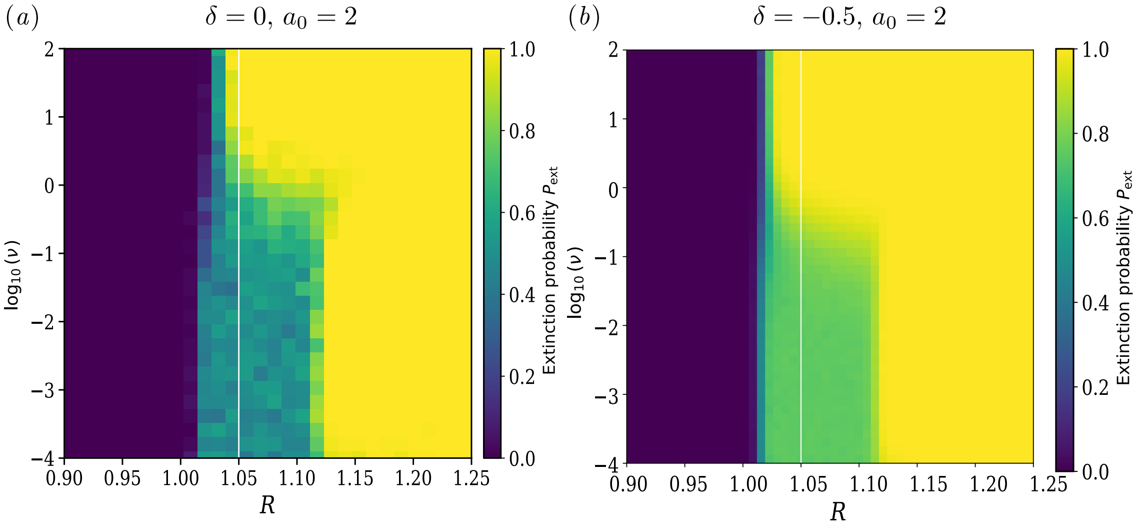



Figure S11: $(R, \nu)$-extinction-heatmaps in the chemostat model with time-switching $K(t)$ after the extended observation time $t'_M = 10t_M = 25000$ in (a) and $8t_M = 20000$ in (b) for $b_{\text{out}} = 0.4$ as a function of $R = b_{\text{in}}/b_{\text{out}}$ and $\nu$ for $\delta = 0$ in (a) and $\delta = -0.5$ in (b). The values of $P_{\text{ext}}$ are colour-coded according to the vertical bar: $P_{\text{ext}} \approx 1$ in yellow regions and $P_{\text{ext}} \approx 0$ where there is dark blue. Crossover between extinction- and recovery-dominated regions appears in greenish; see text. This figure has to be compared with the heatmaps of Fig. 6 obtained for a shorter time $t_M$, with differences arising chiefly in the slow switching regimes; see text.

### References


[1] H. L. Smith and P. E. Waltman. *The theory of the chemostat: dynamics of microbial competition*. Cambridge University Press, 1995.

[2] S. Shibasaki, M. Mobilia, and S. Mitri. Exclusion of the fittest predicts microbial community diversity in fluctuating environments. *J. R. Soc. Interface*, 18(183):20210613, 2021.

[3] N. Verdon, O. Popescu, S. Titmuss, and R. J. Allen. Habitat fragmentation enhances microbial collective defence. *J. R. Soc. Interface*, 22:20240611, 2025.

[4] R. Gross, M. Mungan, S. G. Das, M. Yüksel, B. Maier, T. Bollenbach, J. G. M. de Visser, and J. Krug. Contributions of intra- and extracellular antibiotic degradation to collective $\beta$-lactam survival. *Proc. Natl. Acad. Sci. U. S. A.*, 123(29):e2526410123, 2026.

[5] E. A. Yurtsev, H. X. Chao, M. S. Datta, T. Artemova, and J. Gore. Bacterial cheating drives the population dynamics of cooperative antibiotic resistance plasmids. *Mol. Syst. Biol.*, 9:683, 2013.

[6] F. K. Balagaddé, L. You, C. L. Hansen, F. H. Arnold, and S. R. Quake. Long-term monitoring of bacteria undergoing programmed population control in a microchemostat. *Science*, 309(5731):137–140, 2005.

[7] Y. Wang, M. Ran, J. Wang, Q. Ouyang, and C. Luo. Studies of antibiotic resistance of beta-lactamase bacteria under different nutrition limitations at the single-cell level. *PLoS ONE*, 10(5):e0127115, 2015.

[8] D. T. Gillespie. A general method for numerically simulating the stochastic time evolution of coupled chemical reactions. *J. Comput. Phys.*, 202:403, 1976.

[9] Daniel T. Gillespie. Exact stochastic simulation of coupled chemical reactions. *The Journal of Physical Chemistry*, 81(25):2340–2361, 12 1977.

[10] L. J. S. Allen. *An Introduction to Stochastic Processes with Applications to Biology*. Pearson Education, 1 edition, April 2003.

[11] M. H. A. Davis. Piecewise-Deterministic Markov Processes: A General Class of Non-Diffusion Stochastic Models. *Journal of the Royal Statistical Society. Series B (Methodological)*, 46(3):353–388, 1984.

[12] R. Rudnicki and M. Tyran-Kamińska. Piecewise deterministic markov processes in biological models. In Jacek Banasiak, Adam Bobrowski, and Mirosław Lachowicz, editors, *Semigroups of Operators – Theory and Applications*, volume 113 of *Springer Proceedings in Mathematics & Statistics*, pages 235–255. Springer International Publishing, 2015.

[13] M. A. Gibson and J. Bruck. Efficient stochastic simulation of chemical reaction networks via a next reaction method. *J. Phys. Chem. A*, 104(9):1876–1889, 2000.

[14] D. F. Anderson. A modified next reaction method for simulating chemical systems with time dependent propensities and delays. *J. Chem. Phys.*, 127(21):214107, 2007.

[15] S. P. Singh, L. Hernández-Navarro, and M. Mobilia. Supporting data and codes. *Figshare*, 2026. URL: https://doi.org/10.6084/m9.figshare.35183914.

[16] M Assaf and B Meerson. Wkb theory of large deviations in stochastic populations. *J. Phys. A: Math. Theor.*, 50:263001, 2017.

[17] M. Assaf and M. Mobilia. Large fluctuations and fixation in evolutionary games. *J. Stat. Mech.*, P09009, 2010.

[18] M. Assaf and M. Mobilia. Fixation of a deleterious allele under mutation pressure and finite selection intensity. *J. Theor. Biol.*, 275:93, 2011.

[19] K. Wienand, E. Frey, and M. Mobilia. Evolution of a Fluctuating Population in a Randomly Switching Environment. *Phys. Rev. Lett.*, 119(15):158301, 2017.

[20] K. Wienand, E. Frey, and M. Mobilia. Eco-evolutionary dynamics of a population with randomly switching carrying capacity. *J. R. Soc. Interface*, 15(145):20180343, 2018.

[21] R. West and M. Mobilia. Fixation properties of rock-paper-scissors games in fluctuating populations. *J. Theor. Biol.*, 491:110135, 2020.

[22] A. Taitelbaum, R. West, M. Assaf, and M. Mobilia. Population Dynamics in a Changing Environment: Random versus Periodic Switching. *Phys. Rev. Letters*, 125(4):048105, 2020.

[23] A. Taitelbaum, R. West, M. Mobilia, and M. Assaf. Evolutionary dynamics in a varying environment: Continuous versus discrete noise. *Phys. Rev. Res.*, 5(2):L022004, 2023.

[24] L. Hernández-Navarro, M. Asker, A. M. Rucklidge, and M. Mobilia. Coupled environmental and demographic fluctuations shape the evolution of cooperative antimicrobial resistance. *J. R. Soc. Interface*, 20(208):20230393, 2023.

[25] M. Asker, L. Hernández-Navarro, A. M. Rucklidge, and M. Mobilia. Coexistence of Competing Microbial Strains under Twofold Environmental Variability and Demographic Fluctuations. *New J. Phys.*, 25(12):123010, 2023.

[26] L. Hernández-Navarro, M. Asker, and M. Mobilia. Eco-evolutionary dynamics of cooperative antimicrobial resistance in a population of fluctuating volume and size. *J. Phys. A: Math. Theor.*, 57(26):265003, 2024.

[27] M. Asker, M. Swailem, U. C. Täuber, and M. Mobilia. Fixation and extinction in time-fluctuating spatially structured metapopulations. *Phys. Rev. Res.*, 7:043205, 2025.

[28] L. Hernández-Navarro, K. Distefano, U. C. Täuber, and Mobilia M. Slow spatial migration can help eradicate cooperative antimicrobial resistance in time-varying environments. *PLoS Comput. Biol.*, 22(3):e1013997, 2026.
